# Integrating within- and between-farm transmission dynamics to evaluate the spread of African swine fever in the US

**DOI:** 10.64898/2026.12.15.774321

**Authors:** Aniruddha Deka, Jason A Galvis, Muhammed Yusuf Satici, Christian Fleming, Gustavo Machado

**Author notes:** Corresponding author: *Email address:* (Gustavo Machado). These authors contributed equally to this work (Aniruddha Deka, Jason A Galvis).

## Abstract

African swine fever virus (ASFV), if introduced into the U.S., could spread via multiple transmission routes across pens, barns and farms. Quantifying the relative importance of these pathways is essential for surveillance and control. We developed a stochastic, hierarchical transmission model to represent 5,963 commercial swine farms in five U.S. pork-producing regions. We calibrated the model separately for within-farm and between-farm transmission. The model includes seven within-farm transmission pathways: direct contact within pens, direct contact between pens, fecal transmission within pens, fecal transmission between pens, airborne within pens, airborne between pens and human-mediated transmission; and seven between-farm pathways: local transmission, pig movements, contacts involving four types of trucks: pig, feed, market, and other, and spatially explicit aerosol transmission. On the East Coast, within-pen direct contact (43.02%), between-pen direct contact (24.21%), and within-pen fecal transmission (20.57%) together accounted for 87.8% of within-farm transmission. Across the other four regions (Great Lakes, South East, West South, and Central Plains), the combined contribution of these three pathways ranged from 76.0% to 85.9%. Over 60 days, local transmission accounted for 39.29% of between-farm transmission on the East Coast, followed by pig movements (28.30%) and pig trucks (27.11%). Local transmission accounted for the largest share of new farm infections during days 1–15 (59.61%) and 16–30 (46.92%), although pig movements led during the first days, while pig trucks accounted for the largest share during days 31–60 (43.28%). In each of the other four regions, local transmission accounted for the largest share of between-farm transmission over 60 days, ranging from 68.0% to 99.3%, although this may reflect the partial availability of movement data. On the East Coast, the first infected farm was detected a median of 22 days after infection (IQR: 18–26), at a median barn mortality of 2.0% (IQR: 0.8–4.4%). At that point, a median of 2 farms were infected (IQR: 1–5), reaching 67 (IQR: 5–338) by day 60. After the first detection, enhanced surveillance shortened detection delays in subsequently infected farms to 11 days (IQR: 8–13). In the other four regions, the first infected farm was detected after 24 days (IQR: 19–29) at a similar barn mortality (2.0%, IQR: 1.0–4.1%), and delays in subsequently infected farms shortened to 10 days (IQR: 7–13). Strengthening routine reporting of mortality could help detect ASFV early.

## 1. Introduction

African swine fever virus (ASFV) is a highly transmissible viral disease that poses a major threat to pig populations worldwide (Li et al., 2022b; Gallardo et al., 2015). Its mortality rates, linked to strain pathogenicity and rapid spread, cause economic losses for the swine industry and significantly affect pork production and trade (You et al., 2021; Nguyen-Thi et al., 2021; Sauter-Louis et al., 2021). Direct transmission primarily occurs through nose-to-nose contact, while indirect transmission has been associated with contaminated fomites, excretions, and environmental exposure (Olesen et al., 2017; Nuanualsuwan et al., 2022; Elijah et al., 2021; Olesen et al., 2020; Neumann et al., 2021). In addition, transmission between farms occurs through shared resources, breaches in biosecurity, and movement of pigs and vehicles from farm to farm (Stoian et al., 2019; Niederwerder, 2021), which could lead long-distance spread (Guinat et al., 2016a; Galvis and Machado, 2024; Bellini et al., 2026). Still, the relative importance of these pathways remains incompletely described (Halasa et al., 2016a; Kim et al., 2023; Sykes et al., 2023). Because each transmission pathway requires distinct surveillance and mitigation strategies, identifying the dominant drivers of transmission is essential to prioritize biosecurity interventions and allocate disease-control resources (Costard et al., 2013; Juszkiewicz et al., 2023).

Mechanistic modeling is a tool for understanding ASFV transmission dynamics and evaluating disease-control strategies, including movement restrictions, enhanced biosecurity, surveillance, and depopulation (Barongo et al., 2016; O’Neill et al., 2020; Lee et al., 2021; Satici et al., 2026; Sykes et al., 2023). Within-farm models have been used to characterize disease transmission among pigs, evaluate surveillance and depopulation strategies, and investigate the effects of different management practices on outbreak dynamics (Deka et al., 2025; Andraud and Rose, 2020). At spatial scales, between-farm models have examined the role of pig movements, local transmission, and indirect contacts in shaping regional epidemics and assessing the effectiveness of movement restrictions and control measures (Halasa et al., 2016a; Kim et al., 2023; Sykes et al., 2023). Whilst most within-farm models simplify or omit interactions among farms (Deka et al., 2025; Halasa et al., 2016b); between-farm (or farm-population-level) models often treat farms as homogeneous epidemiological units without explicitly representing transmission within pens, rooms, and barns (Sykes et al., 2023; Mur et al., 2018; Ssematimba et al., 2022). Similarly, many studies focus on individual transmission mechanisms, such as within-farm transmission, pig movements, or local farm-to-farm spread, without jointly accounting for the multiple transmission pathways operating across these interconnected epidemiological scales (Sykes et al., 2023; Halasa et al., 2016b; Guinat et al., 2016a; Ezanno et al., 2022). These simplifications limit the ability to quantify the relative contribution of competing transmission pathways across spatial scales and to identify the dominant drivers of disease dissemination. Although detailed farm demographic information, production records, and animal and vehicle movement data are increasingly available (Fleming et al., 2026), researchers have rarely integrated these data into calibrated multi-scale transmission models that can simultaneously represent within-farm and between-farm transmission processes (Hayes et al., 2021, 2026; Ssematimba et al., 2022; Galvis et al., 2022; Sykes et al., 2023).

This study presents a calibrated multi-scale stochastic model for investigating ASFV transmission within and between commercial swine farms. The model integrates transmission across pens, rooms, barns, and farms and is fitted to data on pig movements, vehicle-mediated contacts, local transmission, and airborne transmission. From the calibrated model, we quantified the relative contribution of each transmission pathway to ASFV spread at both the within-farm and between-farm levels, and identified the dominant routes driving disease dissemination across commercial swine production systems. In addition, we evaluated the time to detection of infected farms under passive and mortality-triggered active surveillance, as well as the extent of ASFV spread before the first detection. These findings may help understand the contribution of competing transmission pathways and inform targeted surveillance and disease control strategies.

## 2. Methods

### 2.1. Data

This study used data from 5,963 commercial pig farms, including 2,389 finisher farms, 2,332 wean-to-finish farms, 710 nursery farms, and 532 sow farms, representing 18,274 barns, 23,959,307 pigs managed by 61 swine production companies or mixed animal practices across 30 U.S. states. Geographic coordinates were available for all participating farms and were used to define their locations within the study region. Farms were grouped into five regions (Supplementary Material Figure S1 and Table S1): i) East Coast production region with 2,013 farms, 8,671 barns and 8,765,468 pigs ii) West South region with 172 farms, 1,060 barns and 978,726 pigs, iii) Central Plains with 2,935 farms, 6,665 barns and 11,131,940 pigs, iv) Great Lakes with 692 farms, 1,363 barns and 2,417,064 pigs and v) South East with 151 farms, 515 barns and 666,109 pigs. For each farm, we obtained detailed barn layouts using the line of separation (LOS), which is part of the enhanced on-farm Secure Pork Supply (SPS) biosecurity plans, through the Rapid Access Biosecurity application (RABapp™), (Fleming et al., 2026). Schematic of a barn is described in Supplementary Material Figure S2 and Section 2.1. Briefly, the LOS is a control boundary to prevent the movement of pathogens into barns where susceptible animals are housed (Supplementary Material, Figure S3). The LOS enabled us to calculate barn sizes and approximate the number of rooms and pens within each barn (Supplementary Material Section 2.2 and 2.3). The number of pigs per pen was estimated based on housing type, generated pen geometry, and industry floor-space standards (Supplementary Material Section 2.4). Finally from RABapp™, we collected between-farm pig movements and between-farm contacts by truck movement (Fleming et al., 2026). For the pig movement, movement records included origin and destination farms, movement dates, and the reason for animal movement between farms. For the between-farm contacts by truck movement, each contact record included vehicle ID, origin and destination farm identification, vehicle type, and contact dates (Galvis and Machado, 2024). From the truck types contacts, four transportation types were available: trucks transporting pig between farms (pig trucks), transporting feeds (feed trucks), pigs to the slaughterhouse (market trucks), and trucks with an undefined transportation role (other trucks) (Galvis and Machado, 2024). A summary of the regional data is available in the Supplementary Material, Table S2.

### 2.2. ASFV transmission model

We conducted model simulations over a 60-day period, from January 1 to March 1, 2024, using the corresponding population, truck and pig movement data for each region. To simulate ASFV transmission during this period, we extended the previously developed barn-level ASFV transmission model of (Deka et al., 2025) by extending its epidemiological and surveillance frameworks. Specifically, we separated the latent period into diagnostically undetectable and detectable stages, implemented state-dependent stochastic mortality, and refined the surveillance process. A complete list of model parameters, their descriptions, values, and sources is provided in Supplementary Material, Table S3-S5. The updated model partitions the pig population into seven epidemiological compartments according to infection status and surveillance detectability (Figure 1). Susceptible pigs (*S*) become exposed and enter the Exposed Undetectable compartment (*E_u_*), representing an early latent stage that is undetectable by routine diagnostics (Walczak et al., 2020). After up to 2 days, pigs transition to the Exposed Detectable compartment (*E_d_*), where they remain non-infectious but diagnostically detectable for an additional 4 to 5 days (Zsak et al., 2005). Consequently, the total latent period (*E_u_* + *E_d_*) ranges from 5 to 7 days, consistent with experimental infection studies of ASFV in domestic pigs (Guinat et al., 2014, 2016b). After *E_d_*, pigs transition to the Clinical (*C*), Sub-clinical (*S_c_*), or Chronic Carrier (*C_c_*) compartments with probabilities of 0.80, 0.15, and 0.05, respectively. These transition probabilities were used to capture heterogeneity in disease progression, reflecting that while most infected pigs develop acute clinical disease, a fraction experience milder infections or survive as chronic carriers (Ståhl et al., 2019). Clinical (*C*) and Detected (*D*) pigs were assumed to shed virus at the rate observed in acutely infected pigs, with a relative infectiousness scaling factor of *α* = 1.0 (100% viral shedding) (Guinat et al., 2014). Sub-clinical (*S_c_*) and Chronic Carrier (*C_c_*) pigs were assumed to shed virus at a reduced rate (*α* = 0.5, 50% viral shedding), reflecting the lower viral loads reported in mild or persistent infections (Walczak et al., 2020).

**Figure 1:**
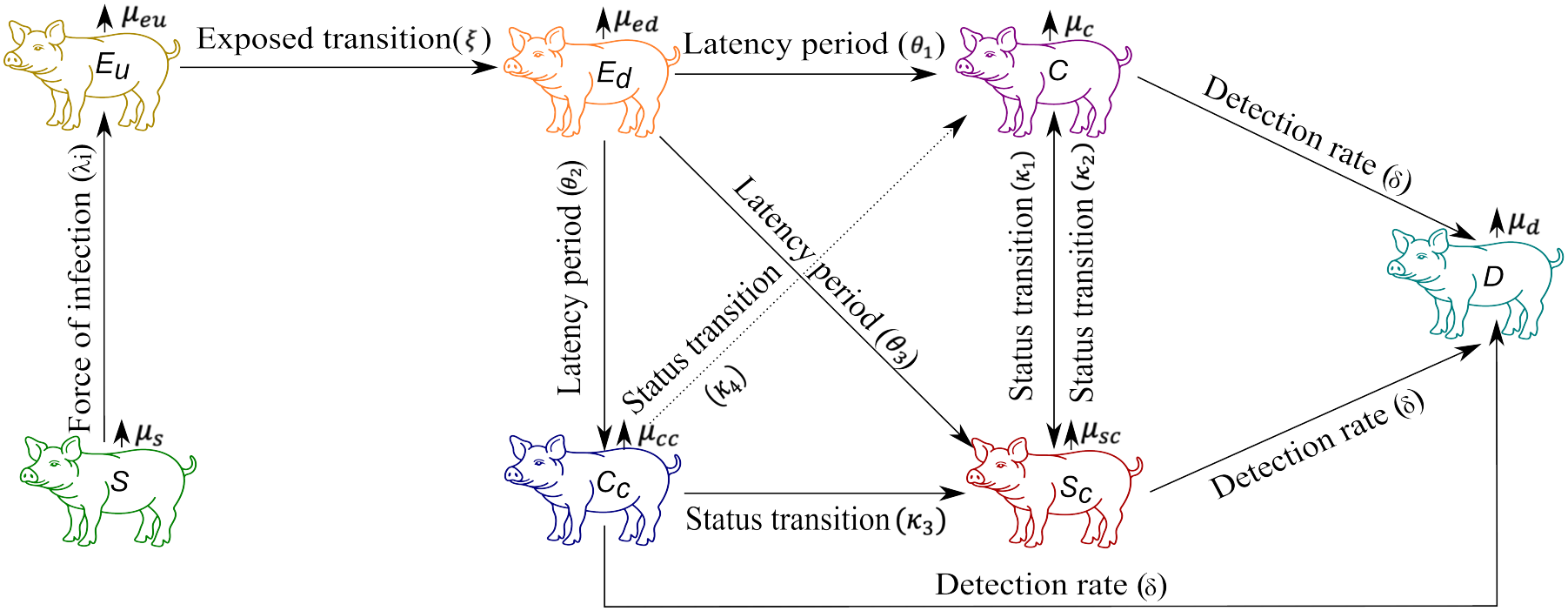
African swine fever transmission model framework. *S*, *E_u_*, *E_d_*, *C*, *S_c_*, *C_c_* and *D* represents pig compartments. *λ_i_* represents the force of infection, the rate at which pigs transition from *S* to *E_u_*. *i* = 1, 2*, …* defines the various pathways through which exposure can occur. *θ* = 1, 2, 3, specifies the transitions of *E_d_* pigs to *C*, *C_c_* or *S_c_* compartments after the latency period. *κ* = 1, 2, 3, 4 describes the transition of *C* to *S_c_*, *S_c_* to *C*, *C_c_* to *S_c_*, and *C_c_* to *C*, respectively. *δ* is the detection rate of Infected pigs. *µ_Eu_*, *µ_Ed_*, *µ_C_*, *µ_Sc_*, *µ_Cc_*, and *µ_D_* represent compartment-specific mortality rates for the *E_u_*, *E_d_*, *C*, *S_c_*, *C_c_* and *D*, respectively.

**Figure 2:**
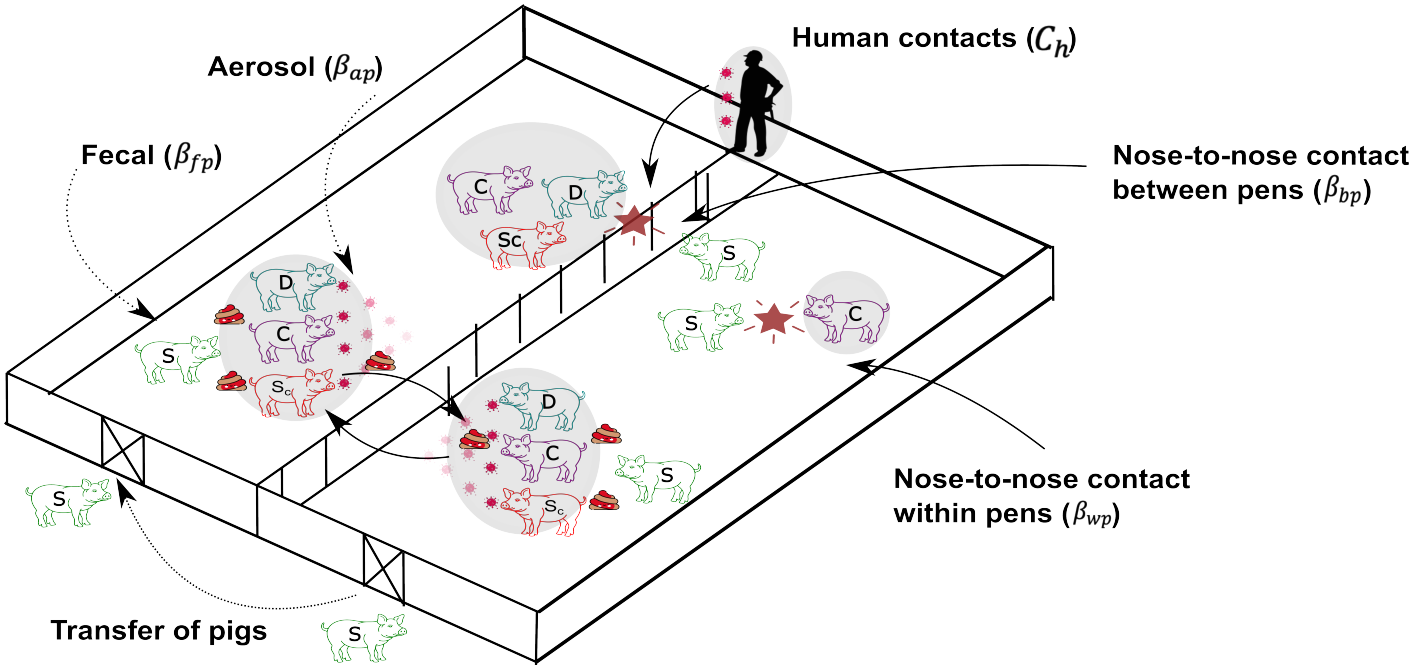
Within-barn ASFV transmission pathways and force of infection. Schematic illustrating the seven transmission routes considered in the model: direct nose-to-nose contact within pens, within-pen fecal transmission, within-pen airborne transmission, direct nose-to-nose contact between adjacent pens, between-pen fecal transmission, aerosol transmission between pens, and transmission mediated by human contacts. The transfer of pigs between pens is also shown; it moves infected pigs to other pens but is not a term in the force of infection. The parameters *β_wp_*, *β_bp_*, *β_fp_*, *β_ap_*, and *C_h_* represent the transmission coefficients associated with their respective transmission routes. *λ_i_*(*t*) represents the total force of infection experienced by susceptible pig *i* at time *t*, obtained by summing the contributions from the seven transmission routes. *P_i_*(*t*) represents the probability that a susceptible pig transitions from *S* to *E_u_*.

Mortality was modeled as a stochastic, disease state-dependent process. Pigs in *S*, *E_u_*, *E_d_* and *C_c_* were assumed to experience only mortality due to causes other than ASFV infection (Losinger et al., 1999). Pigs in *C* and *D* were assigned the highest disease-associated mortality, whereas pigs in *S_c_* experienced lower ASFV associated mortality, reflecting the differences in disease severity between acute and subacute ASFV infections (Gallardo et al., 2015; Galindo and Alonso, 2017). The corresponding parameter values are provided in (Supplementary Material, Table S4).

We assumed two detection processes for identifying infectious pigs within a farm: i) detection through routine diagnostic testing, referred to as farm passive surveillance (Schambow et al., 2022; Malladi et al., 2022); and ii) detection triggered by an elevated cumulative mortality event (Faverjon et al., 2021), referred to as farm active surveillance. Detected pigs (*D*) were not removed from the simulation following identification; they remained within the farm and continued to contribute to onward transmission throughout the disease spread, reflecting a baseline scenario without control actions. During farm passive surveillance, infected pigs were detected at an assumed baseline daily probability of 0.2%, representing routine on-farm monitoring before ASFV awareness in the region. Following the first detected case in the study region, this probability increased to 6%, reflecting the enhanced surveillance implemented in affected areas after outbreak confirmation, which has been shown to shorten the time to detection in commercial farms (Lamberga et al., 2020; European Food Safety Authority (EFSA) et al., 2025; Schettino et al., 2023). The probabilities of farm passive surveillance of 0.2% and 6% were evaluated in an exploratory analysis with our model, in which a single three-barn farm was simulated in isolation for 60 days with mortality-triggered active surveillance (Supplementary Material Section 3.1). The median time from farm infection to detection was 22 days (IQR: 17–27) with a passive surveillance probability of 0.2% and 12 days (IQR: 10–13) with 6% (Supplementary Material Figure S4). These detection times lie within the range of 8 to 22 days published for ASF-infected commercial herds (Faverjon et al., 2021; Malladi et al., 2022; Nurmoja et al., 2020), with the baseline probability of 0.2% at the upper end of this range, supporting the farm passive surveillance probabilities used in our model.

Farm active surveillance was triggered when cumulative mortality exceeded a time-dependent threshold (Supplementary Material Section 3.2). We assumed that this threshold depended on the regional epidemiological situation, with increased awareness following the first detected ASFV case leading to earlier recognition of abnormal mortality (Bellini et al., 2025). Accordingly, we defined two mortality threshold curves, one applied to farms when no prior detected case was identified in the study region, and another applied following the first detection (Supplementary Material, Figure S5). For example, on day 14 active surveillance was triggered when cumulative mortality reached 7.0% before regional detection, compared with 1.1% after detection; by day 60, these thresholds were 35.0% and 3.7%, respectively (Supplementary Material, Figure S5). Once the applicable threshold was exceeded, we assigned infectious pigs compartment-specific detection probabilities of *P_k_*(*t*) = 95%, 75%, and 50% for *C*, *S_c_*, and *C_c_* pigs respectively. These values were assumed to reflect the progressively lower likelihood of detecting infected animals as clinical signs become less apparent, consistent with the clinical presentation and surveillance principles described in the USDA ASFV response plan (Red Book) (United States Department of Agriculture, Animal and Plant Health Inspection Service, 2023). Both passive and active farm surveillance incorporated a diagnostic test to confirm infection. The diagnostic test was assumed to have a sensitivity of *P* (*T_sen_*) = 90%, the probability of identifying an infected pig (Schoder et al., 2020). The total number of pigs confirmed as detected in compartment *k* on day *t* was therefore

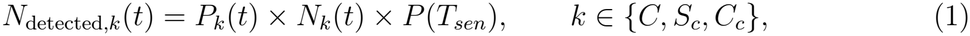

where *N_k_*(*t*) is the number of pigs in compartment *k* at time *t*, and *P_k_*(*t*) is the compartment-specific detection probability under the applicable surveillance mode.

### 2.3. Within-farm transmission

Within-farm transmission was modeled hierarchically across the pen, room, and barn levels Figure (2). At the pen level, *S* become *E_u_* through direct contact, fecal-mediated exposure, and airborne transmission within pens (Guinat et al., 2016b). Between adjacent pens, transmission occurs through direct contact and contaminated fecal material between neighboring pens (Guinat et al., 2014; Davies et al., 2017; Olesen et al., 2017). At the room level, ASFV spreads through airborne transport between pens (Olesen et al., 2017), parameterized using computational fluid dynamics (CFD) airflow (Safari et al., 2025), and human-mediated transmission associated with worker movement (Olesen et al., 2020; Deka et al., 2025). An additional indirect transmission pathway was represented by pig movements between pens, reflecting common commercial management practices in which pigs are regrouped to improve productivity and reduce aggressive behavior, thereby enhancing animal welfare (Peden et al., 2018). The overall force of infection was obtained by combining the route-specific transmission processes in Figure (2), with detailed mathematical formulations provided in Supplementary Material, Section 3.3.

### 2.4. Between-farm and spatial transmission

Between-farm ASFV transmission was represented through seven transmission routes: pig movements between farms, contacts generated by four transportation networks (pig trucks, feed trucks, other trucks and market trucks), local transmission, and airborne transmission between neighboring farms (Guinat et al., 2016a; Halasa et al., 2016a; Sykes et al., 2023; Galvis and Machado, 2024). A schematic of the seven routes is illustrated in Figure 3.

**Figure 3:**
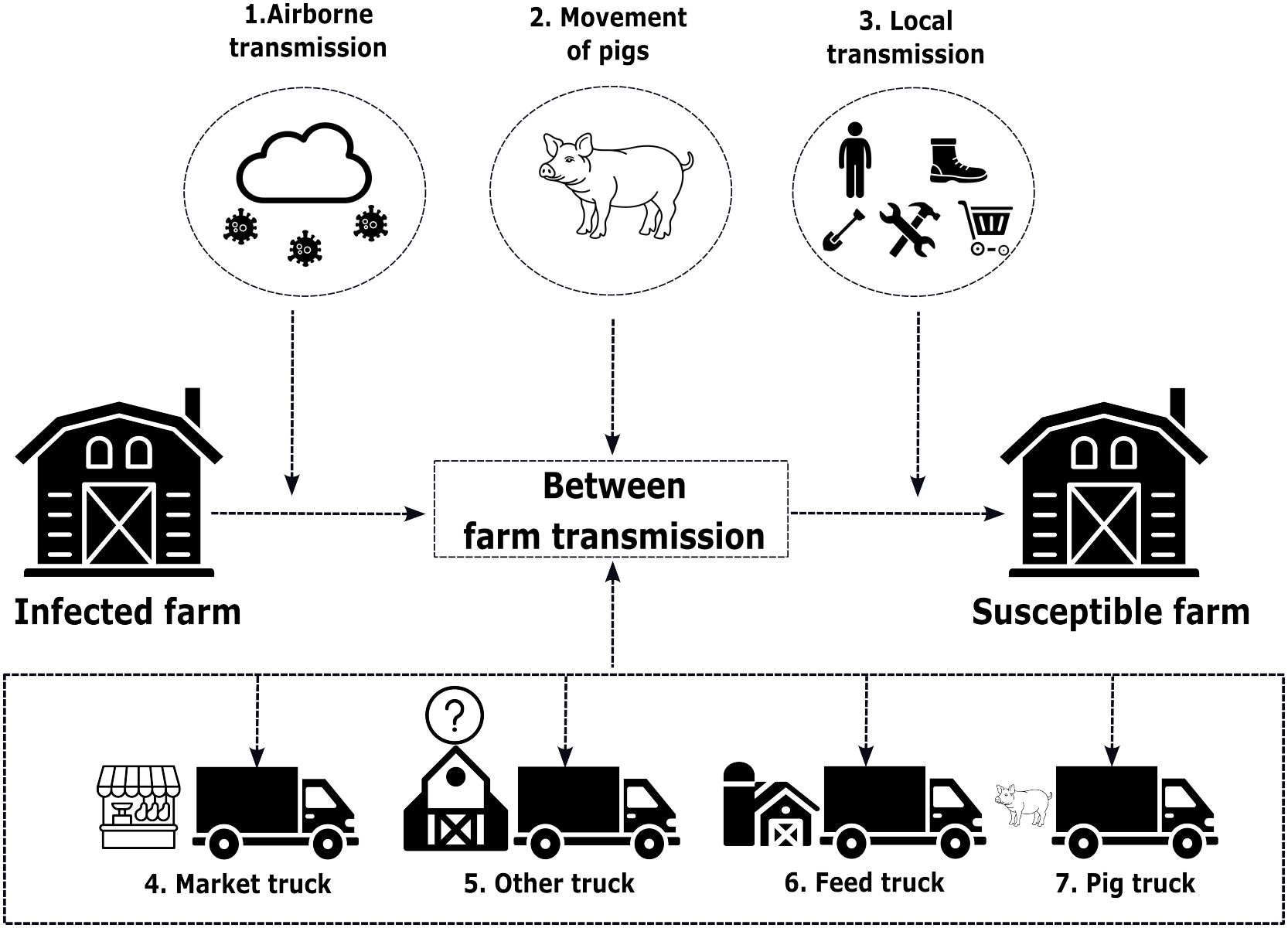
Between-farm ASFV transmission pathways. Schematic illustrating the seven between-farm transmission routes included in the model: (1) airborne transmission, representing local spread of infectious aerosols between nearby farms; (2) movement of infected pigs between farms; (3) local transmission through indirect contacts, including personnel, equipment, and fomites; (4) market trucks; (5) other trucks; (6) feed trucks; and (7) pig trucks. An infected farm is defined as a farm with at least one pig in an infected epidemiological compartment (*E_u_*, *E_d_*, *C*, *S_c_*, *C_c_*, or *D*), whereas a susceptible farm contains only *S*.

#### 2.4.1. Between farm pig movement

Pig movement spread was simulated using a directed temporal network constructed from between-farm movement records. Pigs retained their epidemiological status during transport and upon arrival at the destination farm. Pigs in *S* therefore arrived as *S*, and infected pigs arrived in the same compartment (*E_u_*, *E_d_*, *D*, *S_c_*, *C* or *C_c_*) as at the source farm.

#### 2.4.2. Transportation-mediated transmission

Transportation-associated transmission included pig trucks, feed trucks, market trucks, and other trucks. Transport-mediated introduction at a destination farm *i* was constructed from three quantities that were combined multiplicatively for each vehicle movement. First, the environmental viral load *V_j_*(*t*) at the source farm *j* represents the amount of ASFV present in the farm environment when a vehicle departed. Second, each vehicle movement was assigned a route-specific transmission coefficient *β_r_* depending on the vehicle type. Third, the movement-specific stability term *s_ji_*(*t*) captured the probability that ASFV remained viable over the course of transport from farm *j* to farm *i*. *s_ji_*(*t*) was computed following the method described by (Galvis and Machado, 2024), with values ranging from 0 (non-viable virus) to 1 (fully viable virus), accounting for factors such as transit duration and environmental temperature along the movement route. A schematic of the transmission route is illustrated in Supplementary Material, Figure S6 and Section 3.4. Transportation-mediated force of infection for destination farm *i* was where O*_i_*(*t*) denotes the set of origin farms with movements to destination farm *i* on day *t*. Following a successful transportation-mediated introduction, we assumed infections were localized within the destination farm by assigning newly exposed pigs to one to five randomly selected pens, with at most one newly exposed pig introduced into each selected pen before entering the *E_u_* compartment. Given the limited information available on vehicle-mediated transmission, this assumption allows for the simultaneous exposure of multiple pigs while restricting the initial number of exposed animals to a relatively small group, potentially better reflecting real-world transmission conditions (Pittman Ratterree et al., 2024).

**Force of infection:**

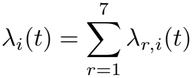

**Stochastic exposure:**

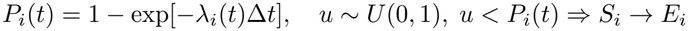

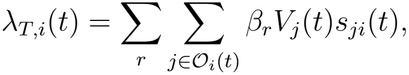

#### 2.4.3. Local transmission

Local transmission was represented by indirect contacts arising from personnel movement, shared equipment, and other unrecorded interactions between farms (Bellini et al., 2016). Rather than explicitly tracking individual workers’ movements, contacts were represented as a directed, weighted network that combined company affiliation, premises ownership, production type, and geographic proximity to jointly approximate the connectivity arising from shared personnel and service providers moving between farms (Bellini et al., 2016; Galli et al., 2022). Geographic distance was included because shared local services and incidental contact decline with increasing distance between farms, consistent with observed spatial clustering in ASFV spread (Bellini et al., 2016; Vergne et al., 2017). The production type of the destination farm was incorporated because sow and breeding farms apply stricter biosecurity, with fewer visitors and less shared equipment entering the farm, than growing-pig farms (Harlow et al., 2024; Musskopf et al., 2025); sow and breeding farms therefore received a lower local-contact weight in relation to growing pig farms (Supplementary Material, Section 3.5, Table S6).

The local-contact weight between source farm *i* and destination farm *j* was defined as

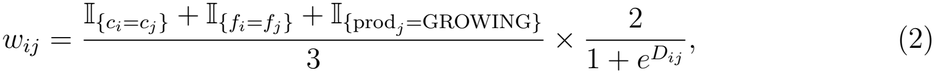

where I is the indicator function, *c_i_* and *f_i_* are the company and premises ownership of farm *i*, prod*_j_* is the production type of farm *j*, and *D_ij_* is the distance (km) between the two farms. The force of infection from local transmission on susceptible farm *j* at time *t* was then

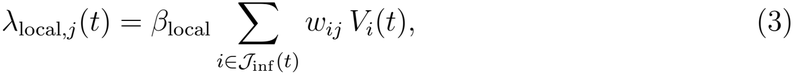

where *β*_local_ denotes the local transmission coefficient and J_inf_(*t*) is the set of infected farms at time *t*. *V_i_*(*t*) is the environmental viral load of source *i*. For successful local transmission events we assumed between one and five pens were randomly selected, with at most one newly exposed pig assigned per pen before entering the *E_u_* compartment. A schematic of the transmission route is illustrated in Supplementary Material, Figure S7.

#### 2.4.4. Environmental contamination and airborne transmission

Viral particles shed by infected pigs contaminate the farm environment and can persist under a range of environmental conditions, contributing to a dynamic environmental reservoir of infection (Mazur-Panasiuk et al., 2019; O’Neill et al., 2020). To capture spread of this contamination between nearby farms, the study region was divided into 1 km × 1 km grid cells (pixels), and viral load was tracked hierarchically at the pen, room, barn, and pixel levels (Supplementary Material, Figure S8). First, virus shed by infected pigs accumulates in each pen and decays over time; pen viral loads are summed to the room level, and room viral loads are summed to the barn level (Figure S8A). Virus accumulated within a barn is released into the surrounding environment, through ventilation exhaust, so that barns with more virus contaminate their surroundings more. Second, the viral load of a pixel is the sum of the viral loads of all barns located in it (Figure S8B). Third, at each time step, a fraction of each pixel’s viral load, set by the pixel dispersal coefficient, is transferred to each of its eight neighboring pixels, representing local dispersal of contaminated dust and aerosols (Olesen et al., 2017; Mazur-Panasiuk et al., 2019) (Figure S8C). The resulting pixel-mediated force of infection for destination farm *i* located in pixel *q* was

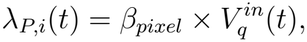

where *V_q_^in^*(*t*) is the total incoming viral load received by pixel *q* from all its neighboring pixels, and *β_pixel_* is the pixel-to-farm transmission coefficient. Because this pathway represents diffuse environmental contamination arriving at farm *i* rather than a localized introduction event, all pens within barn *i* were assumed to be equally exposed to it. The complete mathematical formulation of viral load accumulation and pixel-level redistribution is provided in the Supplementary Material, Section 3.6.

## 3. Model Calibration

### 3.1. Within-farm calibration

We calibrated five within-farm transmission coefficients: direct contact within pens (*β_wp_*), fecal contact within and between pens (*β_fp_*), direct contact between pens (*β_bp_*), aerosol transmission (*β_ap_*), and human-mediated transmission (*C_h_*). For each coefficient, we defined a minimum and maximum plausible value, collectively referred to as the within-farm prior parameter ranges (Supplementary Material, Table S7). Coefficient values were independently sampled from a uniform distribution bounded by priori ranges, and each sampled combination of the five coefficients was evaluated as a within-farm model particle (Figure 4-A, step 1). Particles were accepted based on two step criteria: the within-pen and between-pen basic reproduction number (*R*_0_) and a hierarchical ranking of the relative contribution of the different transmission routes at the room level, evaluated by tracking the *S*-to-*E_u_* transition and the associated transmission route at each time step in the simulated transmission dynamics (Figure 4-A, step 2). Under the first criterion, we accepted a within-farm model particle if within-pen and between-pen *R*_0_ fell within literature target ranges, reported as *R*_0*,within*−*pen*_ =7.0 (range: 1.9–12.1) and *R*_0*,between*−*pen*_ =3.5 (range: 1.2–5.8), respectively over 4 days (Korennoy et al., 2017; Li et al., 2022a; Mai et al., 2022b,a; Le et al., 2023; Oh et al., 2023) (Figure 4-A, step 3). Under the second criterion, we accepted a within-farm model particle if the resulting transmission hierarchy matched the established epidemiology of ASFV (Figure 4-A, step 4). Specifically, direct contact within pens was required to rank first, consistent with experimental studies demonstrating that pig-to-pig contact is the primary mechanism of ASFV spread (Mazur-Panasiuk et al., 2019; Gallardo et al., 2017; Guinat et al., 2016a). Within-pen fecal transmission was required to rank second, reflecting the greater exposure of pigs to contaminated feces within their own pen (Blome et al., 2020; Davies et al., 2017; de Carvalho Ferreira et al., 2013a). Direct contact between pens was required to rank third and between-pen fecal transmission fourth. This ordering was an assumption, based on the expectation that transmission within a pen disseminates ASFV faster than transmission between pens. Between-pen airborne and human-mediated transmission were required to jointly occupy ranks five and six, and within-pen airborne transmission to rank seventh. Between-pen airborne and human-mediated transmission were ranked below the contact-based routes because both transmit ASFV less efficiently than direct contact with infected pigs or their feces: aerosol transmission has been shown to be less efficient than direct contact (Olesen et al., 2017), and personnel are not infected but only carry the virus mechanically on boots, clothing and equipment (Guinat et al., 2016a; Bellini et al., 2016). Within-pen airborne transmission was ranked last, as experimental studies have shown that airborne transmission of ASFV occurs only to a limited extent and is considerably less efficient than direct contact between pigs (Olesen et al., 2017, 2018, 2020).

**Figure 4:**
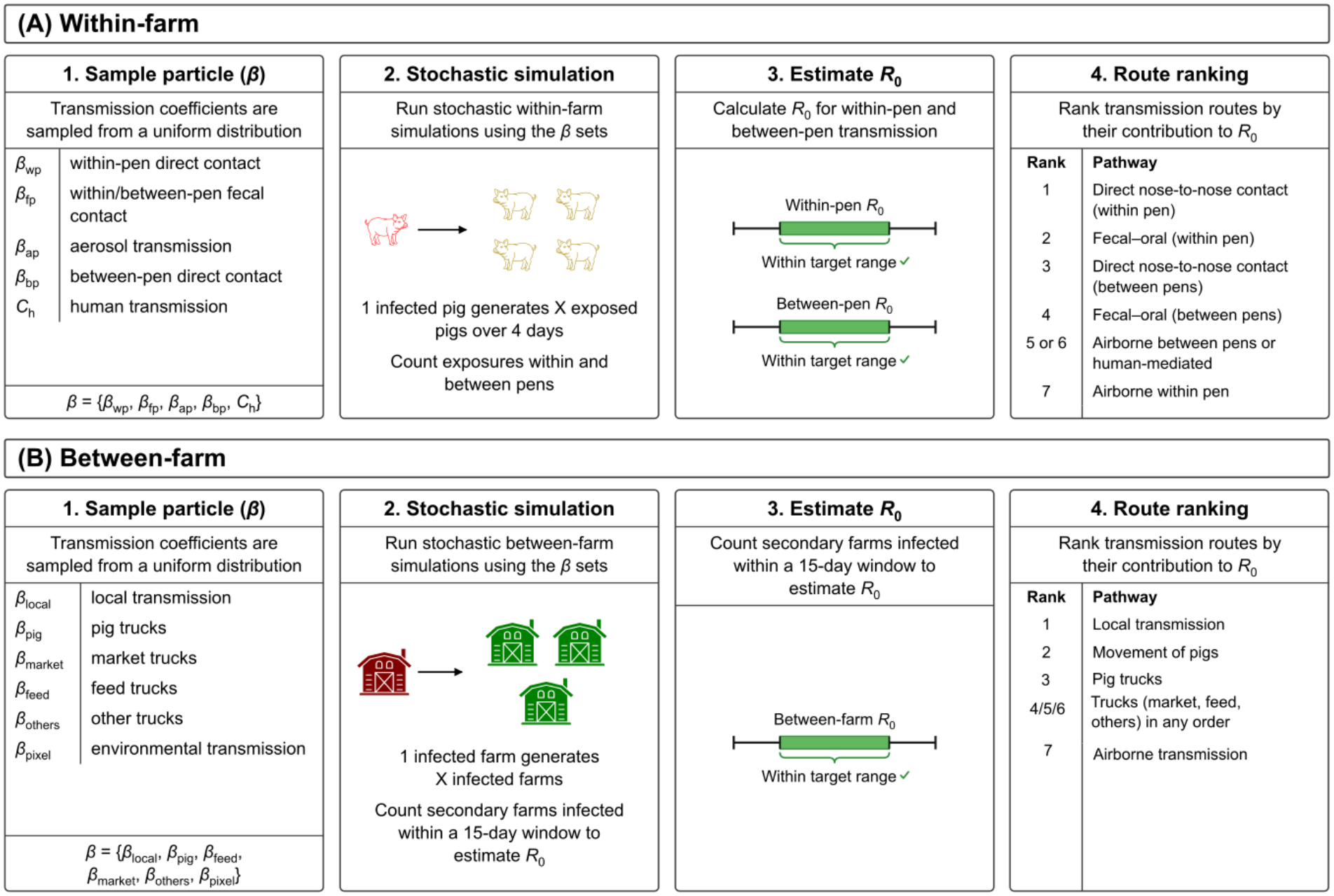
Calibration workflow for the within-farm and between-farm ASFV transmission models. For each model, a within-farm (or between-farm) model particle was constructed by sampling transmission coefficient values from uniform (within-farm) or log-uniform (between-farm) distributions. Particles were accepted if *R*_0_ (within-farm and between-farm) fell within the literature derived target ranges and the relative contributions of each transmission route (within-farm and between-farm) were consistent with ASFV epidemiology.

### 3.2. Between-farm calibration

We calibrated six between-farm transmission coefficients, local (*β_local_*), aerosol (*β_pixel_*), pig trucks (*β_pig_*), feed trucks (*β_feed_*), market trucks (*β_market_*), and other trucks (*β_others_*). For each coefficient, we defined a minimum and maximum plausible value, collectively referred to as the between-farm prior parameter ranges (Supplementary Material, Table S7). Coefficient values were independently sampled from a log-uniform distribution bounded by these prior ranges, and each sampled combination of the six coefficients was evaluated as a “between-farm model particle” (Figure 4-B, step 1). Stochastic simulations were run, and every successful farm-to-farm transmission event was recorded together with its source farm, target farm, transmission route, and day of occurrence. Particles were accepted using a two-step criterion (Figure 4-B, step 2). Under the first criterion, we identified the first day of infection for each infected farm and calculated the number of unique secondary farms that became infected during the subsequent 15-day period. The farm-level *R*_0_ was defined as the average number of unique secondary farms generated per infectious farm within this time window and was averaged across stochastic simulations for each particle. A particle was retained if the mean farm-level *R*_0_ satisfied 1 ≤ *R*_0_ ≤ 4 (Figure 4-B, step 3). This target range was selected to encompass published estimates of the basic *R*_0_ for ASFV derived from both outbreak investigations and mathematical modeling studies conducted across diverse epidemiological settings, including Uganda, Ukraine, Russia, and Vietnam (Barongo et al., 2015; Korennoy et al., 2017; Gulenkin et al., 2011; Mai et al., 2022b). Under the second criterion, we counted, for each particle, the transmission events attributable to each between-farm route across all simulations, and accepted the particle only if the resulting ranking was consistent with the established epidemiology of ASFV (Figure 4-B, step 4): local transmission and pig movements had to be the two leading routes (Sykes et al., 2023), and pig trucks had to contribute more than the other transport-mediated routes and pixel-based environmental transmission, consistent with findings reported for ASF and other swine diseases (Mur et al., 2014; Sykes et al., 2023; Palowski et al., 2022).

## 4. Results

### 4.1. Within-farm and between-farm calibration

For the within-farm dynamics, 20,000 model particles were simulated with 10 stochastic replicates each (200,000 simulations) within a finisher farm room comprising 40 pens, and 171 particles satisfied both the *R*_0_ and route-ranking criteria (acceptance rate 0.86%). The posterior values for *β_bp_* and *C_h_* were positively skewed, whereas *β_wp_* and *β_fp_* were negatively skewed, and *β_ap_* was more evenly distributed across the ranges (Supplementary Material, Figure S9 and Table S3).

For between-farm routes in the East Coast region, 2,520 model particles were simulated with 10 stochastic replicates each (25,200 simulations), and 277 particles satisfied both the farm-level *R*_0_ and route-ranking criteria (acceptance rate 10.99%). On the logarithmic scale, the posterior values for *β_local_* and *β_pig_* coefficients were positively skewed, whereas the coefficients for the remaining routes *β_market_*, *β_feed_*, *β_others_* and *β_pixel_* were spread approximately uniformly across their full sampled ranges (Supplementary Material, Figure S10 and Table S3). For the Central Plains, 66 of 2,520 particles were accepted (acceptance rate 2.6%) using the same priors and criteria (Supplementary Material, Table S12, Figure S25).

### 4.2. ASF transmission dynamics in the East Coast region

Using the fully calibrated ensemble, combining the accepted within-farm model and the between-farm model particles, we simulated ASFV spread across all 2,013 farms in the East Coast region over 60 days.

#### 4.2.1. Within-farm transmission

Direct contact within pens contributed the most, at an average of 43.02%, followed by direct contact between pens at 24.21% and within-pen fecal transmission at 20.57% (Figure 5). Between-pen fecal transmission contributed an average of 6.58%, while human-mediated transmission, between-pen airborne transmission and within-pen airborne transmission contributed 3.93%, 1.66% and 0.03%, respectively. Collectively, direct contact within pens, within-pen fecal transmission, and direct contact between pens accounted for an average of 87.8% of transmission events across the 60-day simulation.

**Figure 5:**
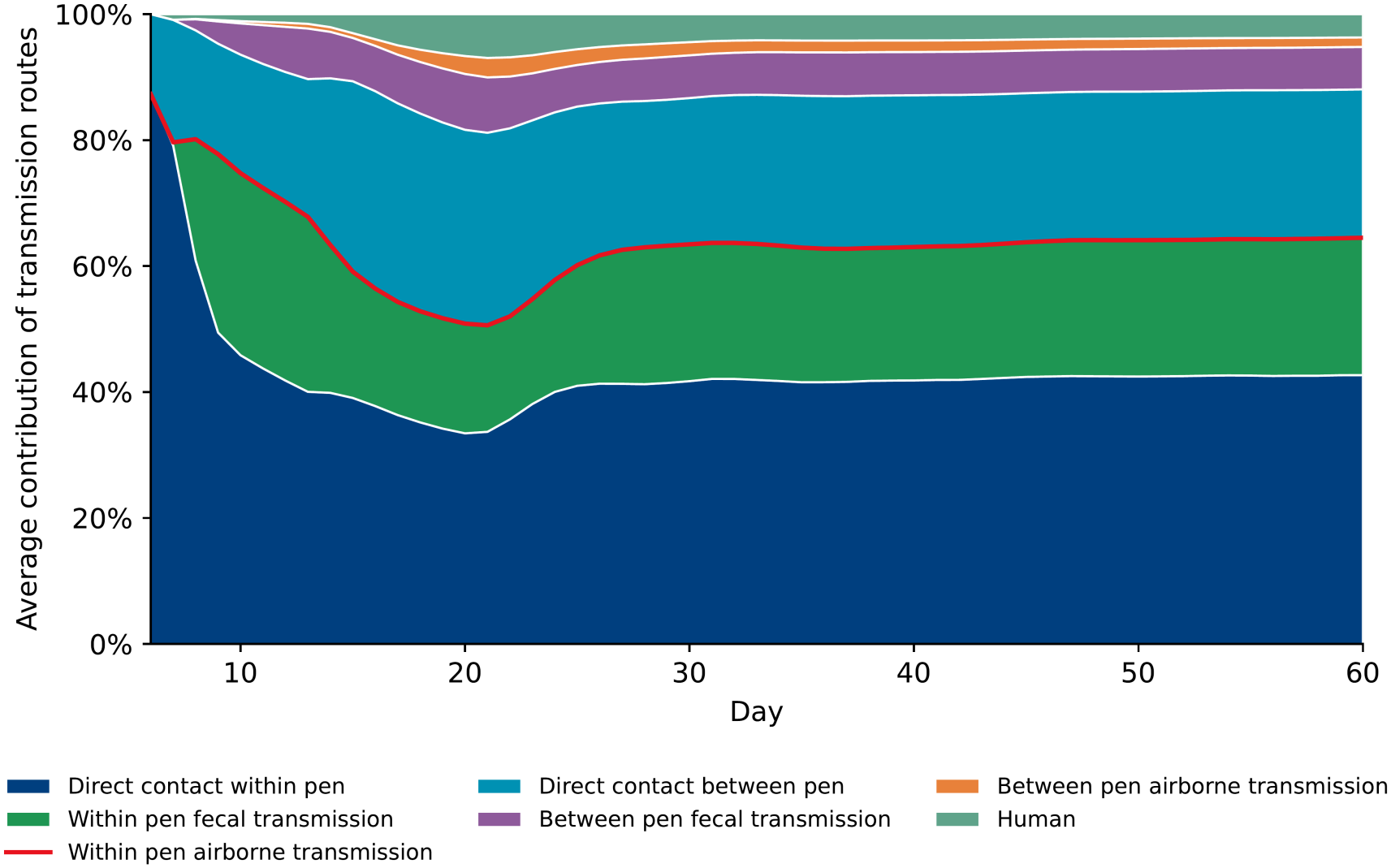
Average daily contribution of the seven within-farm transmission routes to ASFV spread under the coupled multiscale simulation, using the full calibrated within-farm and between-farm model particles ensemble across all farms in the East Coast production network.

#### 4.2.2. Between-barn transmission and farm detection

Among farms with more than one barn in which all barns became infected, a median of 6 (IQR: 2–9) days elapsed from the infection of the first barn until all barns were infected (Figure 6A). Over 60 days, barn to barn transmission occurred through local transmission between barns (86.14%), while aerosol accounted for 13.86% (Supplementary Material, Figure S11).

**Figure 6:**
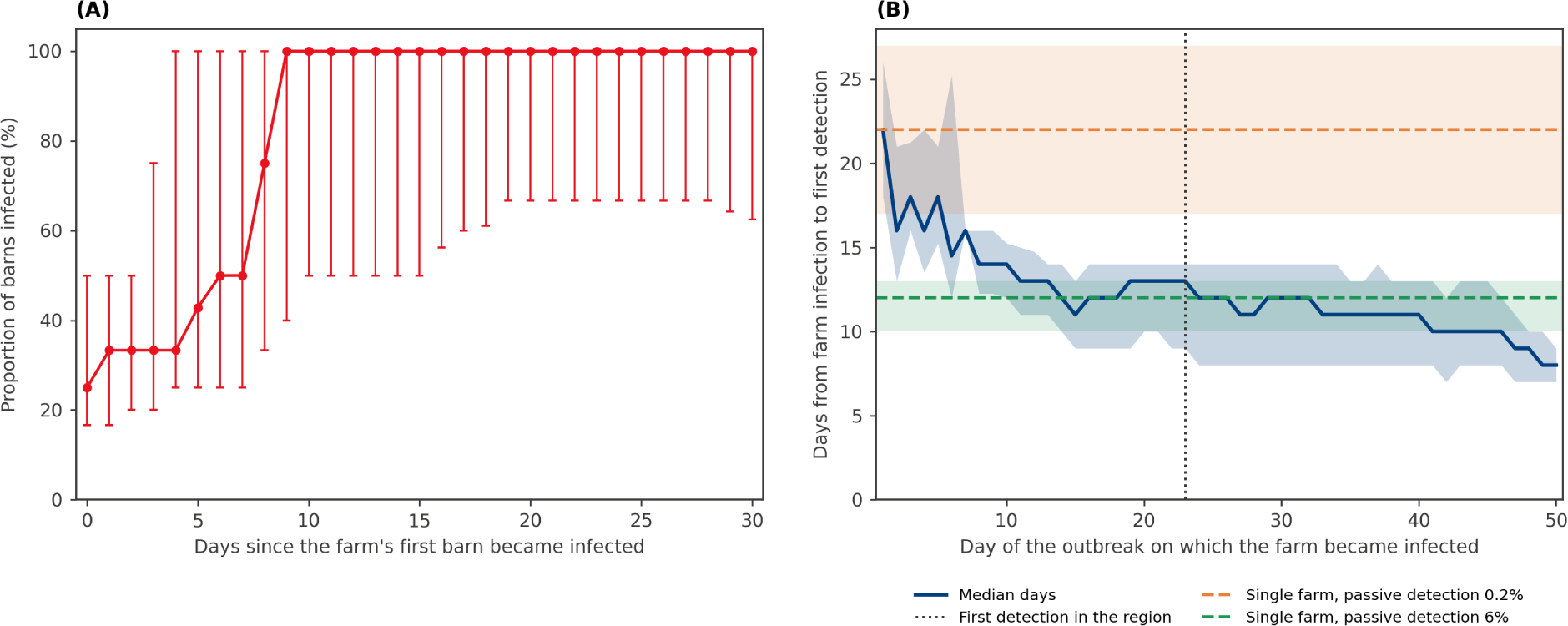
Between-barn spread and detection timing across simulated farms in the East Coast region. (A) Proportion of a farm’s barns infected by days since its first barn became infected, for farms with more than one barn: median (red points) and interquartile range (IQR; error bars) across farm-simulation instances. (B) Days from farm infection to first detection by day of the outbreak on which the farm became infected (days 1–50), for all infected farms: median (solid blue line) and IQR (blue shading), among farms detected by day 60. For reference, the dashed lines and shaded bands show the median and IQR time to detection of a single infected farm under passive surveillance with detection probabilities of 0.2% (orange; median 22 days, IQR 17–27) and 6% (green; median 12 days, IQR 10–13; Supplementary Figure S4). The dotted vertical line marks the median outbreak day of the first detection in the region.

Over the simulated epidemic, farms infected on day 1 (initial outbreak) had the longest detection delay, with a median of 22 (IQR: 18–26) days (Figure 6B). Detection delays then decreased as the outbreak progressed, from 14 to 18 days for farms infected during the first week, to 12 to 14 days for farms infected during days 8 to 14, 11 to 13 days for farms infected during days 15 to 40, and 10 days for farms infected during days 41 to 45 (Figure 6B). Farms infected after day 50 were not shown because too few of them could be detected before the end of the 60-day simulation to estimate a median delay. Furthermore, the assumed farm passive surveillance of 0.2% increased to 6% following the first farm detected in the region. Farms infected after the first detection and up to day 45, when 97.1% were detected before the end of the simulation, were detected a median of 11 (IQR: 8–13) days after infection. This corresponds to a median reduction of 47.8% (IQR: 35.9–57.9%) in detection delay compared with the first infected farm. At the first detection, cumulative mortality in the detected barn was a median of 2.0% (IQR: 0.8–4.4%), and a median of 2 farms (IQR: 1–5), including the index farm, were already infected. The first secondary farm infection occurred a median of 16 days (IQR: 11–20) after the outbreak started.

#### 4.2.3. Between-farm transmission dynamics

Across the first 60 days of the outbreak, local transmission was the largest contributor to between-farm spread, accounting on average for 39.29% of new farm infections (Figure 7A). Pig movements accounted for 28.30% and pig trucks for 27.11%, whereas feed trucks (2.47%), market trucks (1.60%), other trucks (1.10%) and between-farm airborne transmission (0.14%) each contributed less than 3%. On a daily basis, pig movements accounted for 96.3% of new farm infections on day 5 and 9.1% on day 60, whereas pig trucks increased from 0.4% to 40.6% (Figure 7A).

**Figure 7:**
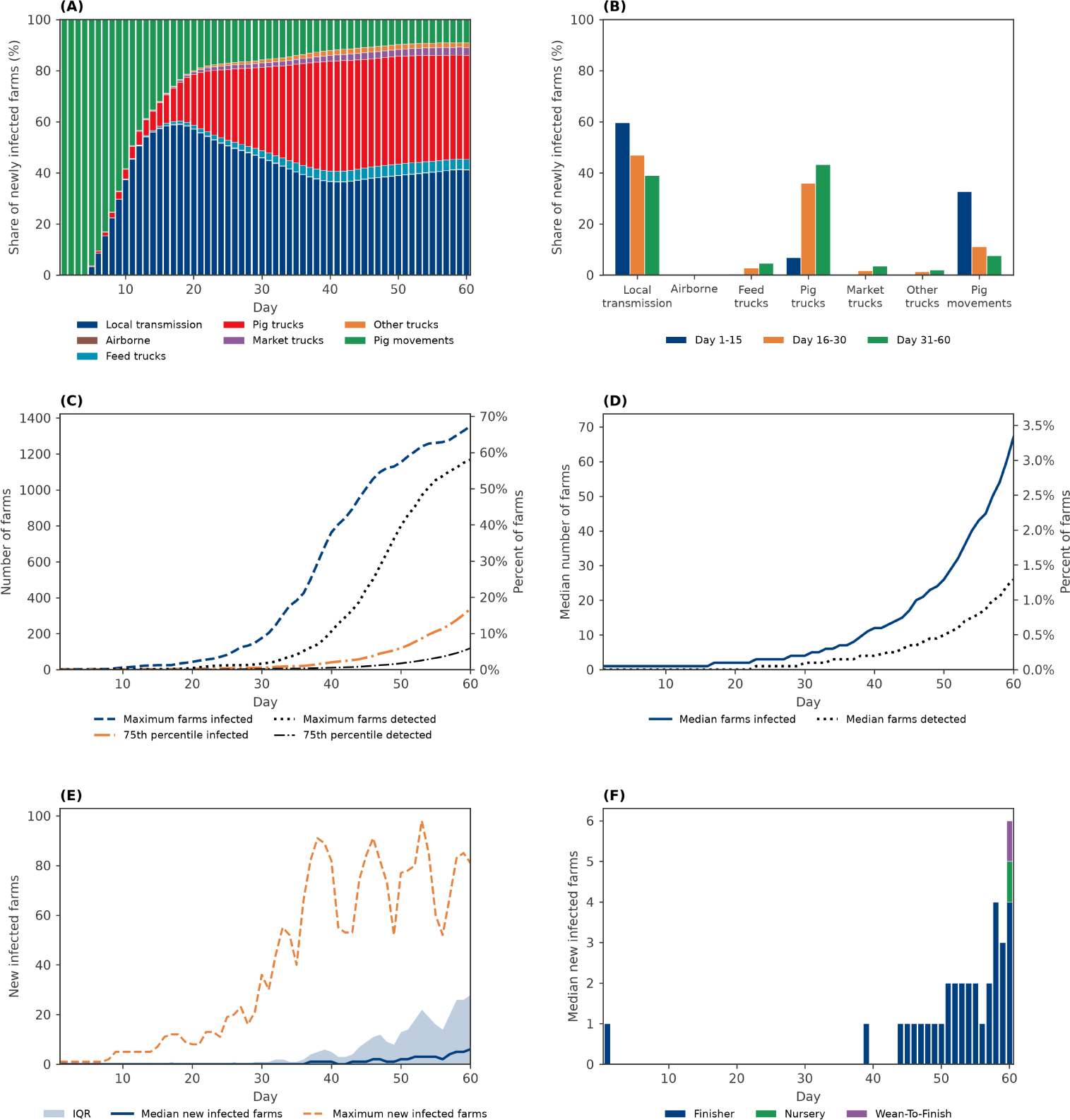
(A) The average contribution of seven transmission routes to between-farm ASFV spread over 60 days of outbreaks. The y-axis represents the proportion of newly infected farms attributed to each route. (B) Average contribution of each route among farms newly infected within days 1–15, 16–30, and 31–60; for each period, the contributions sum to 100%.(C) Cumulative number of infected and detected farms, showing the 75th percentile and maximum epidemic trajectories across simulations. (D) Median cumulative number of infected and detected farms over time. (E) Daily incidence of newly infected farms, showing the median, interquartile range (IQR), and maximum across simulations. (F) Median daily incidence stratified by farm production type.

However, the relative importance of transmission routes changed over the course of the outbreak (Figure 7B). During days 1 to 15, local transmission was the leading route (59.61%), followed by pig movements (32.65%), while pig trucks contributed 6.76%. During days 16 to 30, local transmission remained the leading route (46.92%), but pig trucks increased to 35.92% and pig movements declined to 11.15%. During days 31 to 60, pig trucks became the leading route (43.28%), followed by local transmission (38.93%) and pig movements (7.63%). The remaining truck routes (feed, market and other trucks) had minimal impact throughout the 60 days with each contributing less than 1% during days 1 to 15 and between 2% and 5% during days 31 to 60. Between-farm airborne transmission remained small, at 0.25% during days 1 to 15 and days 16 to 30 and 0.05% during days 31 to 60.

Additionally, outbreak trajectories varied substantially across simulations, which we summarized using three statistics: the maximum (worst-case outbreak), the 75th percentile (upper range of a typical outbreak) and the median (central tendency) (Figure 7C–D). By day 15, the largest simulated outbreak had infected 25 farms, whereas the median simulation was still confined to the index farm (1 infected farm) and 75% of simulations had infected no more than 2 farms. By day 30, the largest outbreak had infected 176 farms, the 75th percentile reached 11 farms and the median 4 farms. By day 40, the median simulation had infected 11 secondary farms (IQR: 1–40). By day 60, the largest simulated outbreak infected 1,354 farms, representing 67.3% of the 2,013 farms in the region, whereas the median simulation infected 67 farms and 75% of simulations infected no more than 338 farms. The cumulative number of detected farms showed a similar degree of variability: by day 60, the largest outbreak resulted in 1,168 detected farms, the 75th percentile reached 119 detected farms and the median 26 detected farms.

The median daily number of newly infected farms remained at or near zero during the first month of the outbreak and increased after approximately day 40, reaching 6 newly infected farms per day (IQR: 0–28) by day 60 (Figure 7E). In contrast, the largest simulated outbreaks reached up to 98 newly infected farms per day on day 52.

Analysis by production type showed that finisher farms accounted for the largest number of newly infected farms throughout the outbreak (Figure 7F). The median daily number of newly infected finisher farms reached up to 4 farms per day, whereas the median for nursery and wean-to-finish farms did not exceed 1 farm per day and remained at 0 for sow farms.

### 4.3. ASFV transmission in the other 4 U.S. regions

Between-farm transmission coefficients were calibrated for the Central Plains using the same procedure as for the East Coast (Supplementary Material Table S12, Figure S25), whereas the Great Lakes, West South and South East were simulated with the East Coast posterior parameters. Pig and vehicle movement data were also incomplete in the West South and South East, with no truck movement data for the South East (Supplementary Material Table S2). Within-barn transmission was similar among regions (Supplementary Material Table S8, Figures S12–S15).

Over 60 days, direct contact between pigs, within and between pens, caused 62.9–67.9% of within-barn infections in all regions, and within-pen fecal transmission ranked third in every region (12.3–20.6%). Together, within-pen direct contact, between-pen direct contact and within-pen fecal transmission accounted for 76.0–85.9% of within-barn infections in the other four regions, from 76.0% in the West South to 85.9% in the Central Plains (Supplementary Material Table S8). Human-mediated transmission contributed 4.3–10.1% in the other four regions, and airborne transmission within pens less than 0.1%.

In infected farms with more than one barn, all barns became infected a median of 6 (IQR: 2–9) days after the first barn in the Central Plains, 8 (IQR: 3–20) days in the West

South, 12 (IQR: 4–38) days in the Great Lakes, and 20 (IQR: 7–40) days in the South East (Supplementary Material Table S9, Figures S16–S19). In these four regions combined, the first infected farm was detected after 24 (IQR: 19–29) days at a median barn mortality of 2.0% (IQR: 1.0–4.1%), and detection delays in subsequently infected farms shortened to 10 (IQR: 7–13) days (Supplementary Material, Table S13).

#### Central Plains

In the Central Plains (2,935 farms), a median of 1 farm was infected by day 60 (IQR 1–2; maximum 219) (Supplementary Material Figure S20). Local transmission was the dominant transmission route contributing 68.0%, followed by pig trucks (16.8%) and pig movements (13.0%). The share of pig trucks rose from 0.1% in days 1–15 to 12.0% in days 16–30 and 34.1% in days 31–60, while local transmission fell from 84.7% to 47.4%.

#### Great Lakes

In the Great Lakes (692 farms), a median of 1 farm was infected by day 60 (IQR 1–2; maximum 37) (Supplementary Material Figure S21). Local transmission caused 84.4%, followed by pig movements (7.3%) and other trucks (6.7%); no farms were infected through pig-transport trucks. Pig movements contributed most in days 1–15 (15.8%), whereas other trucks increased to 11.4% in days 31–60.

#### West South

In the West South (172 farms), a median of 2 farms were infected by day 60 (IQR 1–5; maximum 25) (Supplementary Material Figure S22). Local transmission caused 79.4%, followed by pig movements (18.2%) and pig trucks (2.0%); pig movements contributed most in days 1–15 (31.0%).

#### South East

Between-farm spread was limited in the South East (151 farms) and the median number of infected farms remained at one, the index farm (IQR 1–1; maximum 5) (Supplementary Material Figure S23). Local transmission caused 99.3% and airborne spread the remainder, as no truck movement data were available.

## 5. Discussion

We extended our previously developed barn-level ASFV transmission model (Galvis et al., 2025a; Deka et al., 2025) to simulate ASFV spread within and between 5,963 commercial swine farms across five U.S. pork-producing regions, linking transmission from pens to rooms, barns, farms and their surrounding environments. To our knowledge, this is the first study to calibrate both within-farm and between-farm ASFV transmission within a unified modeling framework, using empirical data on farm structure, demographic and movement data. Between-farm transmission was calibrated for the East Coast and Central Plains regions, where sufficient data were available to support robust calibration. The calibrated models were subsequently applied to Great Lakes, West South and South East regions with limited empirical data to explore potential regional differences in ASFV transmission dynamics. Using this framework, we characterized ASFV transmission under uncontrolled outbreak scenarios, quantifying the relative contributions of seven within-farm and seven between-farm transmission pathways, the timing of between-barn and between-farm spread, outbreak detection, and overall outbreak size. Together, these findings provide a baseline characterization of ASFV transmission dynamics across multiple production and geographic scales, establishing a modeling framework for evaluating and optimizing surveillance and control strategies in the U.S. swine industry.

### 5.1. ASFV transmission at within-farm level

We calibrated the within-farm transmission model using a predefined ranking of transmission routes based on their expected relative contributions to ASFV spread, to guide the calibration toward plausible real-world conditions (Deka et al., 2025; Liu et al., 2021; Sykes et al., 2023). However, we allowed the magnitude of each route’s contribution to vary, such that transmission routes could have similar contributions despite their predefined ranking or exhibit substantial differences in their relative contributions to disease spread. For instance, within-pen pig-to-pig contact contributed 1.8 to 10.9 times more to disease spread than the other non-airborne within-barn transmission routes. In contrast, between-pen airborne transmission contributed 12 to 26 times less, and within-pen airborne transmission more than 600 times less, than within-pen contact and fecal transmission. The particularly low contribution of airborne transmission, especially within pens, emerged from the calibration process, as higher airborne transmission coefficients resulted in *R*_0_ exceeding the empirical ranges used for calibration. Consequently, the calibration favored lower airborne transmission contributions to reproduce the reported *R*_0_ values under the assumed pathway hierarchy. Although these findings are broadly consistent with literature suggesting a limited role for airborne ASFV transmission (Olesen et al., 2017; de Carvalho Ferreira et al., 2013b), their interpretation remains conditional on the model assumptions and calibration constraints. Overall, these findings provide a quantitative assessment of the relative contributions of different transmission pathways, which may help prioritize targeted disease control interventions.

In the unified within-farm and between-farm transmission model, most transmission pathways retained the relative contribution ranking established during within-farm calibration, except for direct pig-to-pig contact between pens. This pathway moved up one position in the ranking, exceeding the contribution of within-pen fecal transmission by 3.6% (Supplementary Material Tables S10 and S11). This difference may be attributable to variations in farm structure and demographics, as within-farm transmission parameters were calibrated using a single 40-pen finisher room and subsequently applied to all other farms to reduce computational demands. Consequently, differences in barn and pen layouts, pig population, and farm types may influence the relative contributions of individual transmission pathways (Fleming et al., 2026). Nevertheless, the aggregated contributions of within-pen (63.62%) and between-pen (32.45%) transmission in the unified model remained comparable to those estimated during the single-room calibration (65.90% and 30.56%, respectively) (Figure 5 and Supplementary Figure S24). Although these findings suggest that the overall distribution of within-farm transmission remained relatively stable, the extent to which differences in stocking density and barn configuration influence individual transmission pathways remains uncertain. The proposed modeling framework provides an opportunity to systematically investigate these effects. However, such analyses were beyond the scope of the present study and warrant further investigation.

The relative contributions of transmission pathways estimated in the present study differed from those reported in our previous within-farm ASFV transmission modeling study (Deka et al., 2025). For example, Deka et al. (2025) identified between-pen transmission through direct pig-to-pig contact and fecal contamination as the dominant pathways, accounting for a combined 66% of within-farm transmission, compared with approximately 31% in the present study. These differences are likely attributable to methodological differences in the parameterization and calibration of the two models. In the present study, transmission coefficients were jointly calibrated against empirically reported *R*_0_, while incorporating a predefined hierarchical ranking of transmission pathways based on their expected relative contributions to disease spread. In contrast, Deka et al. (2025) parameterized transmission pathways using coefficients obtained from multiple published studies. Although these coefficients were transformed and adjusted to fit the model structure, differences in the epidemiological contexts, underlying assumptions, parameter definitions, and mathematical formulations of the original studies may have affected their consistency and applicability within the transmission framework. Consequently, the relative contributions estimated in the previous study may partly reflect uncertainties associated with integrating parameters derived from heterogeneous sources (Hazelbag et al., 2020). For example, within-herd ASF transmission parameters estimated from field outbreak data can differ from those obtained in experimental settings (Guinat et al., 2018). The calibration approach adopted in the present study provides an internally consistent and transparent parameterization, ensuring that the combined effects of transmission pathways reproduce empirically reported *R*_0_ values while maintaining biologically plausible relationships among pathways.

An important feature of our modeling framework is its ability to simulate ASFV transmission across multiple spatial scales, from individual pigs and pens to rooms and barns within a farm. In infected farms with more than one barn, all barns became infected after a median of 6 days (IQR: 2–9), mainly through local transmission from other barns (86.14%) while aerosol accounted for 13.86%. Current U.S. ASFV response plans prioritize depopulation of infected premises (United States Department of Agriculture, Animal and Plant Health Inspection Service, 2023), which may represent substantial economic losses (Niederwerder, 2021), particularly on large, multi-barn farms. By explicitly modeling barn-level transmission, our framework provides an opportunity to evaluate alternative control strategies, such as targeted depopulation of infected barns combined with enhanced surveillance of unaffected barns. Additionally, interventions aimed at reducing connectivity between barns (e.g., human movement restrictions) could limit further virus introductions into susceptible barns (Dee et al., 2010; Alarcón et al., 2021). Although these strategies were not evaluated in the present study, the proposed framework could support future assessments of their effectiveness and feasibility, providing evidence to inform more flexible ASFV control decisions.

### 5.2. ASFV transmission at between-farm level

Between-farm transmission was calibrated using an approach similar to that applied to within-farm transmission, allowing the magnitude of each pathway’s contribution to vary during calibration. Although the results of the unified within-farm and between-farm transmission model were consistent with these calibration assumptions, the relative contributions of individual pathways changed substantially over the 60-day simulated epidemic (Figure 7). For instance, direct pig movements accounted for 96.3% of between-farm transmission on day 5, declining to 9.1% by day 60. In contrast, transmission associated with trucks transporting pigs between farms (pig trucks) increased from 0.4% by day 5 to 40.6% by day 60. Meanwhile, the contribution of other transmission routes changed less markedly over time. For example, the contribution of local transmission declined from a peak of 59.61% during days 1–15 to 38.93% during days 31–60, while the transmission associated with feed trucks, market trucks, and other trucks increased from less than 1% each during days 1–15 to between 2% and 5% each during days 31–60. These temporal changes likely reflect the evolving epidemiological conditions and patterns of connectivity between farms as the epidemic progresses (Ferdousi et al., 2019; Boklund et al., 2020; Mur et al., 2012). During the early stages of an outbreak, direct animal movements may dominate transmission because they provide opportunities for virus introduction into susceptible farms (Gogin et al., 2013; Dixon et al., 2020; Ferdousi et al., 2019; Hu et al., 2021). However, as the number and geographic distribution of infected farms increase, the relative importance of direct animal movements may decline (Sykes et al., 2023; Gogin et al., 2013; Yoo et al., 2021), while indirect transmission pathways, particularly those associated with vehicles visiting multiple premises (Galvis and Machado, 2024; Martin et al., 2026), may become relevant. This pattern is consistent with previous modeling studies (Sykes et al., 2023; Halasa et al., 2016b), which also reported an increasing relative contribution of vehicle-mediated transmission and a declining contribution of animal movements as epidemics progressed. These findings suggest that the relative contribution of each transmission pathway is not static but depends on the epidemic stage and the evolving distribution of infected farms. Consequently, surveillance and control strategies should consider these temporal shifts in transmission dynamics, as interventions targeting the dominant pathways during the early stages of an outbreak may differ from those needed to limit transmission later in an outbreak (Guinat et al., 2017; Probert et al., 2018).

Airborne transmission contributed negligibly to between-farm ASFV spread, accounting for 0.14% of all between-farm transmission events. According to our model framework, these transmission events likely occurred between farms in close proximity, in neighboring 1 km × 1 km pixels, where shorter distances allowed infectious viral particles to reach susceptible premises before substantial dispersion. The limited contribution of this pathway is consistent with previous studies suggesting that airborne ASFV transmission is unlikely to be a major driver of between-farm spread (de Carvalho Ferreira et al., 2013b; Olesen et al., 2017). However, the relevance of airborne transmission may differ in epidemiological systems involving wild pigs (Li et al., 2023; Bellini et al., 2021). While biosecurity barriers may limit direct contact between commercial pigs and wildlife (Fleming et al., 2026; Delsart et al., 2020), airborne dissemination could potentially facilitate viral exposure of nearby wild pig populations (Makovska et al., 2023; Brown and Bevins, 2018). The epidemiological importance of this pathway remains uncertain, as ASFV transmission and persistence in wild pigs are more strongly associated with direct contact, environmental contamination, and infectious carcasses (Chenais et al., 2019; Sauter-Louis et al., 2021; Gervasi and Guberti, 2021). Thus, our findings suggest a negligible role for airborne transmission between commercial farms under the simulated conditions, but its potential contribution at the domestic–wild pig interface requires further investigation.

In the East Coast region, simulations without control measures resulted in a median of 67 infected farms (IQR: 5–338), among 2,013 farms over 60 days. This estimate was comparable to the mean of 72 (±100) secondary infected farms reported by Sykes et al. (2023), who modeled ASFV spread across a partially overlapping geographic area using similar transmission period, pathways and parameters calibrated against a previous PED epidemic. Although differences in summary statistics, outbreak distributions, and modeling assumptions limit direct comparisons, these results suggest a similar magnitude of simulated outbreaks. Comparable findings were reported in France by (Andraud et al., 2022), who simulated ASFV spread over 40 days among 12,397 herds without control measures. Here, the ASFV introductions into breeding herds led to a median of 12 secondary cases (up to 52). In our simulations, a median of 11 secondary farms (IQR 1–40) were infected by day 40. Together, these findings suggest ASFV outbreaks without the implementation of control actions may remain limited to a small number of farms in half of the scenarios during the early stages of an epidemic, but substantial variability exists, with some simulations producing considerably larger outbreaks. Indeed, in our most severe scenarios, up to 67.3% of farms became infected by day 60, highlighting the potential for extensive disease spread, particularly when initial infections occur in highly connected farms (Lee et al., 2021; Sykes et al., 2023; Andraud et al., 2022).

### 5.3. Regional differences in ASFV spread

ASFV spread differed substantially across the five simulated U.S. regions. The East Coast, in which we had the most complete data, experienced the largest outbreaks, with a median of 67 infected farms (IQR 5–338) by day 60, compared with medians of 1–2 infected farms in the other regions. The Central Plains, for which farm population data were extensive, had a median of 1 infected farm (IQR 1–2), and its largest outbreak (219 farms) was 84% smaller than that in the East Coast (1,354 farms). The remaining regions in which we did not have complete data (Great Lakes, West South, and South East) had smaller outbreaks, with medians of 1 to 2 infected farms and maxima of 5 to 37 farms. Transmission in regions other than East Coast and Central Plains was predominantly driven by local spread (79.4% to 99.3%), as animal and vehicle movement data were largely unavailable. Although regional differences in farm density (Scollo et al., 2023; Mur et al., 2018), production systems, environmental conditions, and biosecurity practices may influence ASFV spread (Gao et al., 2023; Nuanualsuwan et al., 2022), the observed differences in outbreak magnitude likely reflect, at least in part, variations in data availability and completeness rather than underlying epidemiological differences alone (Supplementary Material Table S2). Therefore, while this study provides a framework for exploring ASFV transmission dynamics across major U.S. pork-producing regions, the regional comparisons also highlight how incomplete movement data can influence simulated outbreak dynamics and potentially underestimate transmission through animal and vehicle movements.

### 5.4. Detection and surveillance

Our model incorporated three detection scenarios: detection before regional ASFV notification, detection following notification, and detection triggered by elevated animal mortality. These scenarios aimed to capture differences in producer awareness and surveillance responsiveness throughout an outbreak (Guinat et al., 2016c). Following the first regional ASFV notification, the median time to detection decreased by 47.8% (IQR: 35.9–57.9%) compared with the first infected farm, from 22 days (IQR 18–26) to 11 days (IQR 8–13). Although our estimated detection times, 22 and 11 days, were consistent with previous ASFV modeling studies (Nurmoja et al., 2020; Faverjon et al., 2021; Lamberga et al., 2020), their applicability to actual U.S. outbreak conditions remains uncertain. The U.S. has established ASFV preparedness and response plans, including training for producers, sample collectors, and animal health officials to facilitate early detection and outbreak control (United States Department of Agriculture, Animal and Plant Health Inspection Service, 2023). Consequently, our assumed post-notification surveillance process may be conservative, as enhanced surveillance, contact tracing, and control measures outlined in USDA response plans could accelerate detection and reduce secondary infections (Satici et al., 2026; Sykes et al., 2023), although these interventions were not explicitly modeled.

The timing of the first ASFV detection is particularly important, as the virus may spread to additional farms before producers and animal health authorities become aware of its circulation. For instance, (Guinat et al., 2018) demonstrated that ASFV can circulate undetected within a herd for several weeks before mortality patterns trigger suspicion, partly because of the delay between infection and the onset of clinical signs. In our simulations, secondary farm infections emerged after a median of 16 days (IQR: 11–20), and a median of 2 farms (IQR: 1–5), including the index farm, were infected by the time of the first detection. As highlighted by (Sykes et al., 2023), the connectivity of initially infected farms can substantially influence outbreak progression and the difficulty of disease control, while limitations in diagnostic and testing capacity may further delay detection (Galvis et al., 2025b; Satici et al., 2026). These findings emphasize the importance of early recognition of clinical signs, producer training, and sufficient diagnostic capacity to minimize undetected transmission and increase the likelihood of successful disease eradication (Guinat et al., 2016c; Solikhah et al., 2025; Dione et al., 2018).

## 6. Limitations and further remarks

Because ASFV has not been detected in the U.S., transmission parameters could not be estimated directly from domestic outbreak data (Brown and Bevins, 2018). Therefore, we relied on values available in the literature to calibrate the model, which may not fully represent U.S. production conditions. For example, the target between-farm (*R*_0_) was based on estimates reported from Uganda, Russia, Ukraine, and Vietnam, where production systems, farm sizes, spatial distributions, management practices, and epidemiological conditions differ from those of U.S. commercial swine production (Korennoy et al., 2017; Li et al., 2022b; Mai et al., 2022b; Barongo et al., 2015). Similarly, although the hierarchical ranking of transmission routes was informed by the literature and available knowledge on ASFV transmission, it also incorporated expert judgment and subjective assumptions.

All barns, regardless of production type, were represented with the same structure: each barn was divided into rooms, and each room into rows of pens. This structure reasonably reflects typical finisher, nursery, and wean-to-finish facilities, but not sow farms, where animals are housed in different configurations, including gestation stalls, farrowing crates, and group pens (National Pork Board, 2018). Because this simplified representation differs from typical sow-farm housing systems, the frequency and pattern of contacts among animals across the simulated transmission routes may also differ from real-world conditions, potentially affecting estimates of within-farm transmission.

Although previous ASFV models have examined transmission at both the within-farm and between-farm levels, these processes have often been evaluated independently, limiting the ability to quantify how transmission mechanisms operating at one scale influence epidemic dynamics at another (Halasa et al., 2016b; Hayes et al., 2021; Sykes et al., 2023; Galvis et al., 2025a; Deka et al., 2025). By explicitly linking transmission across pens, rooms, barns, and farms using observed data, the present framework captures the hierarchical structure of commercial swine production and provides a representation of ASFV dissemination. This integrated framework offers advantages for evaluating control and surveillance strategies that may influence transmission at both within- and between-farm scales. For example, the model can be used to simulate restrictions on pig sorting between pens, different barn cleaning protocols, personnel movement management between infected rooms, air filtration, animal sampling programs within pens and barns, mortality-triggered active testing, partial and complete farm depopulation. Because these transmission scales are represented within a single framework, the effects of different interventions and management decisions can be evaluated both locally, within farms, and more broadly, across the production network.

## 7. Conclusion

This study characterized the relative contributions of ASFV transmission pathways within and between commercial swine farms using a calibrated, multiscale modeling framework. Within farms, direct pig-to-pig contact within pens was the dominant transmission pathway, accounting for 43.02% of infections, followed by direct contact between pens (24.21%) and within-pen fecal transmission (20.57%). At the between-farm level, the relative contributions of transmission pathways changed throughout the epidemic, with vehicle-mediated transmission increasing from 7.49% during days 1–15 to 53.38% during days 31–60, while transmission through direct pig movements declined from 32.65% to 7.63% over 60 days. Local transmission also declined, from 59.61% to 38.93%, but remained a leading route. Airborne transmission was negligible, reaching a maximum farm disease contribution of 0.25%. Within infected farms, all barns became infected after a median of 6 days (IQR: 2–9), with local transmission accounting for 86.14% of these events. The first infected farm was detected a median of 22 (IQR: 18–26) days after infection, and enhanced surveillance after the first detection shortened detection delays in subsequently infected farms to 11 (IQR: 8–13) days. Regional differences in outbreak dynamics were also observed, although these may partly reflect variations in data availability rather than underlying epidemiological differences. Overall, our findings provide insights into ASFV transmission across multiple spatial and production scales and establish a modeling framework for evaluating surveillance and control strategies in the U.S. swine industry.

## Supplementary Material

## Distribution of barns in five regions of the U.S

**Figure 1:**
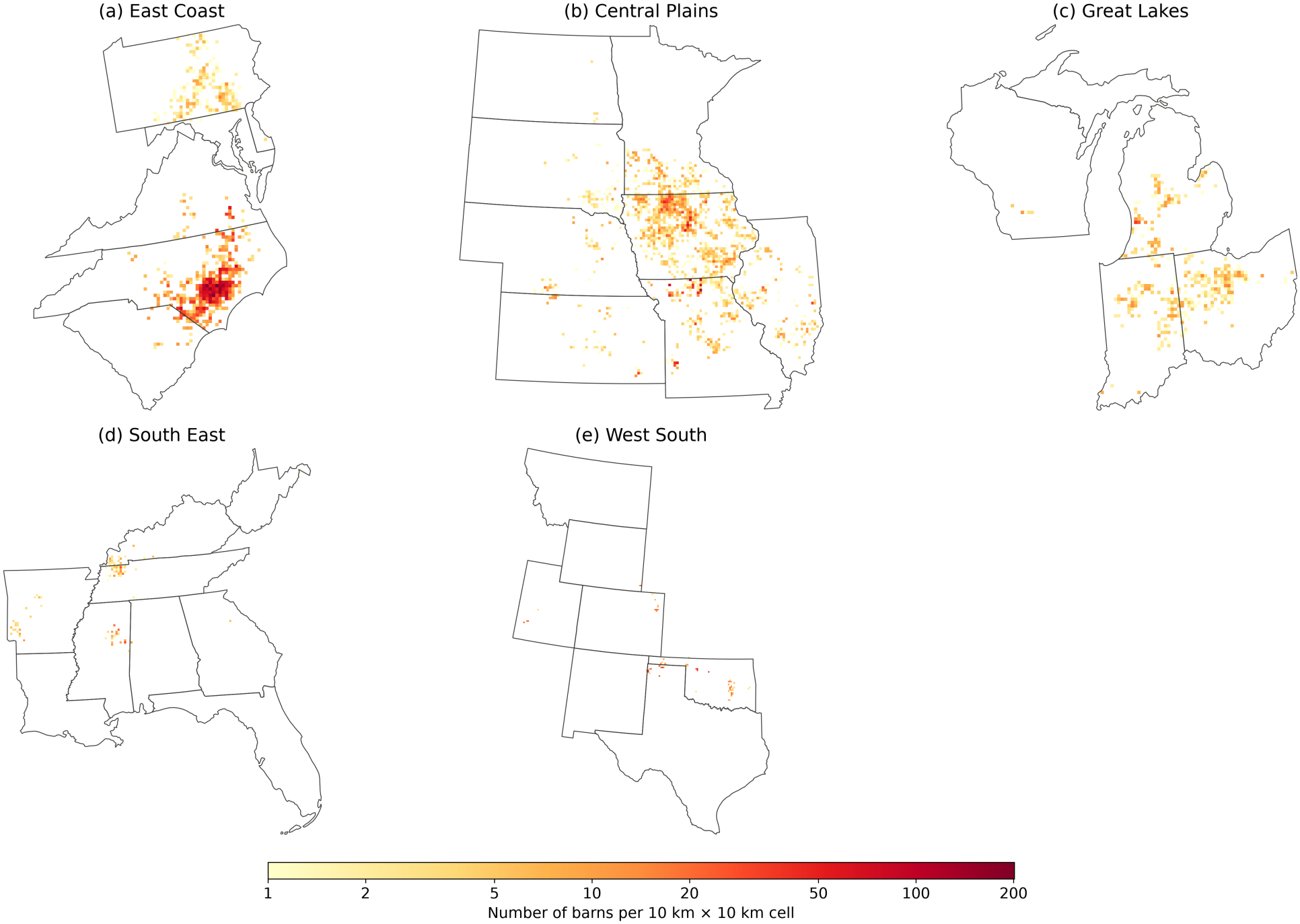
Barn density across the five study regions: (a) East Coast, (b) Central Plains, (c) Great Lakes, (d) South East and (e) West South. Colors give the number of barns per 10 km *×* 10 km cell on a shared logarithmic scale; white cells contain no barns. Barns were aggregated to 10 km cells for display only; the transmission model operates on a 1 km *×* 1 km grid.

### Farm and barn data

### 2.1. Schematic of a barn with two rooms

**Figure 2:**
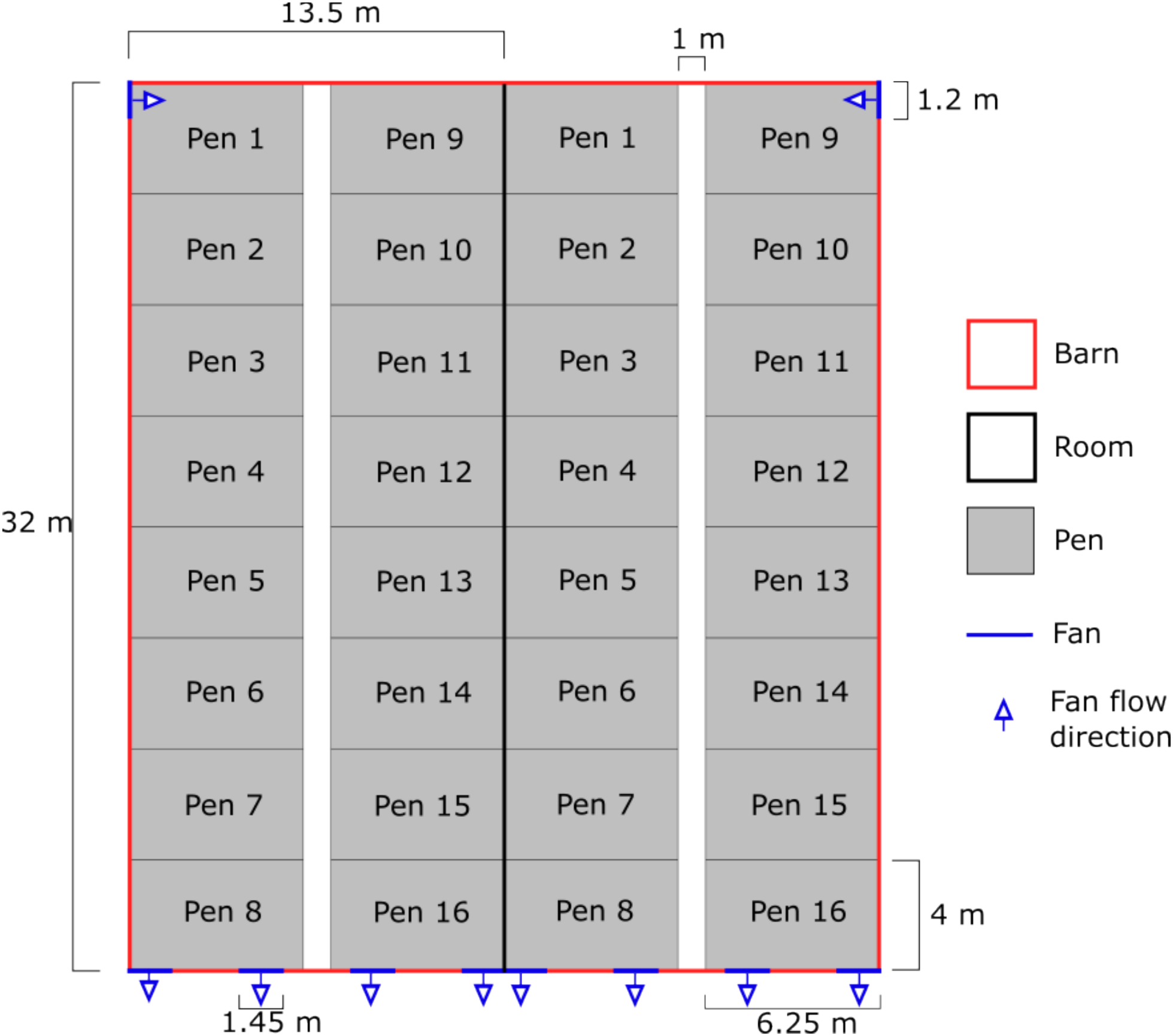
A schematic of a finisher barn with two rooms separated by solid black lines. In this example, each room fits 16 pens, arranged in two rows of eight pens each. The solid white line represents the walkway between the two rows of pens.

### 2.2. Description of the methodology used to distribute the number of rooms in each barn

We extracted geospatial data and farm records from the Rapid Access Biosecurity application (RABapp™) repository of Secure Pork Supply (SPS) biosecurity plans, digitizing individual building outlines within each premises’ line of separation (LOS) from aerial imagery to obtain 19,535 initial footprints across 6,259 premises (Secure Pork Supply, 2017; Machado et al., 2023; Fleming et al., 2026). To remove manual tracing irregularities, each footprint was projected into a meter-based coordinate system and converted into a standardized rectangle that preserved the building’s centroid, orientation, aspect ratio, and floor area. Next, we filtered the dataset to commercial U.S. growing-pig facilities (finisher, wean-to-finish, and nursery premises) while excluding production types with more complex and heterogenous facilities (Harmon et al., 2001), as well as structures at or below 278.7 m^2^ (3,000 ft^2^) that likely represent non-housing buildings. Following industry housing guidelines (MidWest Plan Service, 1983; National Pork Board, 2018; Safari et al., 2025), each rectangular barn was then partitioned into independent rooms. Barns 100.0 m or shorter kept full-length rooms that were split across their width into *⌈W/*20.0*⌉* equal longitudinal rooms if wider than 20.0 m, while barns longer than 100.0 m were given a 0.91 m (3.0 ft) exterior access hallway and divided lengthwise into *⌈L/*15.0*⌉* rooms. Sow farms were not included in this procedure and were represented using the room and pen layouts available in our database.

### 2.3. Description of the methodology used to distribute pens within the rooms in our database

Within each room, the floor space was divided into two equal, parallel rows of group pens separated by a central 0.91 m (3.0 ft) longitudinal walkway Midwest Plan Service (1983); Structures and Subcommittee (1983). The number of pens in each row was determined using target pen areas based on industry-standard group sizes and floor-space allowances (MidWest Plan Service, 1983; National Pork Board, 2018). Specifically, nursery barns used a target pen area of 18.58 m^2^ (200.0 ft^2^, for 50 pigs at 0.37 m^2^ [4.0 ft^2^] per pig), while finisher and wean-to-finish barns used a target pen area of 22.30 m^2^ (240.0 ft^2^, for 30 pigs at 0.74 m^2^ [8.0 ft^2^] per pig). After subtracting the central walkway, the usable floor area per row was divided by the target pen area and rounded to the nearest integer (with a minimum of one pen per row) to determine the total number of pens in the room. Finally, pen lengths were scaled evenly along the walkway so that both rows filled the entire length of the room without dead space.

**Figure 3:**
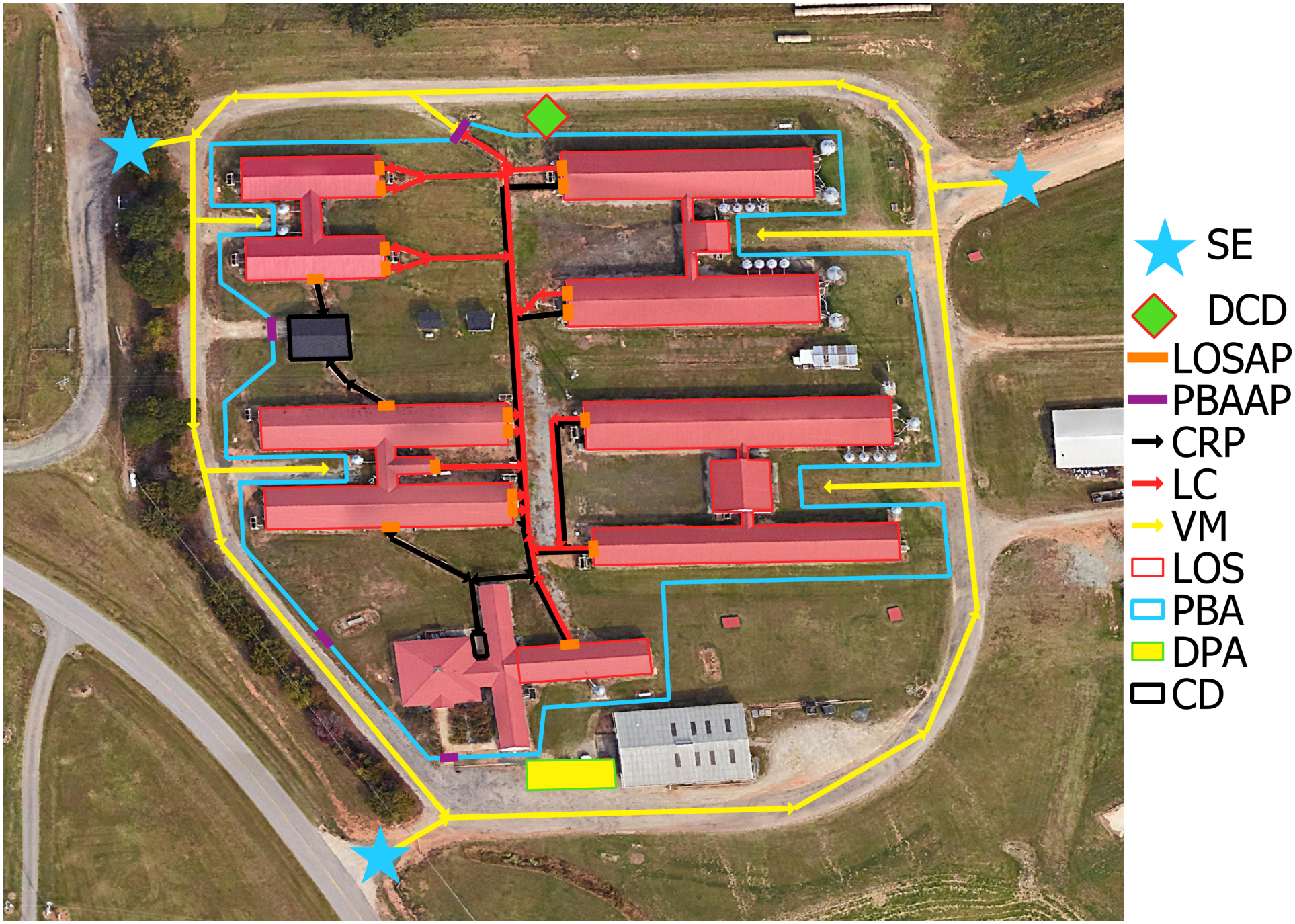
Secure Pork Supply biosecurity plan map with a legend and all features required by the SPS biosecurity plan, including the 1) Site Entry (SE), symbolized by a blue star; 2) Designated Cleaning and Disinfection Station (DCD), symbolized by a green diamond with a red outline; 3) Line of Separation Access Point (LOSAP), symbolized by an orange line on the LOS; 4) Perimeter Buffer Area Access Point (PBAAP), symbolized with a purple line on the PBA; 5) Carcass Disposal Pathway (CRP), symbolized with a black arrow; 6) Loading Chute (LC), symbolized with a red arrow; 7) Vehicle Movement (VM), symbolized with a yellow arrow; 8) Line of Separation (LOS), symbolized with a red polygonal boundary; 9) Perimeter Buffer Area (PBA), symbolized with a light blue boundary fully enclosing the LOS; 10) Designated Parking Area (DPA), symbolized by a yellow rectangle with a green outline; and 11) Carcass Disposal (CD), symbolized with a black rectangle.

### 2.4. Distribution of pigs per pen

To calculate pig populations, each pen’s floor area was divided by recommended floor-space allowances from the National Pork Board (2018): 0.37 m^2^ (4.0 ft^2^) per pig for nursery pens and 0.74 m^2^ (8.0 ft^2^) per pig for finisher and wean-to-finish pens. We then validated the synthesized populations by summing the simulated pig populations across all barns on each modeled growing-pig premises (sow farms were not included in this check) and dividing that total by the producer-reported capacity in RABapp™, summarizing agreement overall and by production type. At the barn level, we compared our synthesized layouts against digitized floor plans from Merenda et al. (2025) across 42 matched growing-pig barns (18 finisher, 12 wean-to-finish, and 12 nursery barns across 17 premises).

## Method

### 3.1. Time to detection under passive surveillance

To assess the plausibility of the passive surveillance detection probabilities, we simulated the introduction of a single latently infected (*E_u_*) pig into one multi-barn farm (three barns) located in the East Coast region. All between-farm transmission routes (pig movements, vehicle movements, local transmission, and airborne spread) were disabled, so that only within-farm spread was simulated. Active surveillance based on mortality thresholds was kept as in the main simulations, and the daily passive detection probability was held constant from the day of introduction at either 0.2% or 6%; the 6% scenario therefore represents a farm infected after ASFV had already been confirmed in the region. Simulations were run for 60 days. Under the baseline probability of 0.2%, the median time from introduction to first detection was 22 days (IQR: 17–27), compared with 12 days (IQR: 10–13) under the increased probability of 6% (Figure 4).

**Figure 4:**
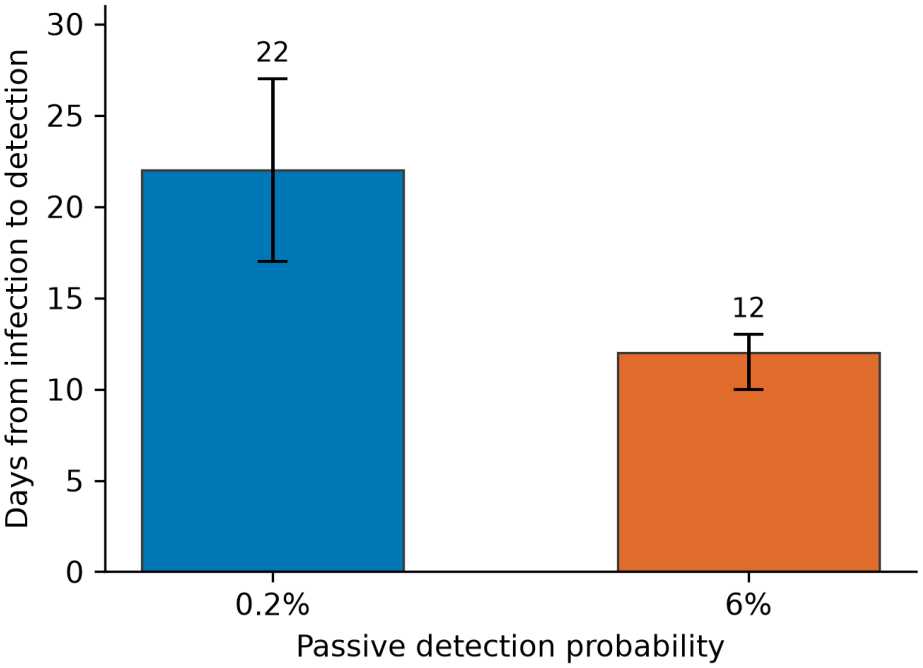
Median days to first detection of African swine fever virus on a single farm following the introduction of one latently infected pig, under a daily passive detection probability of 0.2% (baseline) and 6% (increased passive surveillance). Results are based on 500 simulations per scenario.

### 3.2. Time to detection under active surveillance

Active surveillance was triggered when cumulative mortality went above a threshold that changed over time (Figure 5). We used two thresholds: one before ASFV was detected in the region and one after it was detected.

Before any detected case, the threshold was much higher, rising from 0.5% on day 1 to 7% on day 14, 15% on day 30 and 35% on day 60 (Figure 5-green dotted line). This represents farms that do not suspect ASFV and only react when mortality is high, as seen in first outbreaks where ASFV was confirmed only after high mortality, for example 35.2% in Taiwan Hsu et al. (2026).

Background (non-ASFV) mortality followed a PERT distribution, with a most likely value of 6% over 175 days (minimum 0%, maximum 12%). After at least one detected case, the threshold was set 40% higher than the highest normal mortality expected on each day, so that active surveillance started as soon as mortality was clearly above normal Faverjon et al. (2021). This threshold rose from 0.15% on day 1 to 3.7% on day 60 (Figure 5-red dashed line).

No numeric mortality threshold for suspecting ASFV is defined in U.S. guidelines; suspicion is based on sick or dead pigs with clinical signs consistent with ASFV and surveillance is intensified once a case has been confirmed United States Department of Agriculture, Animal and Plant Health Inspection Service (2023); Nielsen et al. (2017); Lamberga et al. (2020). Because ASFV has never been reported in the United States, producers are unlikely to suspect ASFV before a first case, so the threshold before detection was set high, whereas after a detected case it was lowered to just above background mortality, in line with mortality-based early detection systems Faverjon et al. (2021). In the East Coast simulations, the first detection in the region resulted from passive surveillance in 97.7% of simulations and from active surveillance in only 2.3%. At that time, cumulative mortality in the detected barn was a median of 2.0% (IQR: 0.8–4.4%), well below the threshold of 11.5% on day 23, the median day of the first detection, and close to the 2.55% barn mortality associated with detection in previous modeling studies Nielsen et al. (2017). By day 60, passive surveillance accounted for 99% of detections, compared with only 1% of active surveillance. The timing of the first detection was therefore driven by passive surveillance, while the threshold before detection ensured that barns missed by passive surveillance were still detected once mortality became high. Given ongoing ASFV awareness and training efforts among U.S. swine producers United States Department of Agriculture, Animal and Plant Health Inspection Service (2023); Cochran et al. (2023); Schambow et al. (2022), clinical suspicion and detection may occur before mortality reaches elevated levels, as suggested by our results. However, the actual ability of producers to recognize ASFV clinical signs and their response times following an introduction remain uncertain. Therefore, these estimates may change as additional evidence on producer responses and mortality-based surveillance guidelines becomes available United States Department of Agriculture, Animal and Plant Health Inspection Service (2023).

**Figure 5:**
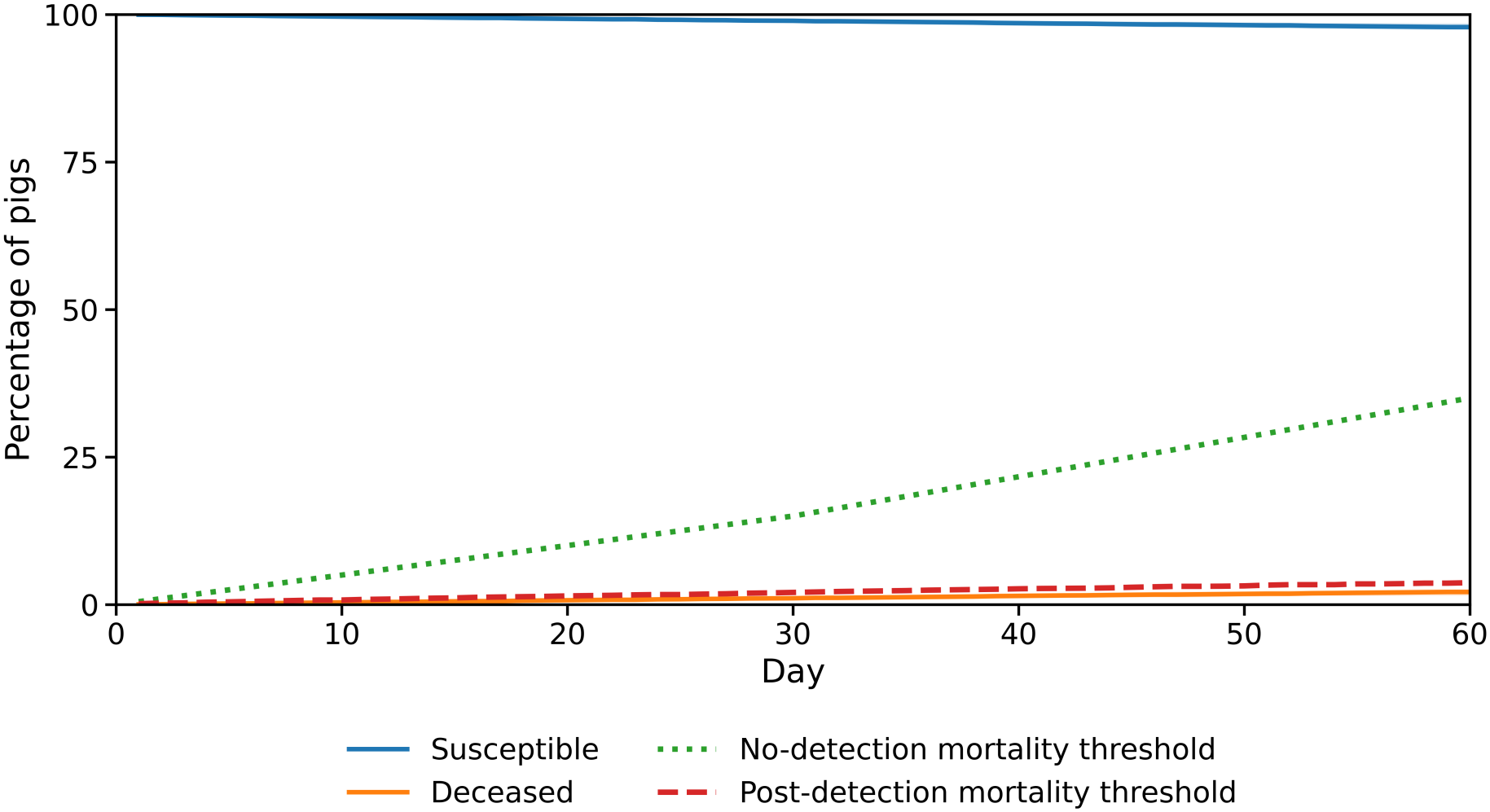
Mortality thresholds used to trigger active surveillance. The green dotted line shows the cumulative mortality threshold required to initiate active surveillance before any case had been detected, and the red dashed line the lower threshold applied after a detected case, derived from simulations of a single finisher room with 40 pens without ASFV over 175 days (first 60 days shown). The orange line shows the simulated cumulative background (non-ASFV) mortality and the blue line the proportion of susceptible pigs over time.

### 3.3. Mathematical model of the seven within-room transmission routes

#### 3.3.1. Direct-contact within pens

Direct transmission was assumed to be frequency dependent, with the force of infection proportional to the prevalence of infectious pigs within the pen. The direct-contact force of infection for pen *i* on day *t* was defined as

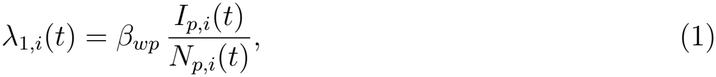

where *β_wp_* denotes the within-pen direct transmission coefficient, *I_p,i_*(*t*) is the number of infectious pigs and *N_p,i_*(*t*) is the number of live pigs in pen *i* at the start of day *t*.

#### 3.3.2. Fecal-contact within pens

Environmental transmission through contaminated feces was represented by the accumulation and persistence of virus within each pen. The fecal viral load of pen *i*, *Q_p,i_*(*t*), was updated at the end of each day as

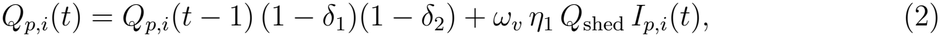

where *ω_v_* is the amount of virus per gram of feces, *Q*_shed_ is the amount of feces shed per infectious pig per day, *η*_1_ is the share of shed feces retained within the pen, and *δ*_1_ and *δ*_2_ are the daily viral decay rate and the daily fraction of feces removed through slatted floors, respectively. The fecal force of infection was calculated from the load at the start of the day as

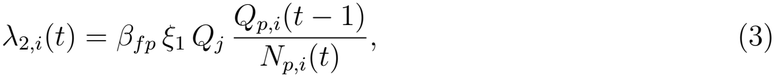

where *ξ*_1_ is the share of ingested feces that originates from the pig’s own pen, *Q_j_* is the amount of feces ingested per pig per day and *β_fp_* is the fecal transmission coefficient.

#### 3.3.3. Airborne within pens

Airborne transmission was modeled through the accumulation of aerosolized virus within the pen. The airborne viral load of pen *i*, *V_b,i_*(*t*), was updated at the end of each day as

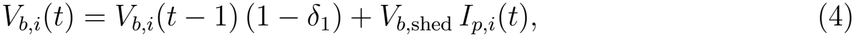

where *V_b,_*_shed_ is the airborne viral shedding rate per infectious pig. The airborne force of infection was then defined as

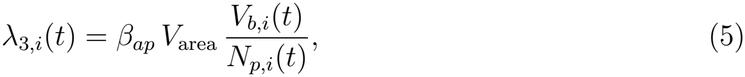

where *V*_area_ is the air volume of the pen and *β_ap_* is the airborne transmission coefficient.

#### 3.3.4. Direct contact between pens

Pens within a room were arranged in rows, and each pen interacted only with its immediate neighbors to the left and right in the same row; pens at the end of a row therefore had a single neighbor. The force of infection was

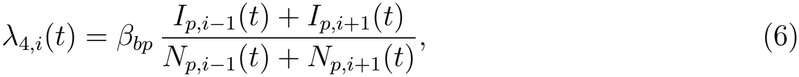

where *β_bp_* is the between-pen direct transmission coefficient, *I_p,i_*_−1_(*t*) and *I_p,i_*_+1_(*t*) are the numbers of infectious pigs and *N_p,i_*_−1_(*t*) and *N_p,i_*_+1_(*t*) the numbers of live pigs in the pens to the left and right of pen *i*. For pens at the end of a row, only the existing neighbor was included.

#### 3.3.5. Fecal contact between pens

Fecal-mediated transmission between pens was driven by feces that each pen sheds toward its neighbors. The outgoing fecal viral load of pen *j*, *Q_in,j_*(*t*), was updated at the end of each day as

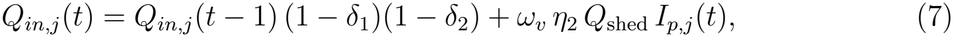

where *η*_2_ is the share of shed feces dispersed toward neighboring pens and *ω_v_*, *Q*_shed_, *δ*_1_ and *δ*_2_ are defined as for within-pen fecal transmission. Because this material is split between the two neighboring pens, pen *i* received half of the outgoing load of each neighbor, and the corresponding fecal force of infection was calculated from the loads at the start of the day as

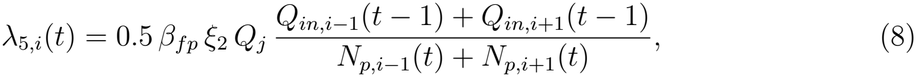

where *ξ*_2_ is the share of ingested feces that originates from neighboring pens, *Q_j_* is the amount of feces ingested per pig per day and *β_fp_* is the fecal transmission coefficient.

**Figure 6:**
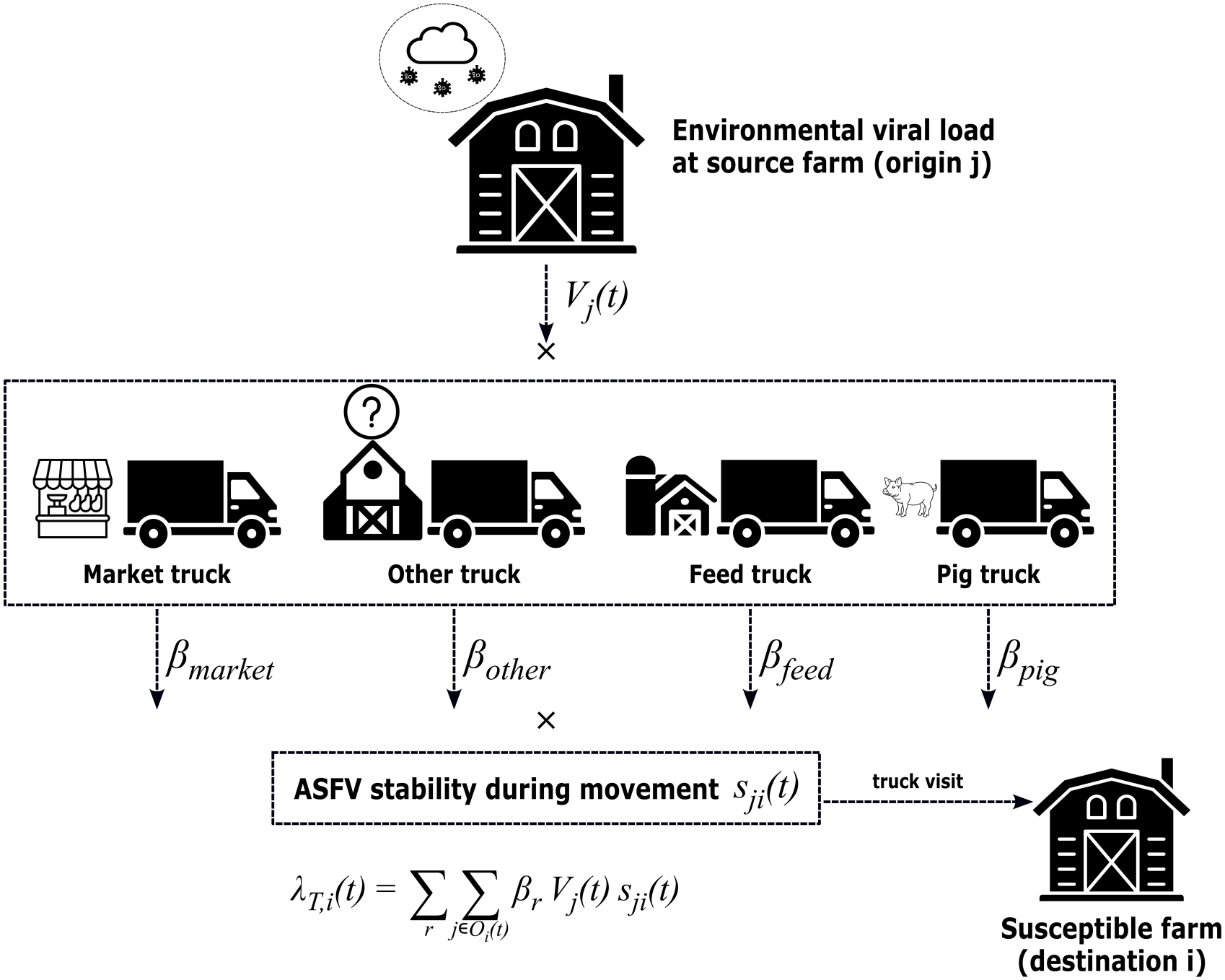
Transportation-mediated force of infection. Environmental viral load at source farm *j* (*V_j_*(*t*)) is transmitted via four vehicle types (pig transport, feed, market, and other trucks). Each has a route-specific transmission coefficient (*β_r_*). ASFV stability during transport is captured by *s_ji_*(*t*). Total force of infection on farm *i*: *λ_T,i_*(*t*) = ∑*_r_* ∑*_j∈Oi_*_(*t*)_ *β_r_V_j_*(*t*)*s_ji_*(*t*).

**Figure 7:**
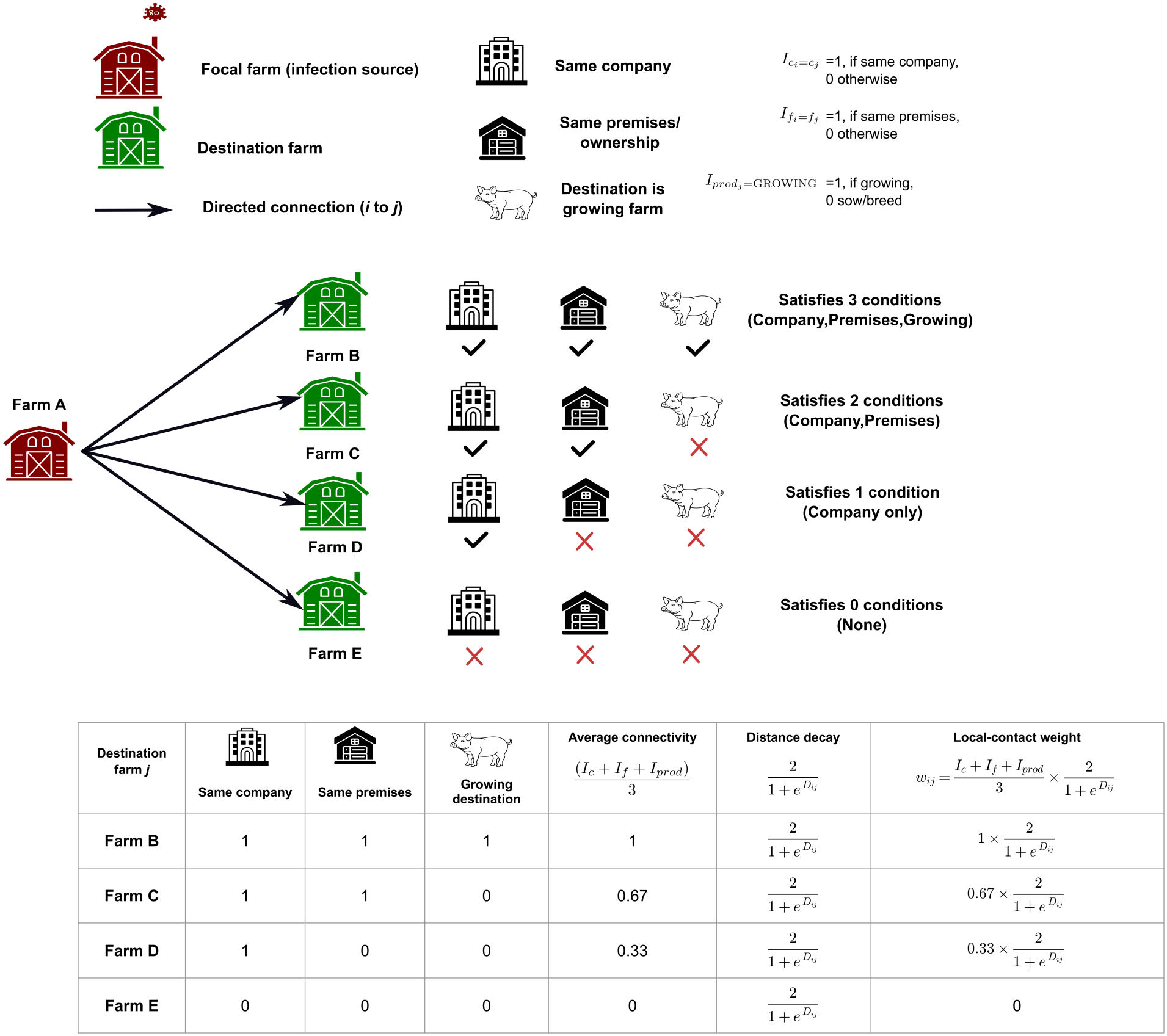
Construction of the local-contact weight between an infected source farm and its neighboring destination farms. An infected focal farm *i* (Farm A) has directed connections to four destination farms *j* (Farms B–E), which differ in how many of three conditions they share with the source: same company (*I_ci=cj_*), same premises or ownership (*I_fi=fj_*), and whether the destination is a growing farm (*I_prodj_* _=GROWING_).

#### 3.3.6. Airborne between pens

Airborne transmission between pens within a room was modeled following our previous within-barn model Deka et al. (2025), in which the dispersion of infectious viral particles between pens was derived from computational fluid dynamics (CFD) simulations of the mechanical ventilation of a commercial finisher room Safari et al. (2025). In these simulations, the transport of airborne virus from each pen to every other pen in the room was used to construct a pen-to-pen transmission matrix, so that the airborne viral load received by a pen depended on its position in the room relative to infected pens and on the ventilation airflow. The force of infection for pigs in pen *i* was

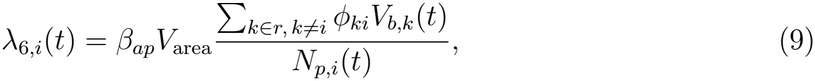

where *ϕ_ki_* is the fraction of the airborne viral load of pen *k* that reaches pen *i*, obtained from the CFD-derived transmission matrix Safari et al. (2025), *V_b,k_*(*t*) is the airborne viral load of pen *k*, and *r* is the room containing pen *i*.

#### 3.3.7. Human-mediated transmission

Human-mediated transmission within rooms was modeled as an indirect pathway driven by the overall prevalence of infection in the room, with force of infection

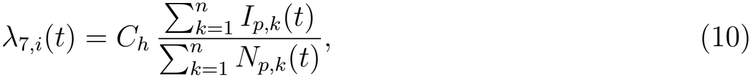

where *C_h_* is the human-mediated transmission coefficient, *n* is the number of pens in the room, and the numerator and denominator are the numbers of infectious and live pigs in the room. This force of infection was the same for all pens of a room.

#### 3.3.8. Pig-movement between pens

Movement of pigs between pens was modeled as a stochastic management process representing routine sorting practices, such as regrouping pigs by size or moving pigs between pens during daily husbandry Deka et al. (2025). Each day, a sorting event occurred in each barn with probability 0.05. During an event, three source pens and three destination pens were selected at random among all pens of the barn, so that pigs could be moved between pens of the same room or of different rooms. From each source pen, up to three pigs of each health state (*S*, *E_u_*, *E_d_*, *C_c_*, *S_c_*, *C*, *D*) were moved to the paired destination pen.

### 3.4. Transportation-Mediated Force of Infection

Figure 6 provides a schematic overview of the truck transportation-mediated force of infection *λ_T,i_*(*t*). The environmental viral load at the source farm, *V_j_*(*t*), is first combined with a route-specific coefficient *β_r_* where *r* = 1, 2, 3, 4 highlights vehicle type. This product is then multiplied by the ASFV stability during movement, *s_ji_*(*t*), which represents the probability that the virus remains viable during transit from farm *j* to farm *i*. The resultant quantity is summed over all vehicle types *r* and all original farms *j* with movements arriving at destination farm *i* on day *t*, yielding *λ_T,i_*(*t*).

### 3.5. Local transmission

To capture the heterogeneity in local transmission between farms, due to factors such as the proximity of farms of different companies, production type, and geographic proximity, a spatial network representation was used, in which each ordered barn pair (*i, j*) is assigned its own contact weight *w_ij_* giving the contact weight from potential source barn *i* to destination barn *j*. Three *N × N* binary matrices were first constructed, one per categorical criterion:

1. *Company*, with *C_ij_* = I_{*c*_*_i_*_=*c*_*_j_* _}_, equal to 1 if farms *i* and *j* were registered under the same company, and 0 otherwise.
2. *Premises*, with *F_ij_* = I_{*f*_*_i_*_=*f*_*_j_* _}_, equal to 1 if farms *i* and *j* shared the same premises/ownership identifier, and 0 otherwise.
3. *Production-type*, with *G_ij_*= I_{*prod*_*_j_* _=GROWING}_, equal to 1 if the *destination* farm *j* was classified as a growing-pig operation, and 0 if farm *j* was a sow/breeding operation.

The distance matrix, with *D_ij_* the distance (km) between farms *i* and *j*, was transformed into a distance-decay weight matrix, *W ^dist^*, using a logistic-type decay function:

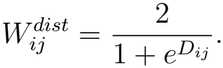

The three binary indicator matrices were averaged element-wise and then scaled by the distance-decay matrix to obtain the local-contact weight matrix:

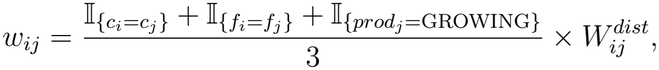

The resulting force of infection on destination farm *j* was

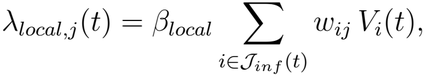

where *β_local_* denotes the local transmission coefficient and *J_inf_* (*t*) is the set of infected farms at time *t*.

For each destination farm *j* with *λ_local,j_*(*t*) *>* 0, infection was introduced with probability 1 *−* exp[*−λ_local,j_*(*t*)]. Upon a successful introduction, between one and five susceptible pens were randomly selected within farm *j*, and at most one susceptible pig per selected pen was moved into the *E_u_* compartment.

Table 6 summarizes how the local-contact weight varies according to the operational relationship between farms and the destination farm’s production type, and quantifies the resulting percentage reduction in local force of infection attributable to the stricter biosecurity practiced on sow/breeding operations relative to growing operations. A weight was assigned for the connection between a source and destination farm based on: same company and ownership, same company only, or no shared company/ownership. Another weight was assigned depending on whether the destination farm was a growing operation or a sow/breeding operation. Farms with the same company and ownership were assigned the highest weights (1 for growing destinations, 0.67 for sow destinations), reflecting their greater shared personnel, equipment, and management practices. Farms sharing only a company affiliation, without common ownership, were assigned (0.67 and 0.33, respectively), while farm pairs with no shared company or ownership were assigned (0.33 and 0, respectively), representing indirect exposure arising primarily from geographic proximity alone. The resulting percentage reduction in local transmission risk for sow farms relative to growing farms increased as the operational relationship between farms weakened: a 33% reduction for farms under the same company and ownership, a 50% reduction for farms sharing only company affiliation, and a 100% reduction (i.e., no local transmission risk via this pathway) for farms with no shared company or ownership. Averaged across all relationship categories, strict biosecurity on sow operations corresponded to an estimated 61% reduction in force of infection relative to growing operations, as noted in (Main Text Section 2.4.3.)

### 3.6. Viral Load Accumulation and Pixel-Level Redistribution

Environmental viral load was first updated within each pen based on the current number of infected pigs. Viral shedding was generated by *C_c_*, *S_c_*, *C*, and *D*, with different shedding weights assigned to each infectious state. The shedding contribution in pen *m* at time *t* was

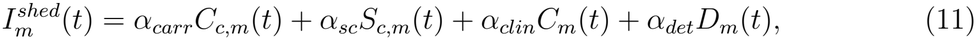

where *C_c,m_*(*t*), *S_c,m_*(*t*), *C_m_*(*t*), and *D_m_*(*t*) denote the number of *C_c_, S_c_, C, D* in pen *m*, respectively. *C* and *D* pigs were assumed to shed virus at the observed rate, corresponding to a relative infectiousness scaling factor of *α* = 1.0 (100% viral shedding rate), whereas *S_c_* and *C_c_* pigs shed virus at *α* = 0.5 (50% viral shedding rate). The relative shedding rates assumed for each infectious compartment are summarized in Table 5. The airborne environmental viral load in each pen was then updated as

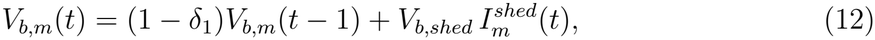

where *δ*_1_ is the daily viral decay rate and *V_b,shed_* is the airborne viral shedding rate per infectious pig.

At the room level, viral load was aggregated across all pens within each room. For room *r*, the total room viral load was

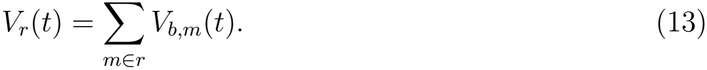

At the barn level, viral load was aggregated across all rooms within each barn. For barn *b*, the total barn viral load was

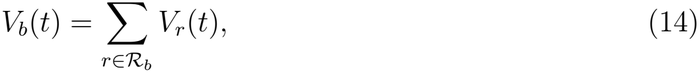

where *R_b_* denotes the set of rooms located in barn *b*.

Pixel-level redistribution was then applied by aggregating viral load from all barns located within each 1 km *×* 1 km pixel. For pixel *p*, the total pixel viral load was

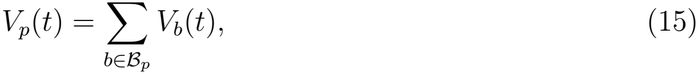

where *B_p_* denotes the set of barns located in pixel *p*. A fraction of this viral load was redistributed to rooms located in neighboring pixels. The amount of viral load made available for pixel-level redistribution was

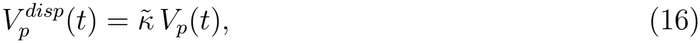

where *κ̃* is the effective pixel-level redistribution coefficient. For a neighboring pixel *q ∈ N* (*p*), the incoming viral load from pixel *p* was

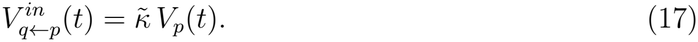

Thus, the total incoming pixel-level viral load received by pixel *q* was

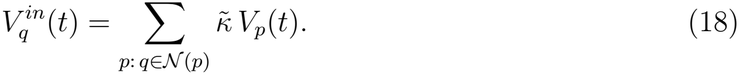

This formulation represents environmental viral accumulation and spatial redistribution through the pixel-neighborhood network.

The pixel-mediated force of infection for a farm *i* located in pixel *q* was then

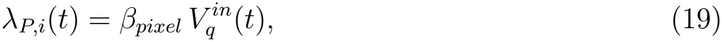

where *β_pixel_* is the pixel-to-farm transmission coefficient (Main Text Section 2.4.4).

**Figure 8:**
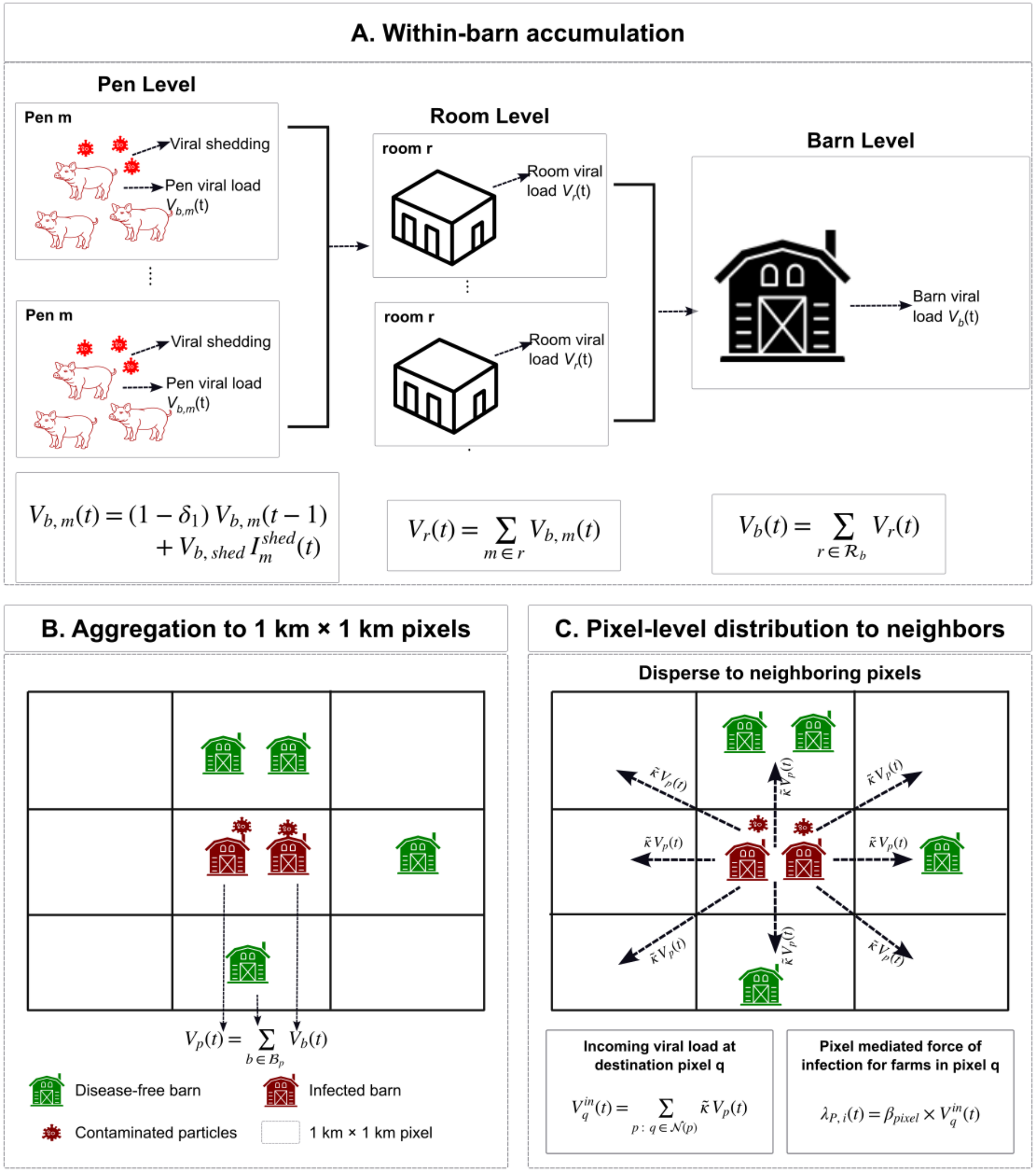
Schematic of the aerosol transmission mechanism between farms. (A) Within-barn accumulation of environmental viral load from pen to room to barn level. (B) Aggregation of barn-level viral load to 1 km *×* 1 km pixels. (C) Pixel-level dispersal of viral load to neighboring pixels and the resulting pixel-mediated force of infection.

## Results

### 4.1. Disease transmission at the within farm level

To compare the calibration setting with the multi-scale simulations on the same basis, we ran 5,000 forward simulations of 60 days in a single room with 40 pens using the 171 accepted within-farm parameter sets; in each simulation, one parameter set and one room were drawn at random and one pig in a randomly chosen pen was seeded. Route contributions were computed in the same way as for the regional simulations: for each simulation and day, new infections up to that day were summed by route and divided by all new infections, and the shares were averaged over the simulations with transmission and then over days 5 to 60. From Figure 24, within-pen direct contact accounted for 37.96% of infections, within-pen fecal transmission for 27.94% and direct contact between pens for 20.34%, reproducing the calibration target ranking (Figure 24 and Table 11). Between-pen fecal transmission accounted for 6.71%, between-pen airborne transmission for 3.51% and human mediated transmission for 3.52%, and within-pen airborne transmission for less than 0.01%. Overall, within-pen routes accounted for 65.90% of infections and between-pen routes for 30.56%.

### 4.2. Between-farm transmission dynamics

Between-farm transmission coefficients were calibrated separately for the East Coast and the Central Plains, whereas the Great Lakes, West South and South East were simulated using the East Coast calibrated between-farm parameters.

**Figure 9:**
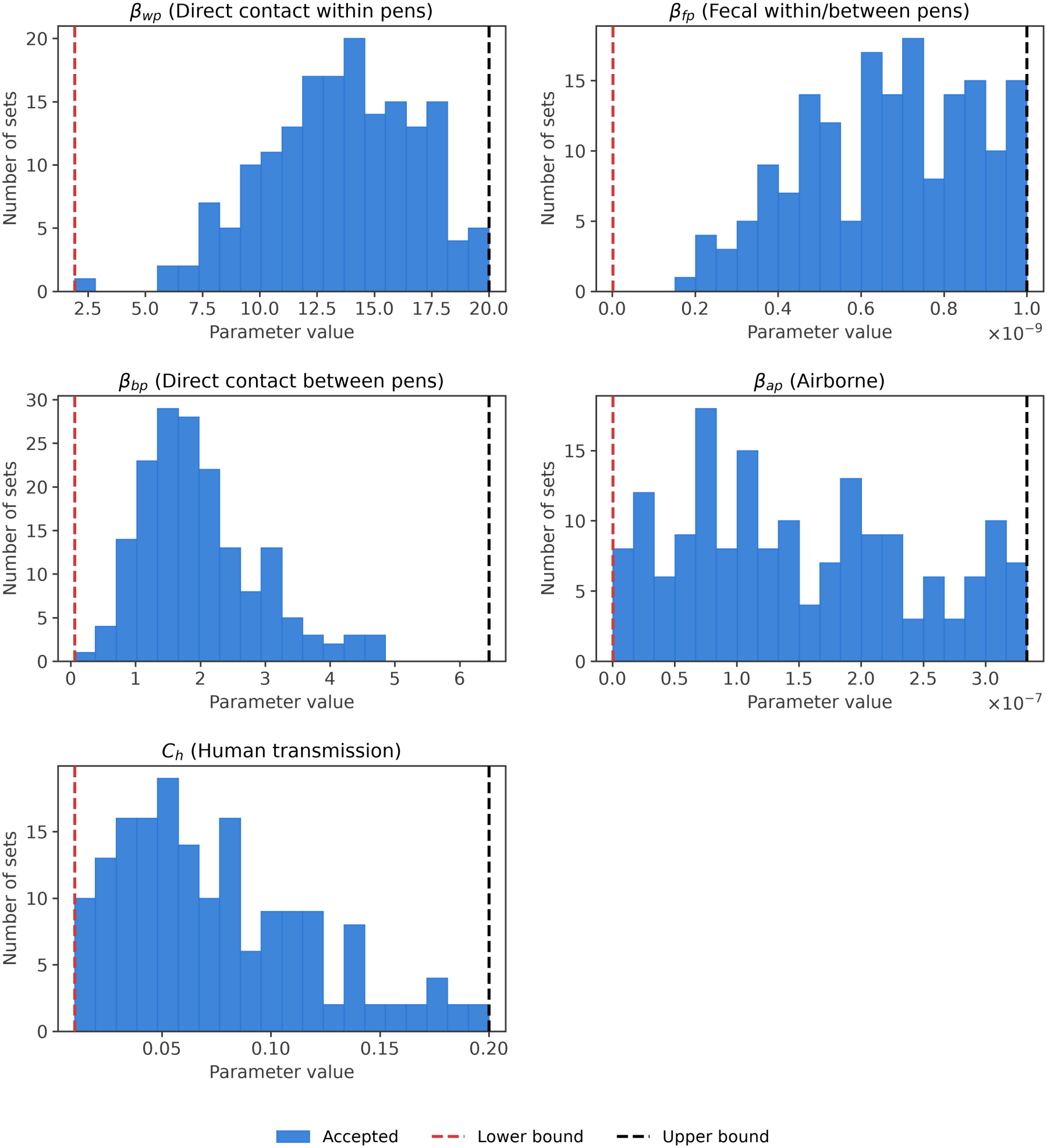
Posterior distributions of the calibrated within-farm transmission parameters, obtained from 171 accepted parameter sets: within-pen direct transmission coefficient (*β_wp_*), within- and between-pen fecal transmission coefficient (*β_fp_*), between-pen direct transmission coefficient (*β_bp_*), airborne transmission coefficient (*β_ap_*), and human-mediated transmission coefficient (*C_h_*). Red and black dashed lines indicate the lower and upper bounds of the uniform prior used during calibration.

**Figure 10:**
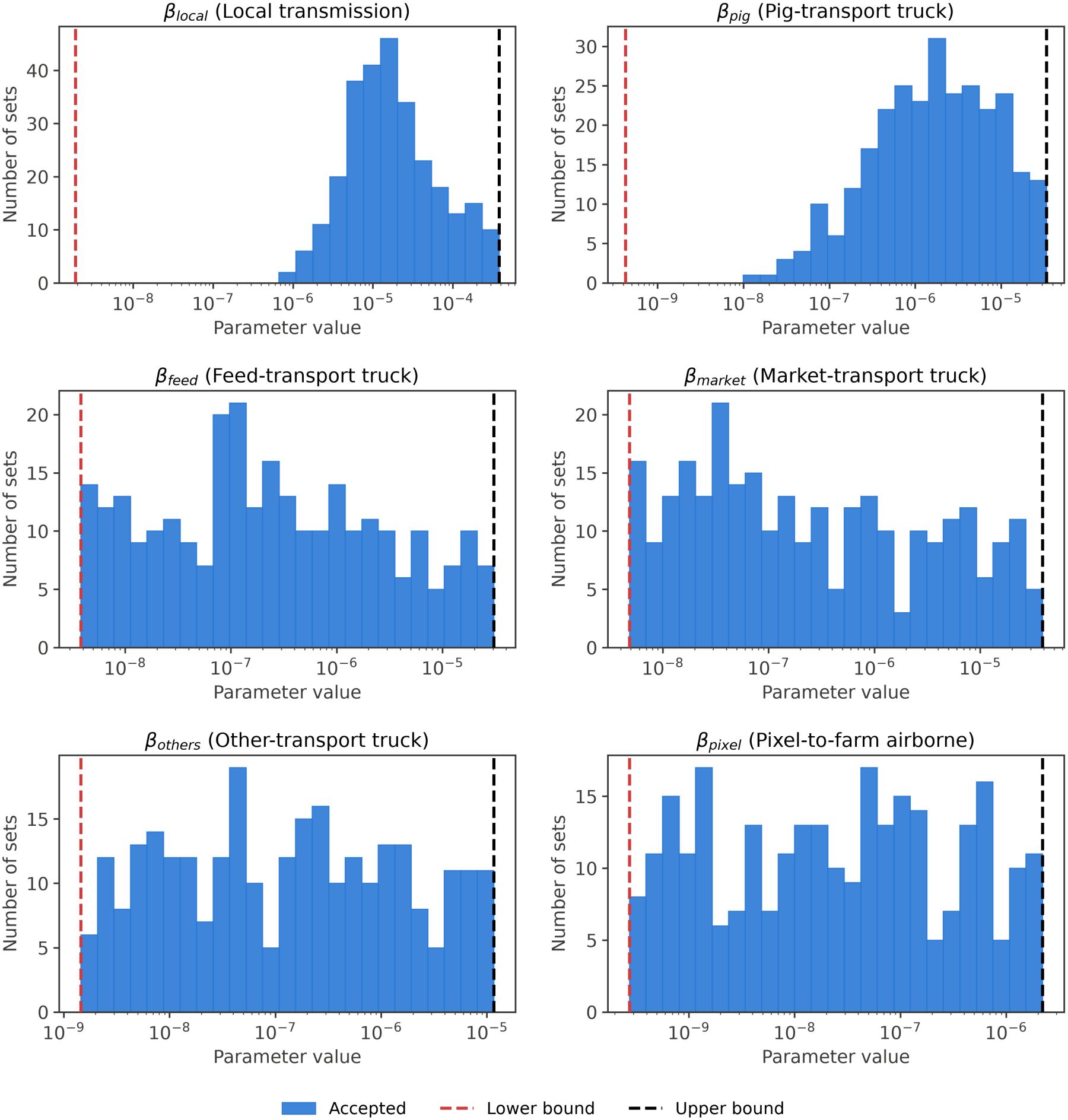
Posterior distributions of the calibrated between-farm transmission parameters for the East Coast region, obtained from 277 accepted parameter sets out of 2,520 sampled from log-uniform priors (10 replicates per set; acceptance rate 11.0%): local (personnel-mediated) transmission (*β_local_*), pig-transport truck (*β_pig_*), feed-transport truck (*β_feed_*), market-transport truck (*β_market_*) and other-transport truck (*β_others_*) transmission coefficients, and pixel-to-farm airborne transmission coefficient (*β_pixel_*). Red and black dashed lines indicate the lower and upper bounds of the prior (log scale).

**Figure 11:**
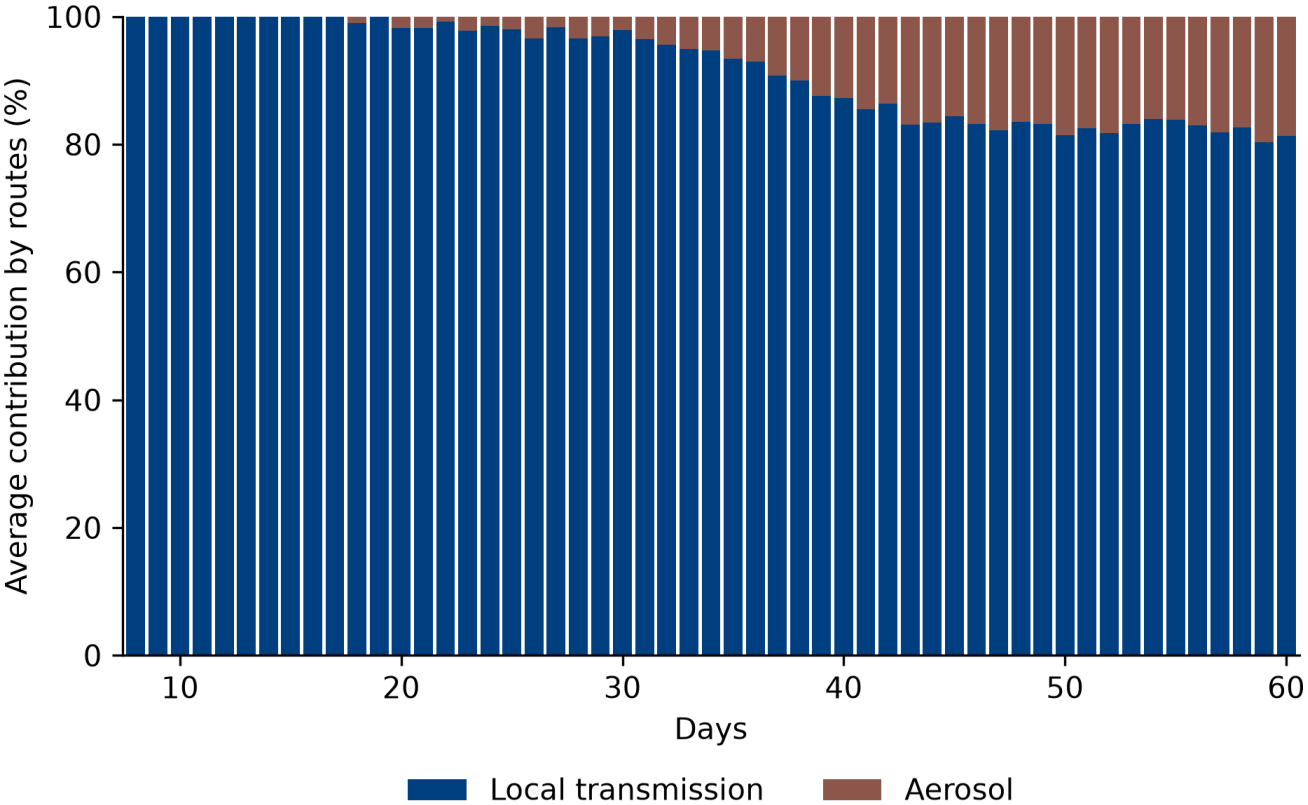
Daily share of barn-to-barn infections within farms by route, East Coast region

**Figure 12:**
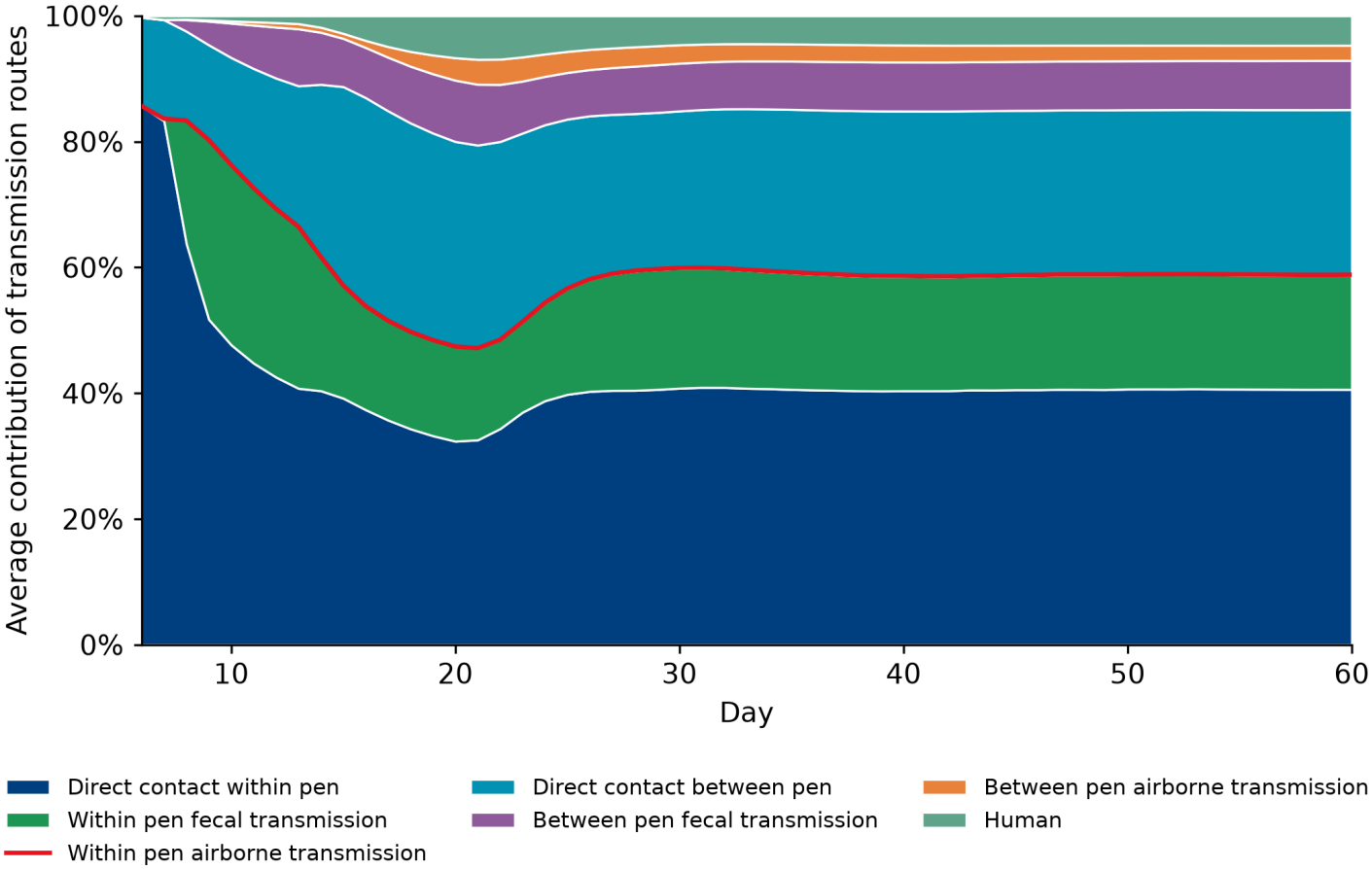
Average contribution of within-barn transmission routes over 60 days of outbreaks in the Central Plains.

**Figure 13:**
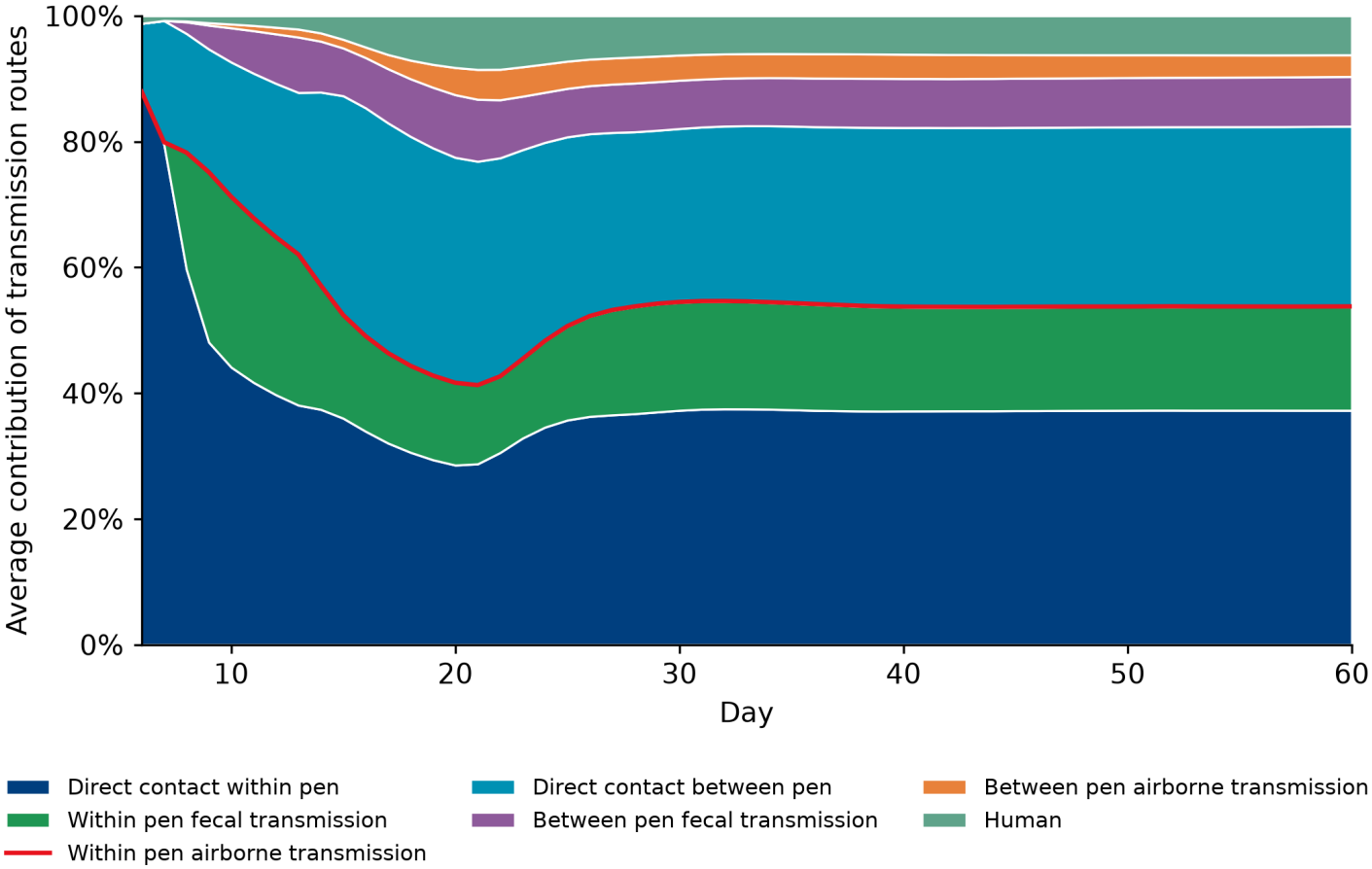
Average contribution of within-barn transmission routes over 60 days of outbreaks in the Great Lakes.

**Figure 14:**
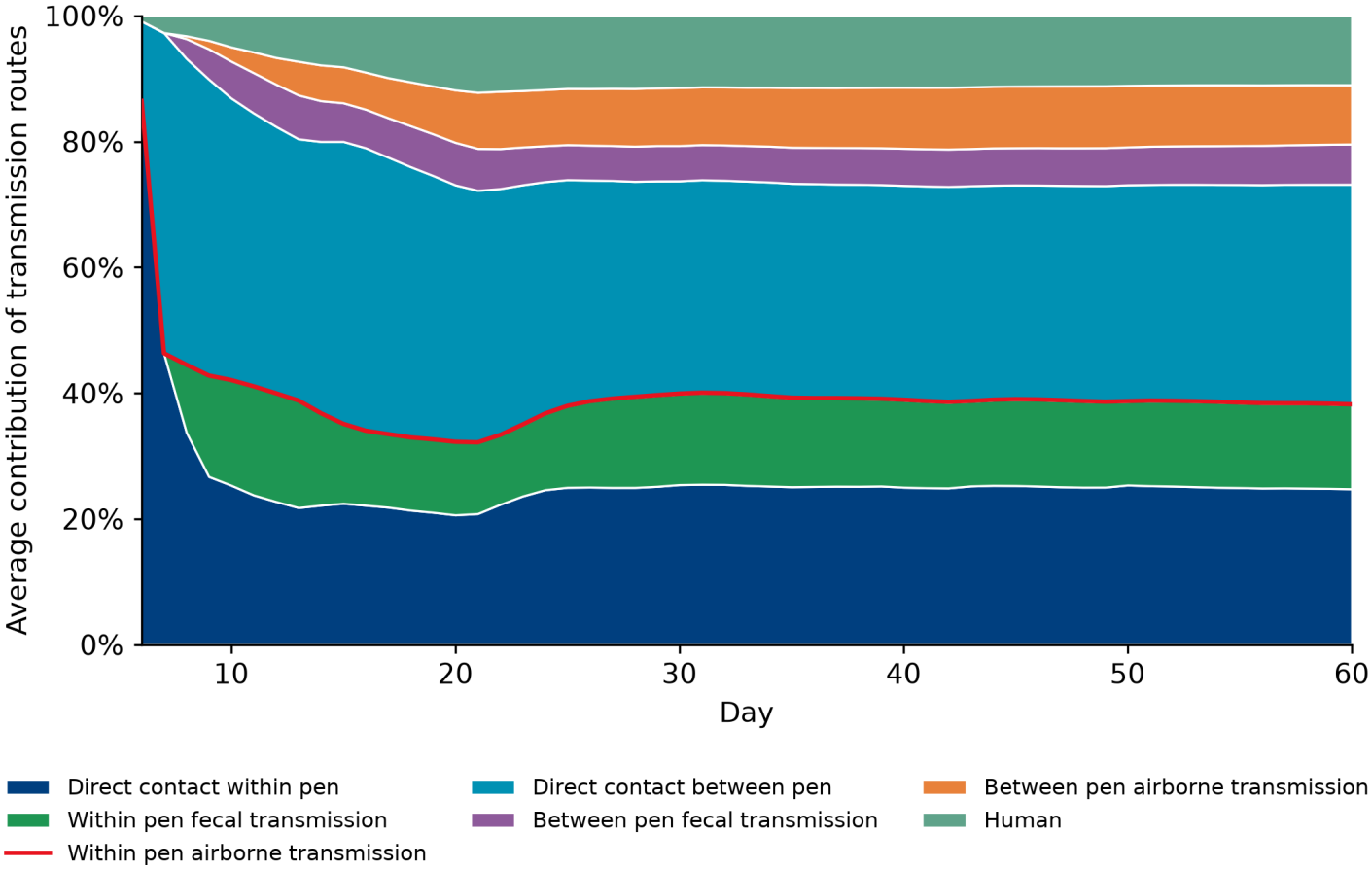
Average contribution of within-barn transmission routes over 60 days of outbreaks in the West South.

**Figure 15:**
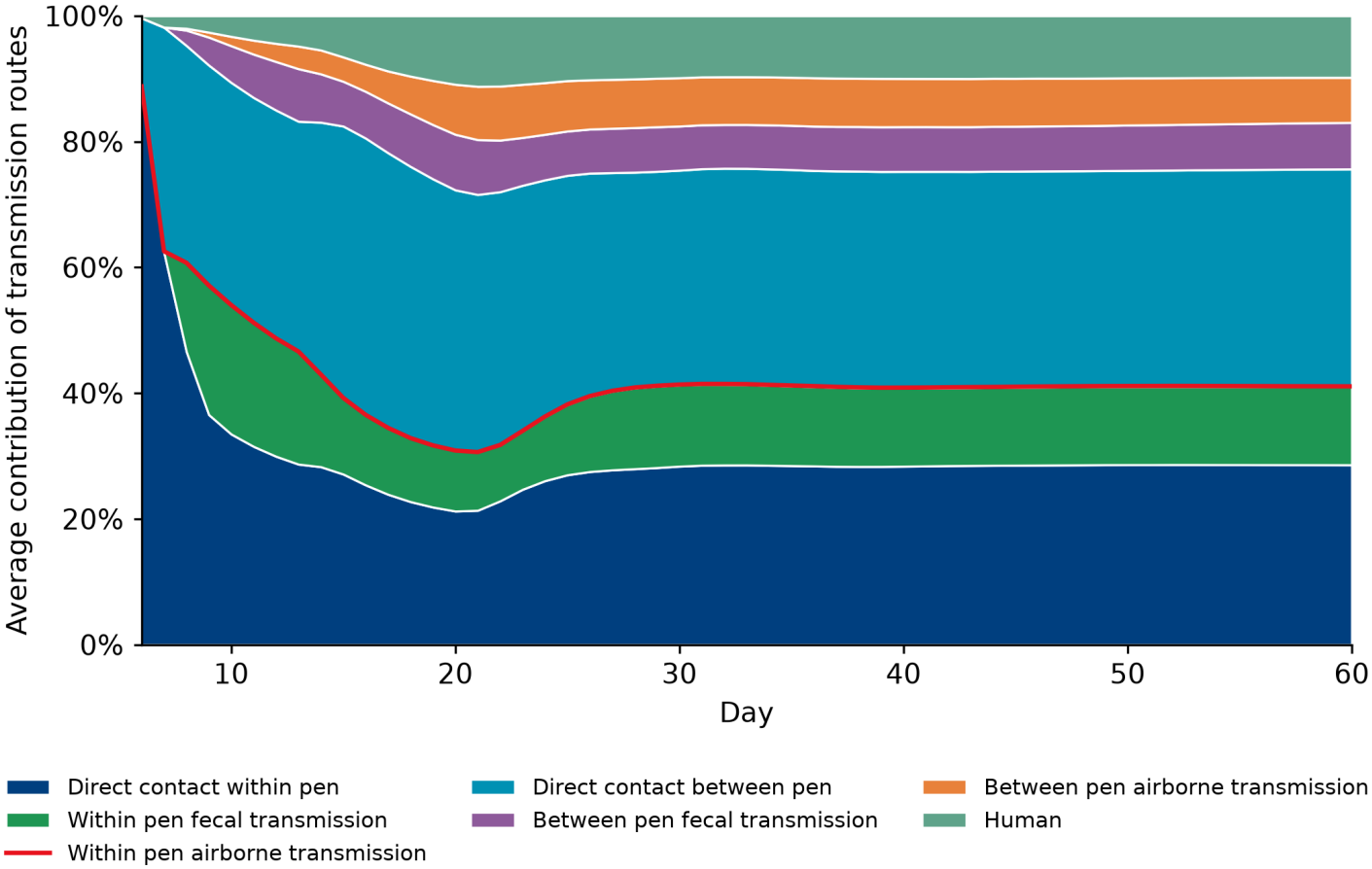
Average contribution of within-barn transmission routes over 60 days of outbreaks in the South East.

**Figure 16:**
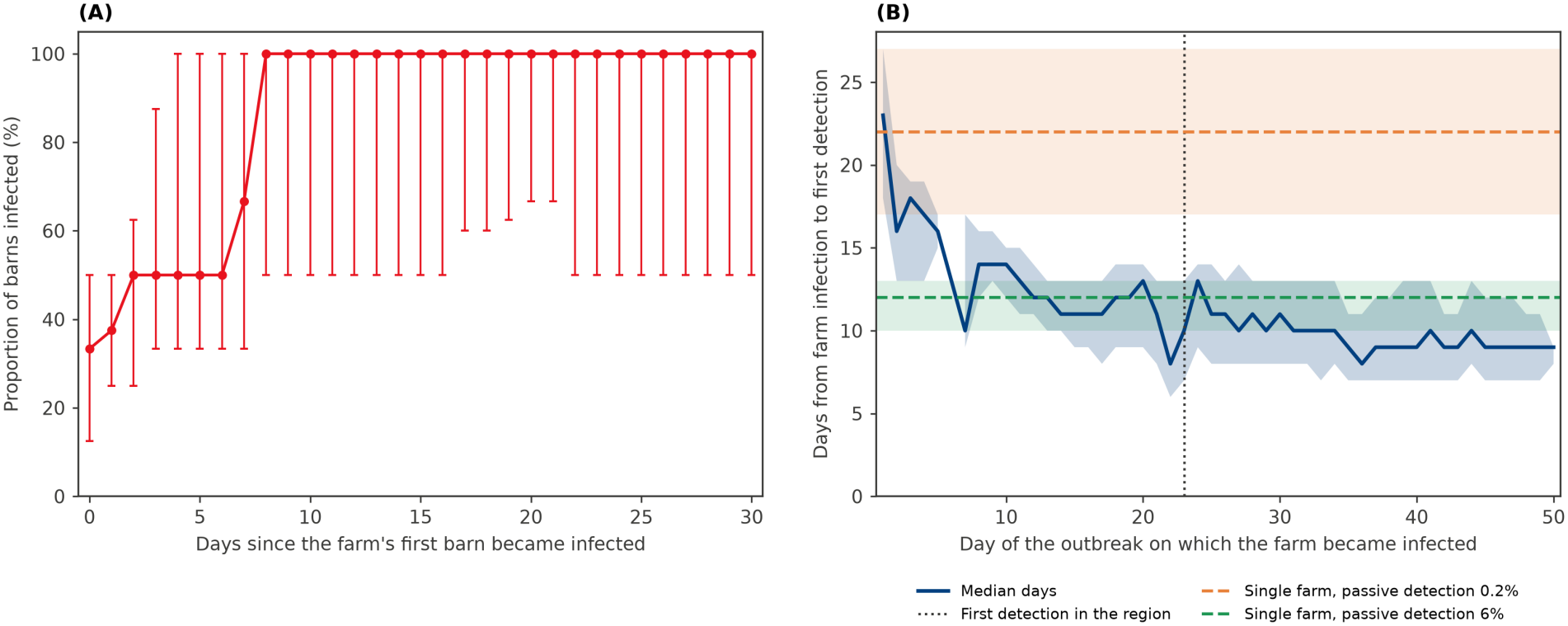
Between-barn spread and detection timing in the Central Plains region. (A) Proportion of a farm’s barns infected by days since its first barn became infected, for farms with more than one barn (median and IQR). (B) Days from farm infection to first detection by day of the outbreak on which the farm became infected (median and IQR).

**Figure 17:**
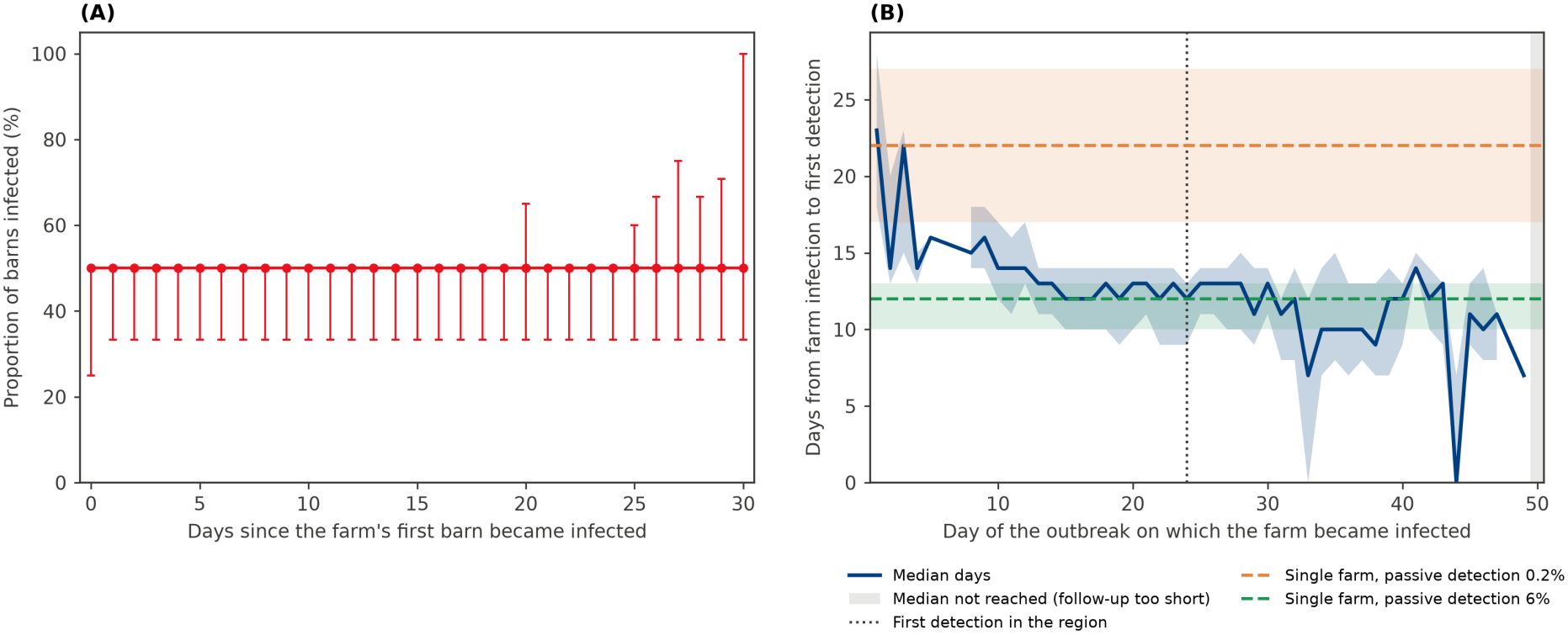
Between-barn spread and detection timing in the Great Lakes region. (A) Proportion of a farm’s barns infected by days since its first barn became infected, for farms with more than one barn (median and IQR). (B) Days from farm infection to first detection by day of the outbreak on which the farm became infected (median and IQR)

**Figure 18:**
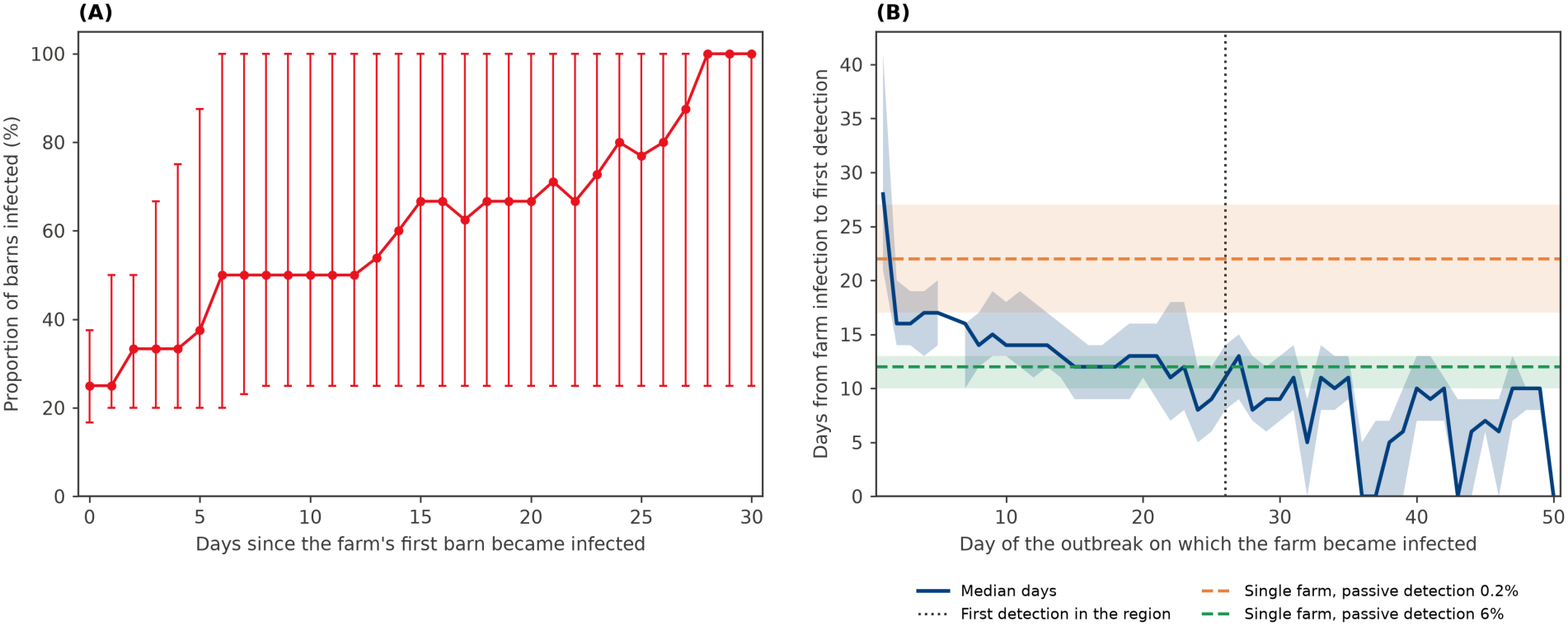
Between-barn spread and detection timing in the West South region. (A) Proportion of a farm’s barns infected by days since its first barn became infected, for farms with more than one barn (median and IQR). (B) Days from farm infection to first detection by day of the outbreak on which the farm became infected (median and IQR)

**Figure 19:**
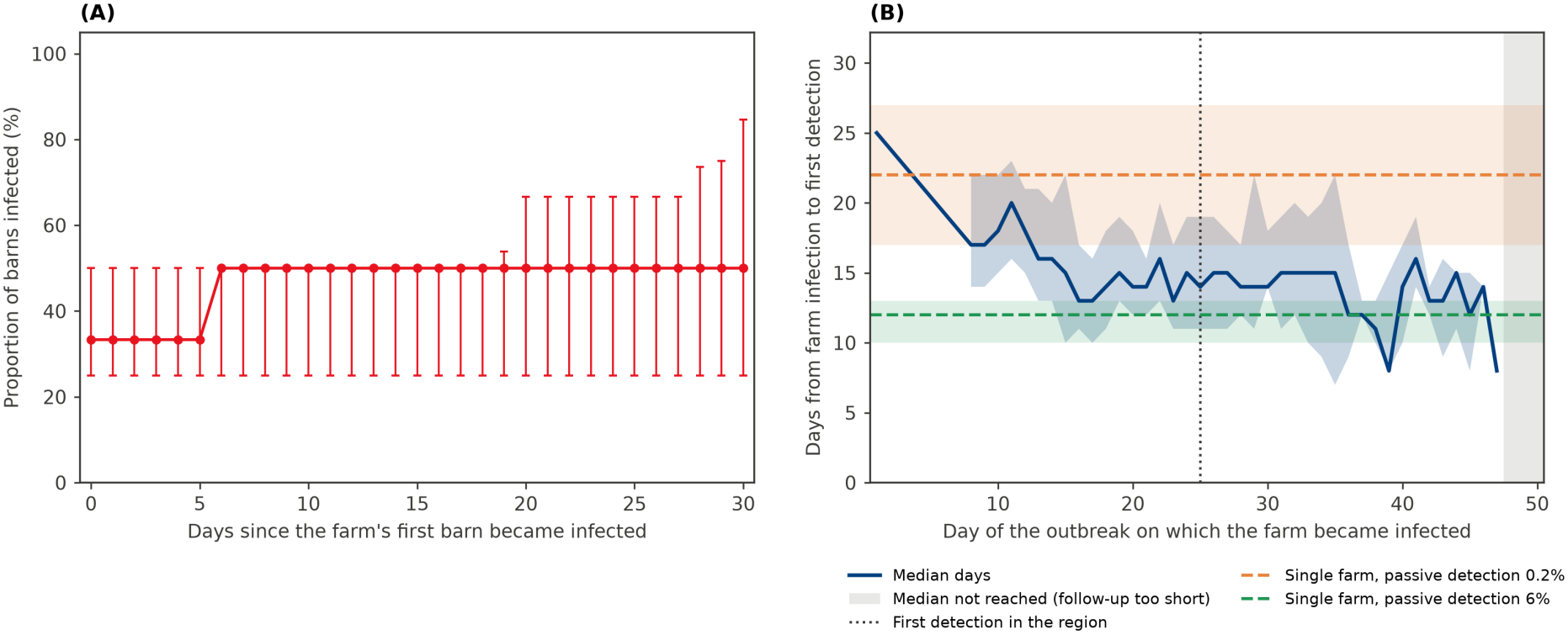
Between-barn spread and detection timing in the South East region. (A) Proportion of a farm’s barns infected by days since its first barn became infected, for farms with more than one barn (median and IQR). (B) Days from farm infection to first detection by day of the outbreak on which the farm became infected (median and IQR)

### 4.3. Central Plains between-farm transmission dynamics

**Figure 20:**
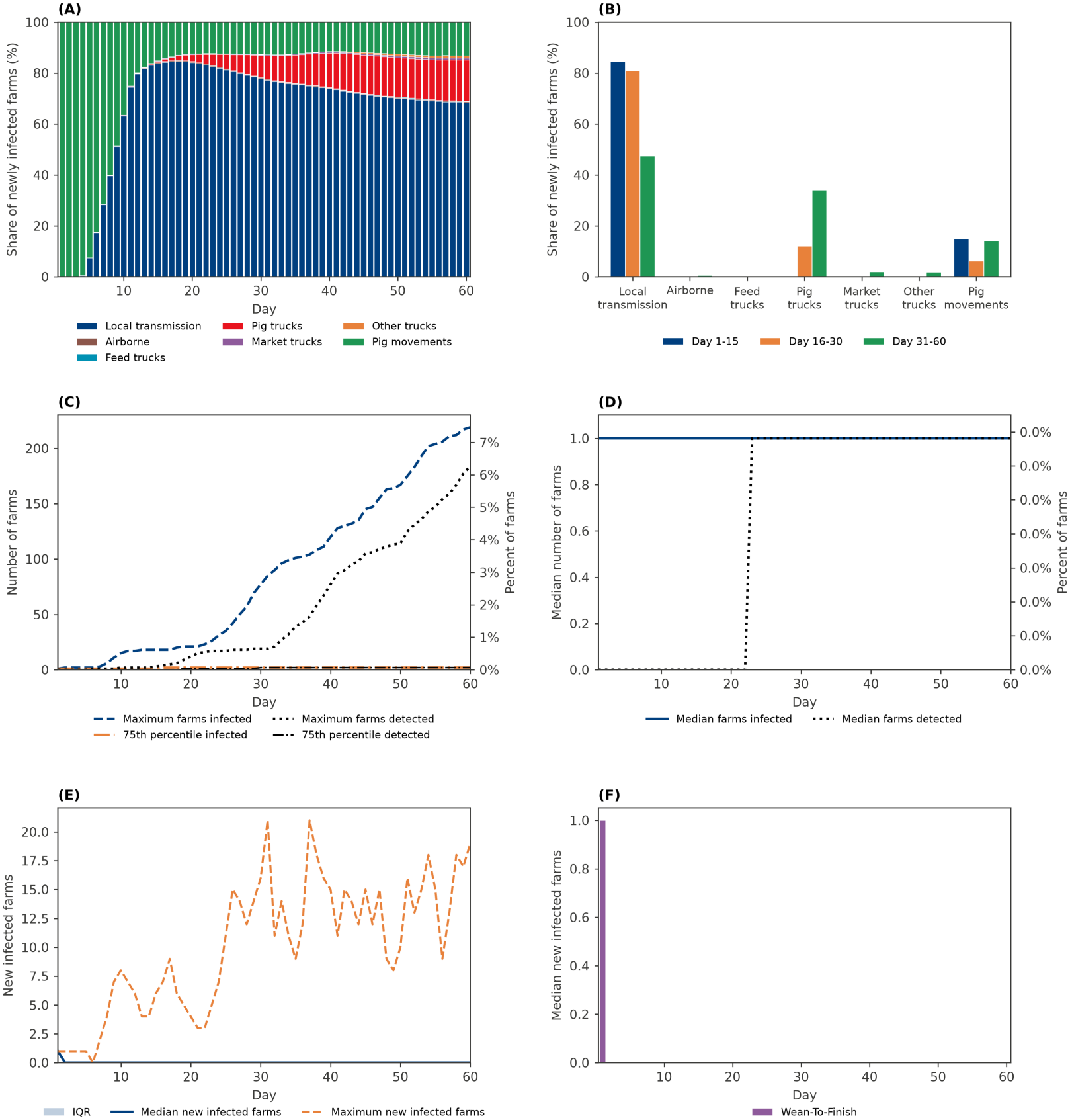
Between-farm transmission in the Central Plains, simulated with the between-farm parameters calibrated for this region. (A) The average contribution of seven transmission routes to between-farm ASFV spread over 60 days of outbreaks. The y-axis represents the proportion of newly infected farms attributed to each route (B) Average contribution of each route in days 1–15, 16–30, and 31–60. (C) Cumulative number of infected and detected farms, showing the 75th percentile and maximum epidemic trajectories across simulations. (D) Median cumulative number of infected and detected farms over time. (E) Daily incidence of newly infected farms, showing the median, interquartile range (IQR), and maximum across simulations. (F) Median daily incidence stratified by production type.

### 4.4. Great Lakes between-farm transmission dynamics

**Figure 21:**
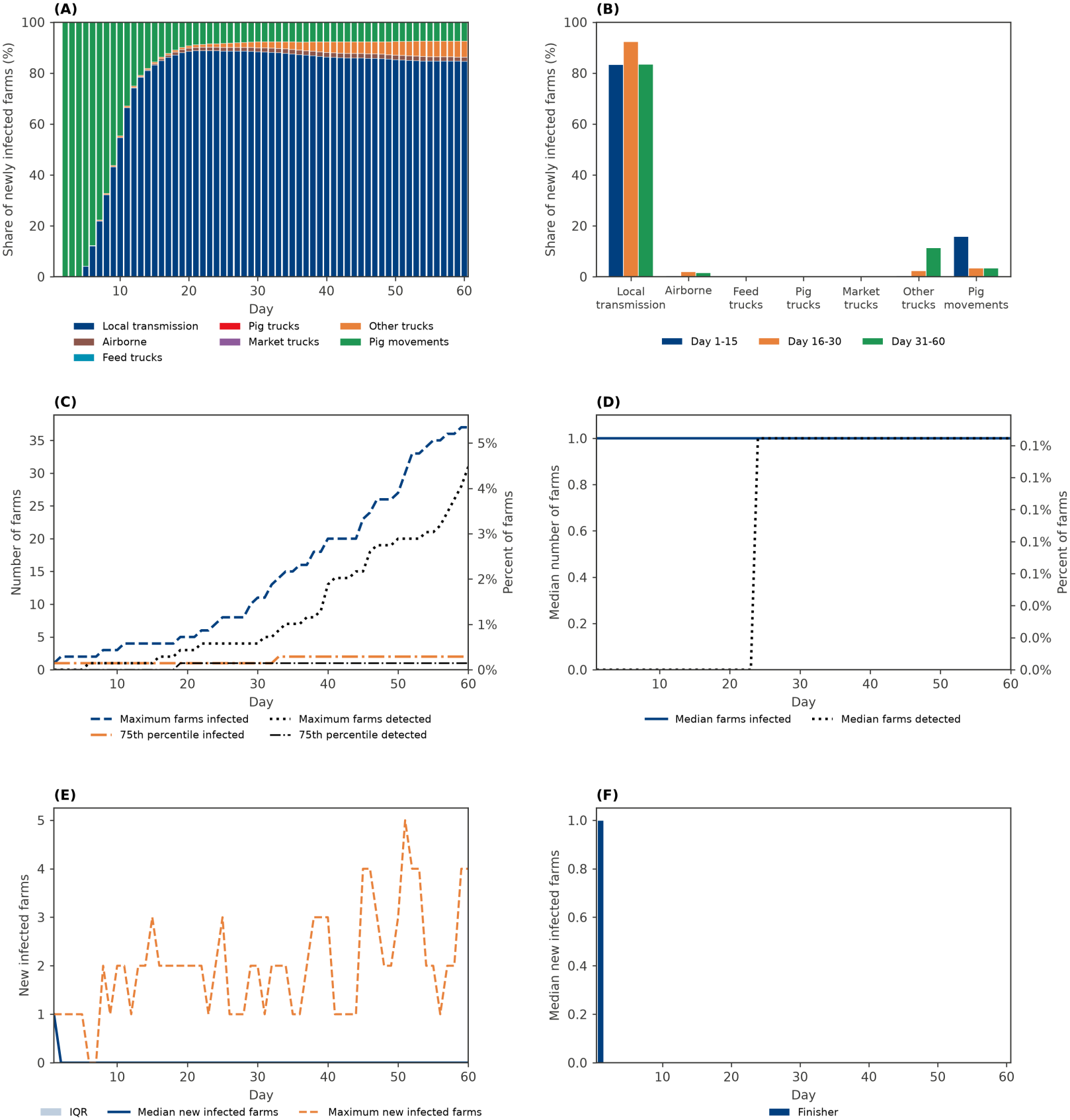
Between-farm transmission in the Great Lakes, simulated with the between-farm parameters calibrated for the East Coast. (A) The average contribution of seven transmission routes to between-farm ASFV spread over 60 days of outbreaks. The y-axis represents the proportion of newly infected farms attributed to each route (B) Average contribution of each route in days 1–15, 16–30, and 31–60. (C) Cumulative number of infected and detected farms, showing the 75th percentile and maximum epidemic trajectories across simulations. (D) Median cumulative number of infected and detected farms over time. (E) Daily incidence of newly infected farms, showing the median, interquartile range (IQR), and maximum across simulations. (F) Median daily incidence stratified by production type.

### 4.5. West South between-farm transmission dynamics

**Figure 22:**
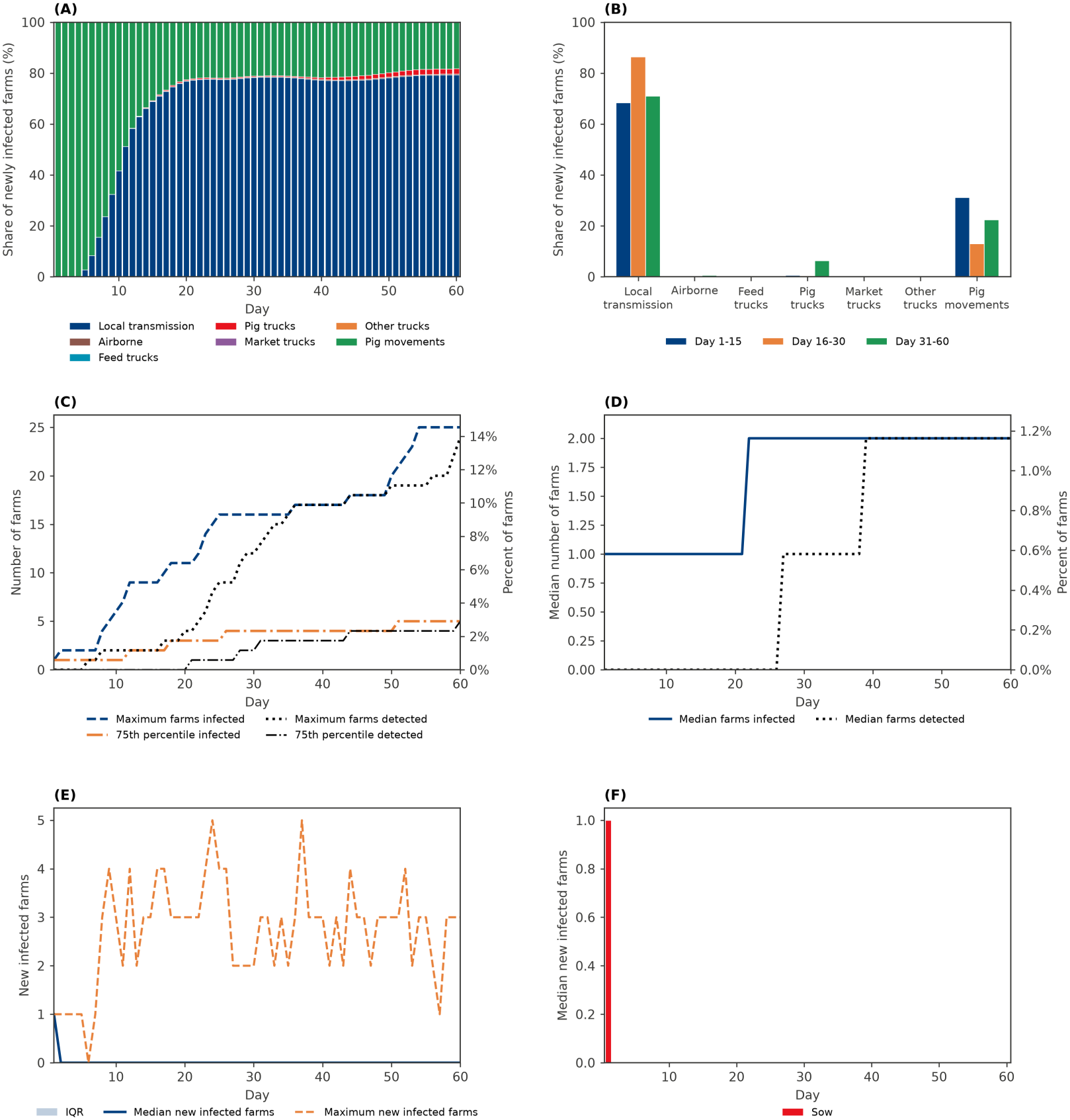
Between-farm transmission in the West South, simulated with the between-farm parameters calibrated for the East Coast. (A) The average contribution of seven transmission routes to between-farm ASFV spread over 60 days of outbreaks. The y-axis represents the proportion of newly infected farms attributed to each route (B) Average contribution of each route in days 1–15, 16–30, and 31–60. (C) Cumulative number of infected and detected farms, showing the 75th percentile and maximum epidemic trajectories across simulations. (D) Median cumulative number of infected and detected farms over time. (E) Daily incidence of newly infected farms, showing the median, interquartile range (IQR), and maximum across simulations. (F) Median daily incidence stratified by production type.

### 4.6. South East between-farm transmission dynamics

**Figure 23:**
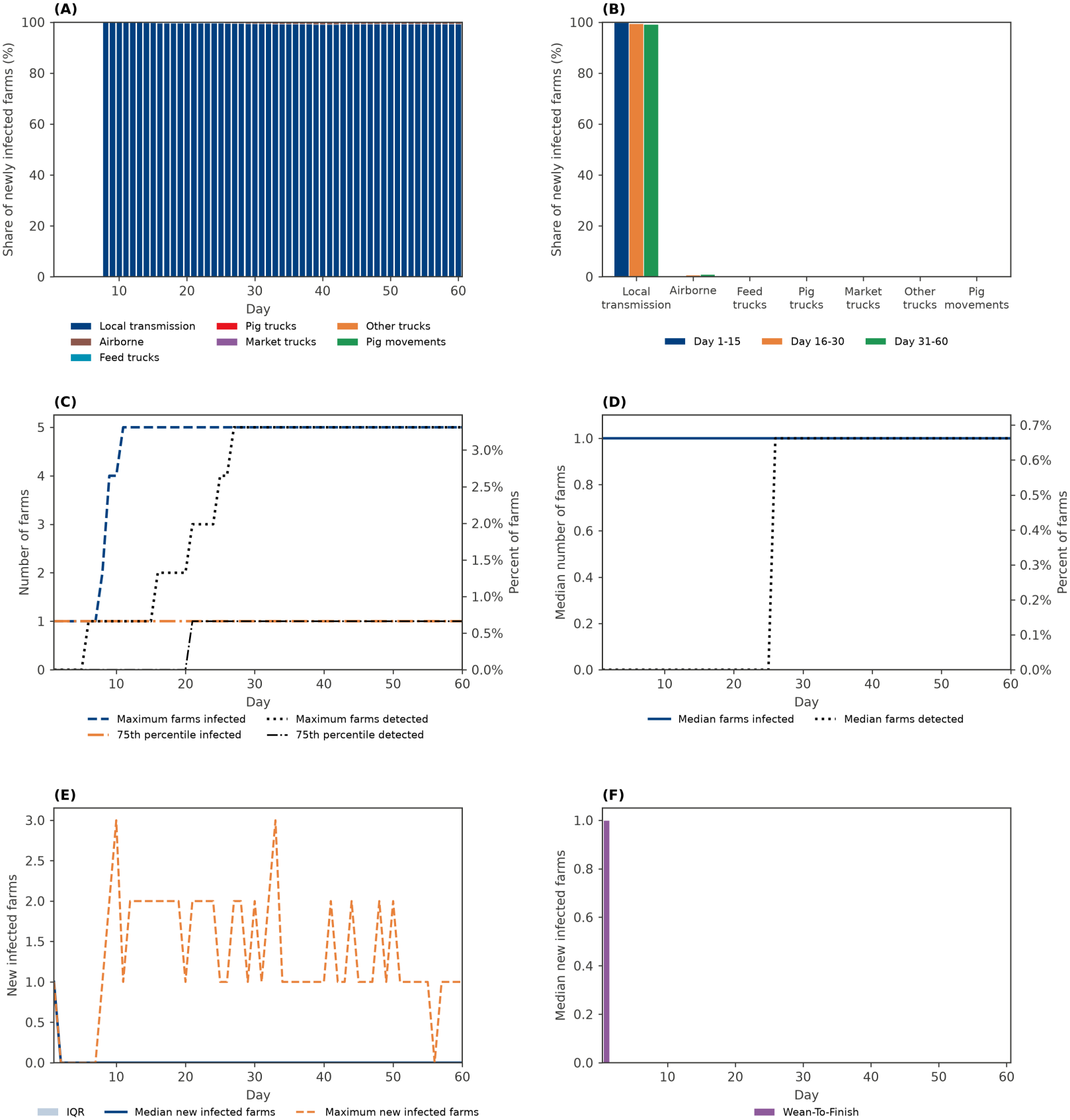
Between-farm transmission in the South East, simulated with the between-farm parameters calibrated for the East Coast. (A) The average contribution of seven transmission routes to between-farm ASFV spread over 60 days of outbreaks. The y-axis represents the proportion of newly infected farms attributed to each route (B) Average contribution of each route in days 1–15, 16–30, and 31–60. (C) Cumulative number of infected and detected farms, showing the 75th percentile and maximum epidemic trajectories across simulations. (D) Median cumulative number of infected and detected farms over time. (E) Daily incidence of newly infected farms, showing the median, interquartile range (IQR), and maximum across simulations. (F) Median daily incidence stratified by production type.

**Figure 24:**
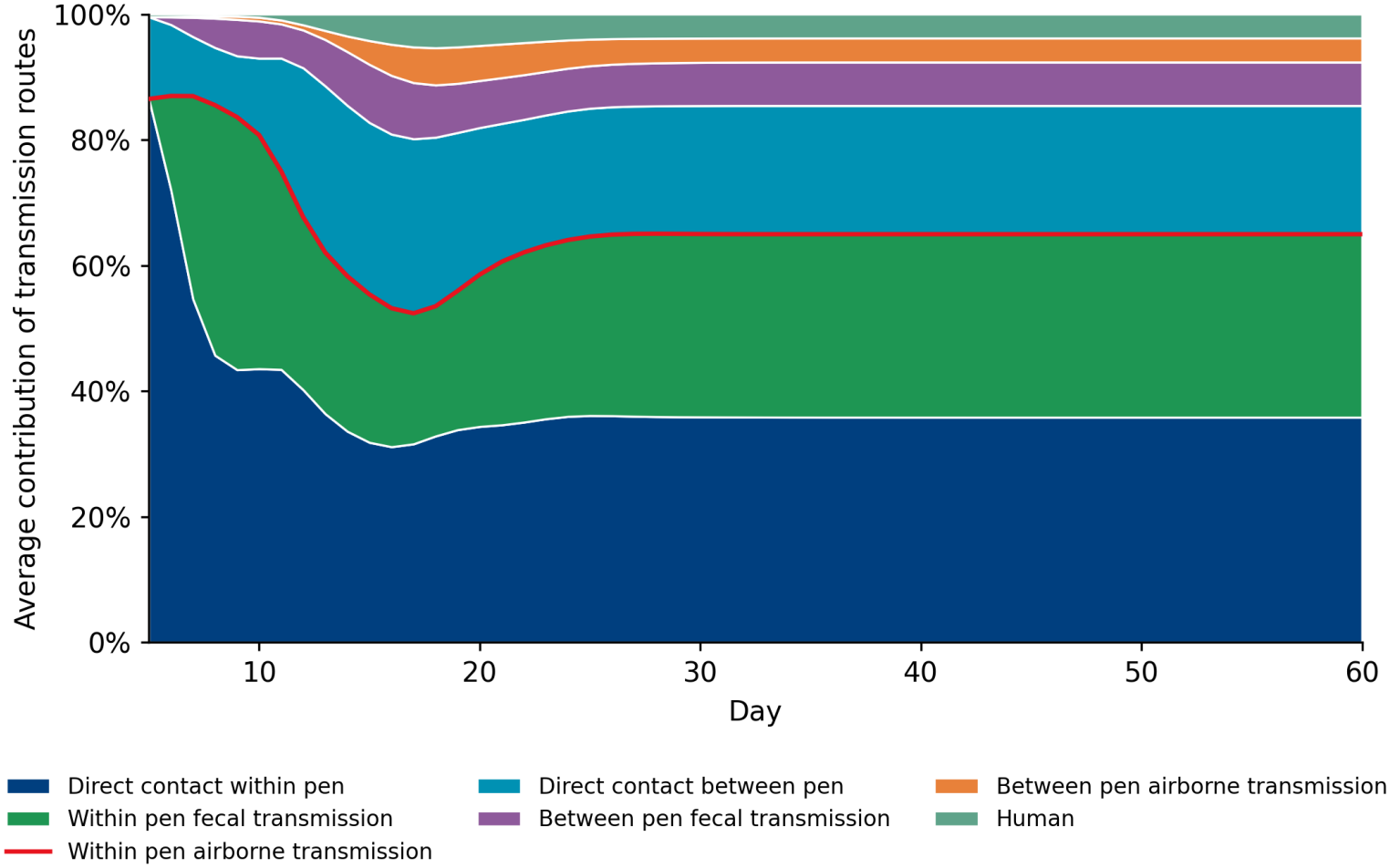
Average daily contribution of within-room transmission pathways to ASFV spread during the first 60 days following disease introduction, simulated within a representative room comprising 40 pens using the accepted within-farm parameter ensemble. Contributions are expressed as the percentage of all new Susceptible to Exposed Undetected transitions attributable to each transmission route.

**Figure 25:**
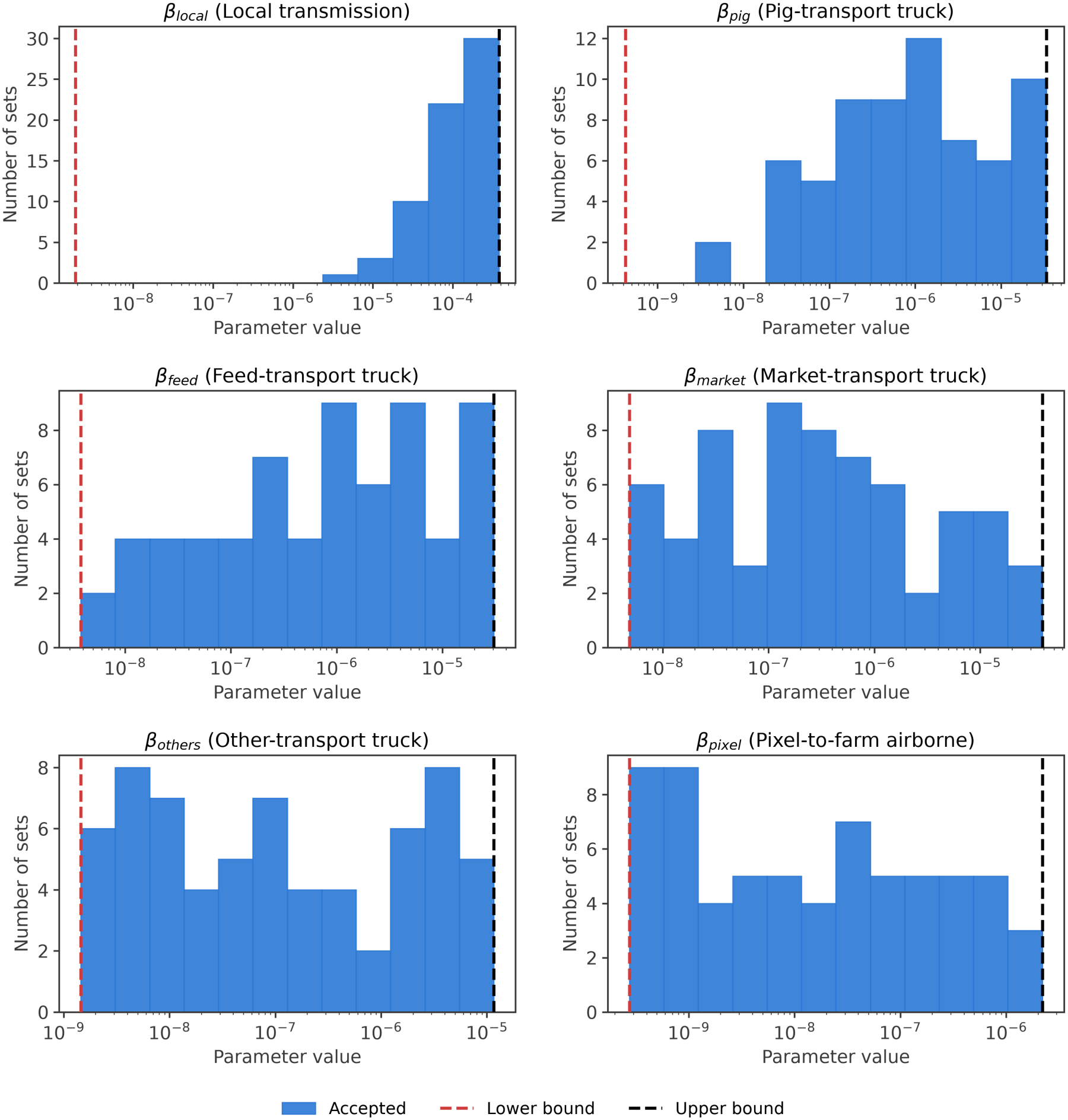
Posterior distributions of the calibrated between-farm transmission parameters for the Central Plains region

## Supplementary tables

**Table 1:**
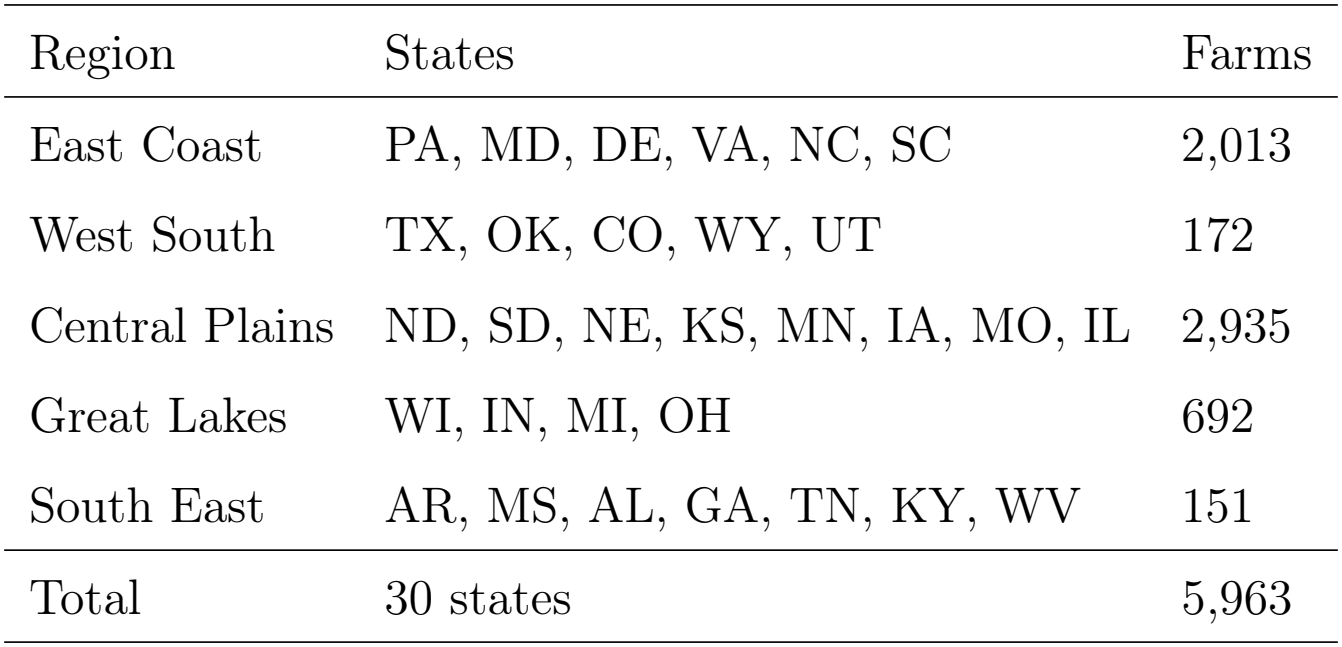
Number of farms included in each U.S. production region. Only states with at least one farm in the study are listed.

**Table 2:** Farms, companies, and movement records available for each region. Some companies operate in more than one region, so the regional company counts add up to more than the 61 companies in the study.

|  |  |  | Pig movements |  | Truck movements |  |
| Region | Farms | Companies | Companies | Records | Companies | Records |
|---|---|---|---|---|---|---|
| East Coast | 2,013 | 22 | 10 | 126,132 | 2 | 36,522,516 |
| Central Plains | 2,935 | 28 | 7 | 75,168 | 3 | 11,989,150 |
| Great Lakes | 692 | 18 | 5 | 7,067 | 2 | 151,793 |
| West South | 172 | 6 | 4 | 26,046 | 3 | 548,171 |
| South East | 151 | 5 | 2 | 2,202 | 0 | 0 |

**Table 3:**
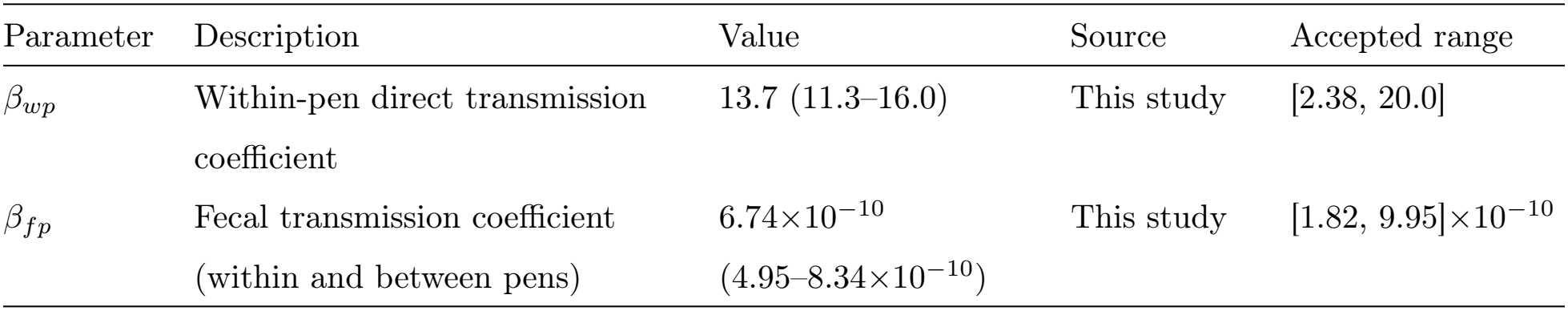
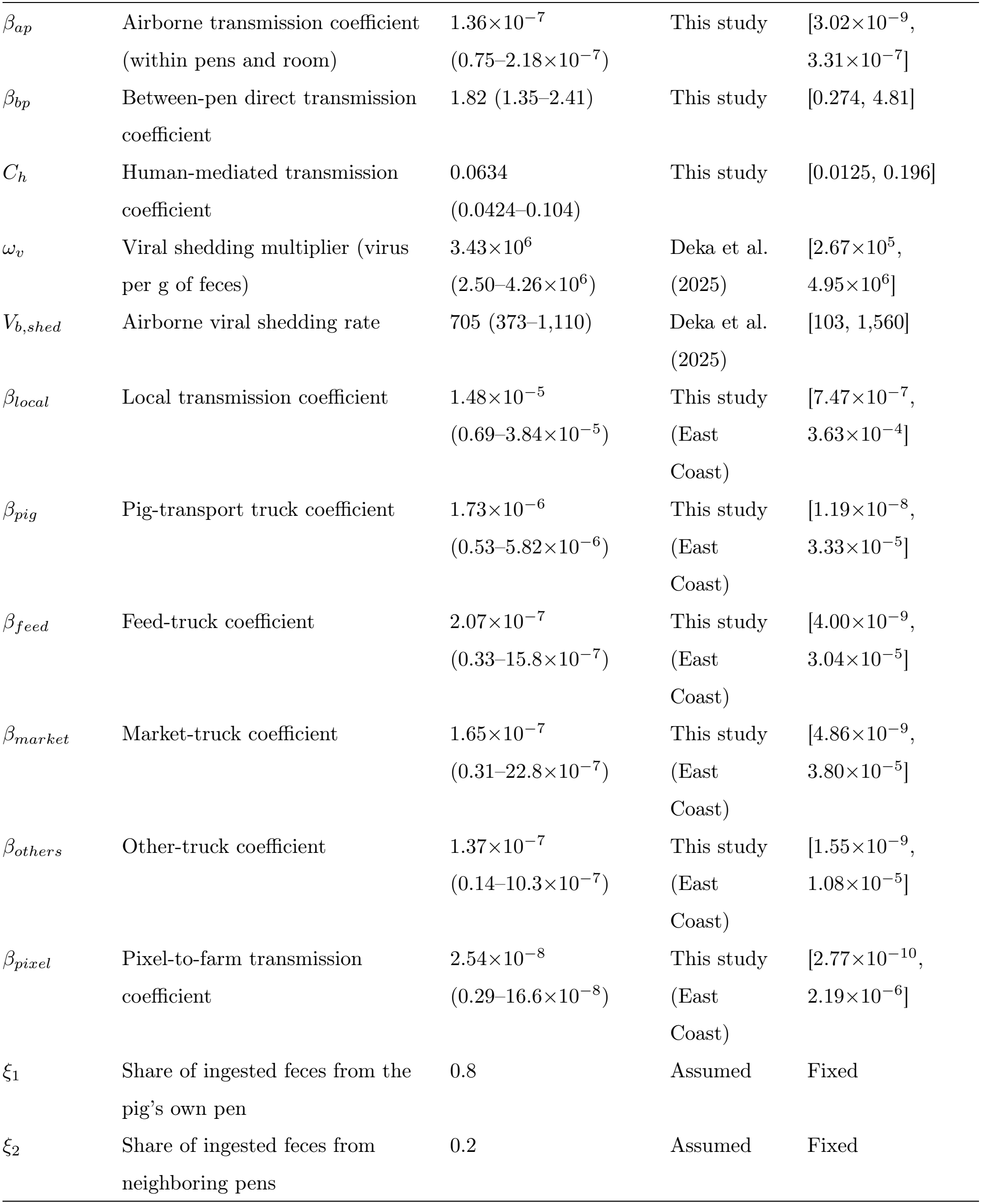
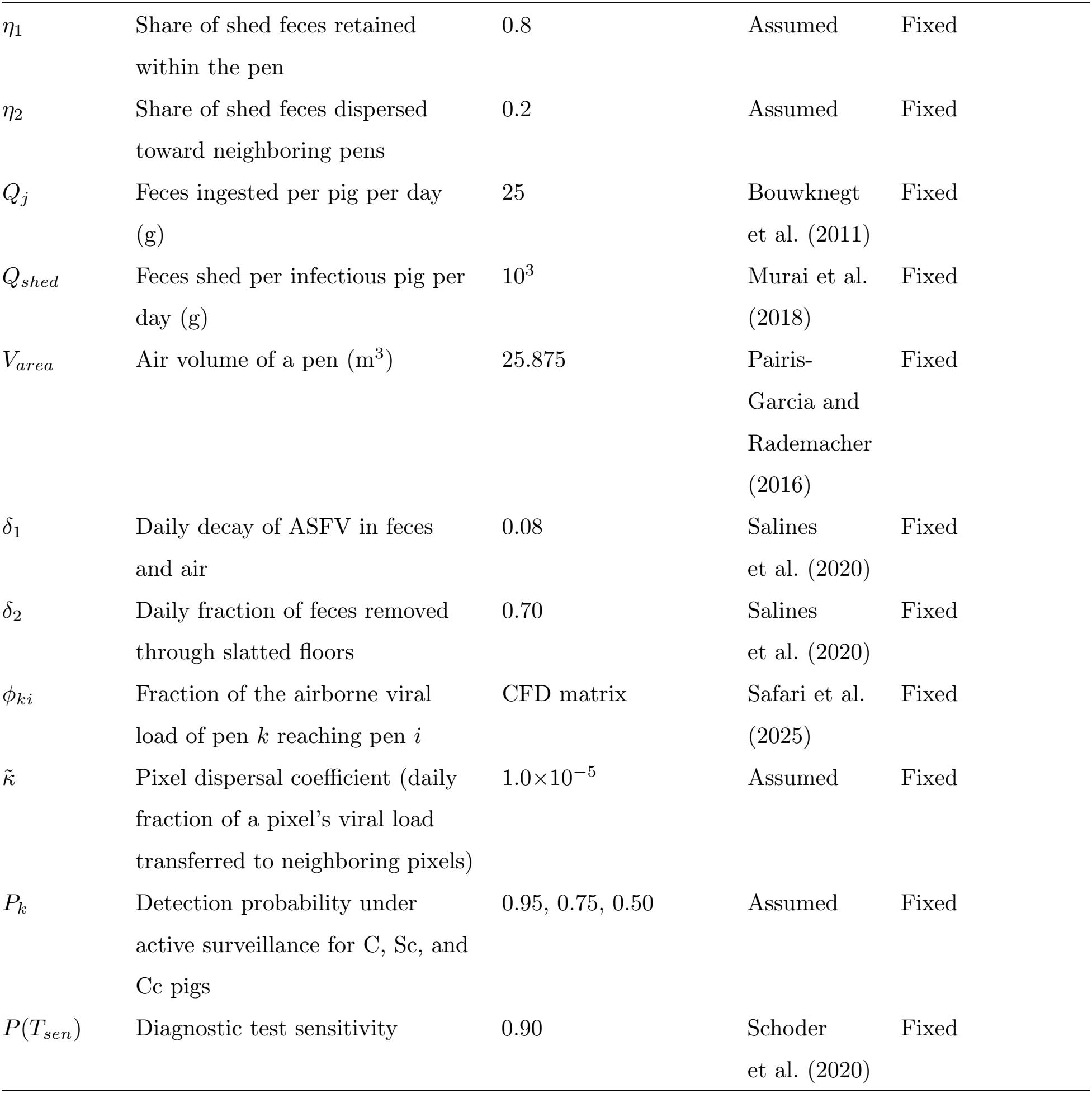
Model parameters used in the within-farm and between-farm ASFV transmission model.

| Parameter | Description | Value | Source | Accepted range |
|---|---|---|---|---|
| *β<sub>wp</sub>* | Within-pen direct transmission coefficient | 13.7 (11.3–16.0) | This study | [2.38, 20.0] |
| *β<sub>fp</sub>* | Fecal transmission coefficient (within and between pens) | 6.74×10<sup>−10</sup> (4.95–8.34×10<sup>−10</sup>) | This study | [1.82, 9.95]×10<sup>−10</sup> |
| *β<sub>ap</sub>* | Airborne transmission coefficient (within pens and room) | 1.36×10<sup>−7</sup> (0.75–2.18×10<sup>−7</sup>) | This study | [3.02×10<sup>−9</sup>, 3.31×10<sup>−7</sup>] |
| *β<sub>bp</sub>* | Between-pen direct transmission coefficient | 1.82 (1.35–2.41) | This study | [0.274, 4.81] |
| *C<sub>h</sub>* | Human-mediated transmission coefficient | 0.0634 (0.0424–0.104) | This study | [0.0125, 0.196] |
| *ω<sub>v</sub>* | Viral shedding multiplier (virus per g of feces) | 3.43×10<sup>6</sup> (2.50–4.26×10<sup>6</sup>) | Deka et al. (2025) | [2.67×10<sup>5</sup>, 4.95×10<sup>6</sup>] |
| *V<sub>b,shed</sub>* | Airborne viral shedding rate | 705 (373–1,110) | Deka et al. (2025) | [103, 1,560] |
| *β<sub>local</sub>* | Local transmission coefficient | 1.48×10<sup>−5</sup> (0.69–3.84×10<sup>−5</sup>) | This study (East Coast) | [7.47×10<sup>−7</sup>, 3.63×10<sup>−4</sup>] |
| *β<sub>pig</sub>* | Pig-transport truck coefficient | 1.73×10<sup>−6</sup> (0.53–5.82×10<sup>−6</sup>) | This study (East Coast) | [1.19×10<sup>−8</sup>, 3.33×10<sup>−5</sup>] |
| *β<sub>feed</sub>* | Feed-truck coefficient | 2.07×10<sup>−7</sup> (0.33–15.8×10<sup>−7</sup>) | This study (East Coast) | [4.00×10<sup>−9</sup>, 3.04×10<sup>−5</sup>] |
| *β<sub>market</sub>* | Market-truck coefficient | 1.65×10<sup>−7</sup> (0.31–22.8×10<sup>−7</sup>) | This study (East Coast) | [4.86×10<sup>−9</sup>, 3.80×10<sup>−5</sup>] |
| *β<sub>others</sub>* | Other-truck coefficient | 1.37×10<sup>−7</sup> (0.14–10.3×10<sup>−7</sup>) | This study (East Coast) | [1.55×10<sup>−9</sup>, 1.08×10<sup>−5</sup>] |
| *β<sub>pixel</sub>* | Pixel-to-farm transmission coefficient | 2.54×10<sup>−8</sup> (0.29–16.6×10<sup>−8</sup>) | This study (East Coast) | [2.77×10<sup>−10</sup>, 2.19×10<sup>−6</sup>] |
| *ξ*<sub>1</sub> | Share of ingested feces from the pig’s own pen | 0.8 | Assumed | Fixed |
| *ξ*<sub>2</sub> | Share of ingested feces from neighboring pens | 0.2 | Assumed | Fixed |
| *η*<sub>1</sub> | Share of shed feces retained within the pen | 0.8 | Assumed | Fixed |
| *η*<sub>2</sub> | Share of shed feces dispersed toward neighboring pens | 0.2 | Assumed | Fixed |
| *Q<sub>j</sub>* | Feces ingested per pig per day (g) | 25 | Bouwknegt et al. (2011) | Fixed |
| *Q<sub>shed</sub>* | Feces shed per infectious pig per day (g) | 10<sup>3</sup> | Murai et al. (2018) | Fixed |
| *V<sub>area</sub>* | Air volume of a pen (m<sup>3</sup>) | 25.875 | Pairis-Garcia and Rademacher (2016) | Fixed |
| *δ*<sub>1</sub> | Daily decay of ASFV in feces and air | 0.08 | Salines et al. (2020) | Fixed |
| *δ*<sub>2</sub> | Daily fraction of feces removed through slatted floors | 0.70 | Salines et al. (2020) | Fixed |
| *ϕ<sub>ki</sub>* | Fraction of the airborne viral load of pen *k* reaching pen *i* | CFD matrix | Safari et al. (2025) | Fixed |
| *κ̃* | Pixel dispersal coefficient (daily fraction of a pixel’s viral load transferred to neighboring pixels) | 1.0×10<sup>−5</sup> | Assumed | Fixed |
| *P<sub>k</sub>* | Detection probability under active surveillance for C, Sc, and Cc pigs | 0.95, 0.75, 0.50 | Assumed | Fixed |
| *P*(*T<sub>sen</sub>*) | Diagnostic test sensitivity | 0.90 | Schoder et al. (2020) | Fixed |

**Table 4:** Daily mortality, latency, and stage-transition probabilities by pig health status.

| **Health Status** | **Transition** | **Distribution / Value** |
|---|---|---|
| Susceptible | Background mortality | PERT(0, 0.06, 0.12),<br>via 1 − (1 − *p*)<sup>1/*T*</sup>, *T* = 175 |
|  | → Exposed Undetected | Probability of infection |
| Exposed Undetected | → Exposed Detected (*ξ*) | [1, 2] days |
|  | → Deceased | Susceptible mortality rate |
| Exposed Detected | Latency | [4, 5] days |
|  | → Subclinical (*θ*<sub>3</sub>) | 15% |
|  | → Clinical (*θ*<sub>1</sub>) | 80% |
|  | → Carrier(*θ*<sub>2</sub>) | 5% |
|  | → Deceased | Susceptible mortality rate |
| Subclinical | → Clinical (*κ*<sub>2</sub>) | 𝒰(0, 0.1) |
|  | → Deceased | PERT(1/5, 1/21, 1/45) |
| Clinical | → Subclinical (*κ*<sub>1</sub>) | 𝒰(0, 0.01) |
|  | → Deceased | PERT(1/3, 1/7, 1/14) |
| Carrier | → Clinical (*κ*<sub>4</sub>) | 𝒰(0, 0.01) |
|  | → Subclinical (*κ*<sub>3</sub>) | 𝒰(0, 0.01) |
|  | → Deceased | Susceptible mortality rate |
| Detected | → Deceased | PERT(1/3, 1/7, 1/14) |

**Table 5:**
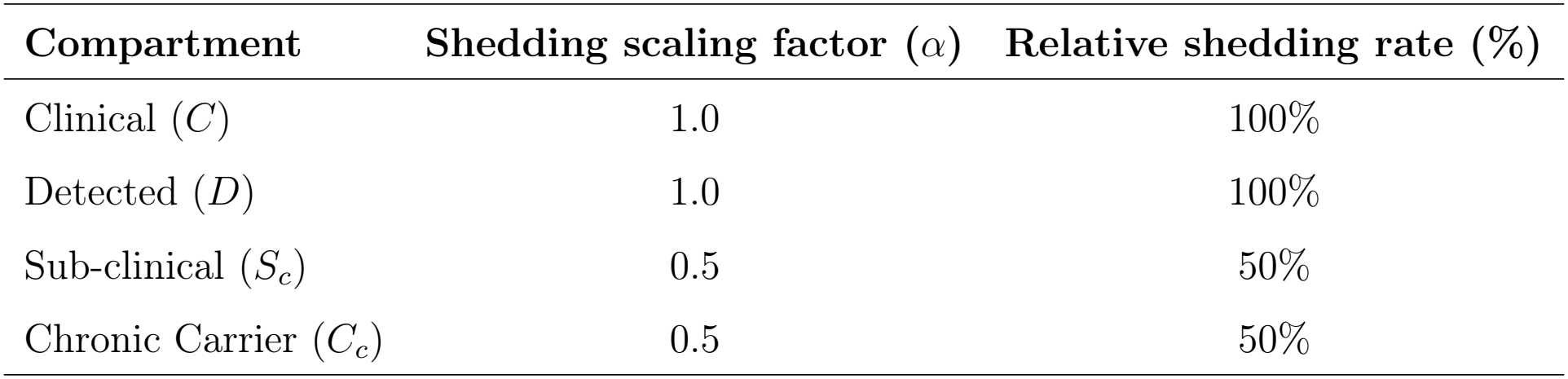
Relative viral shedding rates (*α*) assumed for each infectious compartment.

**Table 6:** Reduction in local transmission risk due to strict biosecurity on sow/breeding operations relative to growing operations, by company/ownership relationship between source and destination farms.

| **Company relationship** | **Grow** | **Sow** | **Reduction** |
|---|---|---|---|
| Same company and ownership | 1.00 | 0.67 | 33% |
| Same company only | 0.67 | 0.33 | 50% |
| None | 0.33 | 0.00 | 100% |

**Table 7:** Prior distributions of the calibrated parameters.

| Parameter | Description | Model | Prior |
|---|---|---|---|
| *Within-farm transmission model* |  |  |  |
| *β<sub>wp</sub>* | Within-pen direct transmission coefficient | Within-farm | 𝒰(1.92, 20) |
| *β<sub>fp</sub>* | Fecal transmission coefficient (within and between pens) | Within-farm | 𝒰(1.11×10<sup>−12</sup>, 1.00×10<sup>−9</sup>) |
| *β<sub>ap</sub>* | Airborne transmission coefficient (within pens and room) | Within-farm | 𝒰(1.67×10<sup>−10</sup>, 3.33×10<sup>−7</sup>) |
| *β<sub>bp</sub>* | Between-pen direct transmission coefficient | Within-farm | 𝒰(0.06, 6.45) |
| *C<sub>h</sub>* | Human-mediated transmission coefficient | Within-farm | 𝒰(0.01, 0.2) |
| *Between-farm transmission model* |  |  |  |
| *β<sub>local</sub>* | Between-farm local transmission coefficient | Between-farm | log 𝒰(1.90×10<sup>−9</sup>, 3.80×10<sup>−4</sup>) |
| *β<sub>pig</sub>* | Pig-transport truck transmission coefficient | Between-farm | log 𝒰(4.22×10<sup>−10</sup>, 3.37×10<sup>−5</sup>) |
| *β<sub>feed</sub>* | Feed-truck transmission coefficient | Between-farm | log 𝒰(3.82×10<sup>−9</sup>, 3.05×10<sup>−5</sup>) |
| *β<sub>market</sub>* | Market-truck transmission coefficient | Between-farm | log 𝒰(4.84×10<sup>−9</sup>, 3.87×10<sup>−5</sup>) |
| *β<sub>others</sub>* | Other-truck transmission coefficient | Between-farm | log 𝒰(1.45×10<sup>−9</sup>, 1.16×10<sup>−5</sup>) |
| *β<sub>pixel</sub>* | Pixel-to-farm transmission coefficient | Between-farm | log 𝒰(2.75×10<sup>−10</sup>, 2.20×10<sup>−6</sup>) |

**Table 8:** Average contribution (%) of within-barn transmission routes over 60 days of outbreaks by region.

| Route | East Coast | Central Plains | Great Lakes | West South | South East |
|---|---|---|---|---|---|
| Direct contact within pens | 43.02 | 42.08 | 38.73 | 26.07 | 29.92 |
| Direct contact between pens | 24.21 | 25.81 | 28.49 | 36.81 | 35.53 |
| Fecal within pens | 20.57 | 18.03 | 16.38 | 13.14 | 12.30 |
| Fecal between pens | 6.58 | 7.42 | 7.48 | 5.75 | 6.92 |
| Human-mediated | 3.93 | 4.27 | 5.63 | 10.13 | 8.79 |
| Airborne between pens | 1.66 | 2.32 | 3.22 | 8.05 | 6.46 |
| Airborne within pens | 0.03 | 0.07 | 0.07 | 0.05 | 0.07 |

**Table 9:** Spread between barns within infected farms by region. *All barns infected (%)*: share of infected farms with more than one barn in which all barns became infected by day 60. *Days to all barns*: days from the infection of the first barn until all barns of the farm were infected, among those farms (median, IQR across simulations). Detection results are given in Table 13.

| Region | Farms | All barns infected (%) | Days to all barns |
|---|---|---|---|
| East Coast | 2,013 | 53.3 | 6 (2–9) |
| Central Plains | 2,935 | 67.0 | 6 (2–9) |
| Great Lakes | 692 | 45.3 | 12 (4–38) |
| West South | 172 | 68.0 | 8 (3–20) |
| South East | 151 | 42.9 | 20 (7–40) |

**Table 10:** Average contribution (%) of within-barn transmission routes over 60 days in the unified within- and between-farm transmission model, East Coast region, and their ranking.

| Route | Contribution (%) | Ranking |
|---|---|---|
| Direct contact within pens | 43.02 | 1 |
| Direct contact between pens | 24.21 | 2 |
| Fecal within pens | 20.57 | 3 |
| Fecal between pens | 6.58 | 4 |
| Human-mediated | 3.93 | 5 |
| Airborne between pens | 1.66 | 6 |
| Airborne within pens | 0.03 | 7 |

**Table 11:** Average contribution (%) of within-barn transmission routes over 60 days in the calibrated within-farm transmission model, and their ranking.

| Route | Contribution (%) | Ranking |
|---|---|---|
| Direct contact within pens | 37.96 | 1 |
| Fecal within pens | 27.94 | 2 |
| Direct contact between pens | 20.34 | 3 |
| Fecal between pens | 6.71 | 4 |
| Human-mediated | 3.52 | 5 |
| Airborne between pens | 3.51 | 6 |
| Airborne within pens | <0.01 | 7 |

**Table 12:**
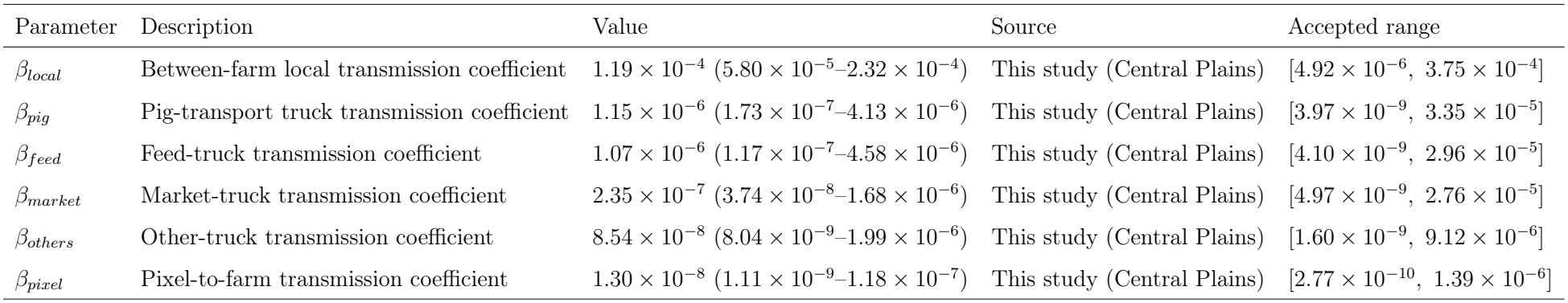
Calibrated between-farm transmission coefficients for the Central Plains region. Values are the median (IQR) and range (minimum–maximum) of the 66 accepted particles out of 2,520 (acceptance rate 2.6%), sampled from the same log-uniform priors as for the East Coast (Table 7).

| Parameter | Description | Value | Source | Accepted range |
|---|---|---|---|---|
| *β<sub>local</sub>* | Between-farm local transmission coefficient | 1.19 × 10<sup>−4</sup> (5.80 × 10<sup>−5</sup>–2.32 × 10<sup>−4</sup>) | This study (Central Plains) | [4.92 × 10<sup>−6</sup>, 3.75 × 10<sup>−4</sup>] |
| *β<sub>pig</sub>* | Pig-transport truck transmission coefficient | 1.15 × 10<sup>−6</sup> (1.73 × 10<sup>−7</sup>–4.13 × 10<sup>−6</sup>) | This study (Central Plains) | [3.97 × 10<sup>−9</sup>, 3.35 × 10<sup>−5</sup>] |
| *β<sub>feed</sub>* | Feed-truck transmission coefficient | 1.07 × 10<sup>−6</sup> (1.17 × 10<sup>−7</sup>–4.58 × 10<sup>−6</sup>) | This study (Central Plains) | [4.10 × 10<sup>−9</sup>, 2.96 × 10<sup>−5</sup>] |
| *β<sub>market</sub>* | Market-truck transmission coefficient | 2.35 × 10<sup>−7</sup> (3.74 × 10<sup>−8</sup>–1.68 × 10<sup>−6</sup>) | This study (Central Plains) | [4.97 × 10<sup>−9</sup>, 2.76 × 10<sup>−5</sup>] |
| *β<sub>others</sub>* | Other-truck transmission coefficient | 8.54 × 10<sup>−8</sup> (8.04 × 10<sup>−9</sup>–1.99 × 10<sup>−6</sup>) | This study (Central Plains) | [1.60 × 10<sup>−9</sup>, 9.12 × 10<sup>−6</sup>] |
| *β<sub>pixel</sub>* | Pixel-to-farm transmission coefficient | 1.30 × 10<sup>−8</sup> (1.11 × 10<sup>−9</sup>–1.18 × 10<sup>−7</sup>) | This study (Central Plains) | [2.77 × 10<sup>−10</sup>, 1.39 × 10<sup>−6</sup>] |

**Table 13:** Detection by region (median, IQR across simulations). *Barn mortality at first detection (%)*: cumulative mortality from all causes in the barn where the first detection in the region occurred, on the day of that detection. *Delay, first infected farm*: days from the infection of the first infected farm (day 1) to its detection. *Delay after first detection*: days from infection to detection for farms infected after the first detection in the region and up to day 45; farms infected later were excluded because many could not be detected before the end of the 60-day simulation. For the other four regions combined, values were pooled with each region weighted equally.

| Region | Barn mortality at first detection (%) | Delay, first infected farm (days) | Delay after first detection (days) |
|---|---|---|---|
| East Coast | 2.0 (0.8–4.4) | 22 (18–26) | 11 (8–13) |
| Central Plains | 2.4 (1.1–4.5) | 22 (18–27) | 9 (7–13) |
| Great Lakes | 2.5 (1.3–5.0) | 23 (18–28) | 11 (8–13) |
| West South | 1.5 (0.8–2.8) | 27 (20–36) | 7 (0–11) |
| South East | 2.0 (1.0–3.9) | 24 (19–30) | 12 (9–14) |
| Other four regions combined | 2.0 (1.0–4.1) | 24 (19–29) | 10 (7–13) |

## References

Alarcón, L.V., Allepuz, A., Mateu, E., 2021. Biosecurity in pig farms: a review. Porcine Health Management 7, 5. doi:10.1186/s40813-020-00181-z.

Andraud, M., Hammami, P., H. Hayes, B., A. Galvis, J., Vergne, T., Machado, G., Rose, N., 2022. Modelling african swine fever virus spread in pigs using time-respective network data: Scientific support for decision makers. Transboundary and emerging diseases 69, e2132–e2144.

Andraud, M., Rose, N., 2020. Modelling infectious viral diseases in swine populations: a state of the art. Porcine Health Management 6, 22.

Barongo, M.B., Bishop, R.P., Fèvre, E.M., Knobel, D.L., Ssematimba, A., 2016. A mathematical model that simulates control options for african swine fever virus (asfv). PloS one 11, e0158658.

Barongo, M.B., Ståhl, K., Bett, B., Bishop, R.P., Fevre, E.M., Aliro, T., Okoth, E., Masembe, C., Knobel, D., Ssematimba, A., 2015. Estimating the basic reproductive number (r0) for african swine fever virus (asfv) transmission between pig herds in uganda. PloS one 10, e0125842.

Bellini, S., Casadei, G., De Lorenzi, G., Tamba, M., 2021. A review of risk factors of african swine fever incursion in pig farming within the european union scenario. Pathogens 10, 84.

Bellini, S., Rutili, D., Guberti, V., 2016. Preventive measures aimed at minimizing the risk of african swine fever virus spread in pig farming systems. Acta Veterinaria Scandinavica 58, 82.

Bellini, S., Salvato, S., Bernardis, M., Chiari, M., Martinello, F., Galimberti, L., Maggiano, V., Feliziani, F., Farioli, M., Alborali, G.L., 2025. Epidemiological characteristics of the african swine fever genotype ii epidemic in domestic pigs in lombardy (northern italy) in 2023 and 2024. Viruses 17, 327.

Bellini, S., Scaburri, A., Tonni, M., Maggiano, V., Fusar Poli, S., Bernardis, M., Santucci, G., Alborali, G.L., 2026. African swine fever (asf): A study to identify risk factors associated with the introduction of the disease into pig farms. Pathogens 15, 569.

Blome, S., Franzke, K., Beer, M., 2020. African swine fever–a review of current knowledge. Virus research 287, 198099.

Boklund, A., Dhollander, S., Chesnoiu Vasile, T., Abrahantes, J., Bøtner, A., Gogin, A., Gonzalez Villeta, L., Gortázar, C., More, S.J., Papanikolaou, A., et al., 2020. Risk factors for african swine fever incursion in romanian domestic farms during 2019. Scientific reports 10, 10215.

Brown, V.R., Bevins, S.N., 2018. A review of african swine fever and the potential for introduction into the united states and the possibility of subsequent establishment in feral swine and native ticks. Frontiers in veterinary science 5, 11.

de Carvalho Ferreira, H., Backer, J., Weesendorp, E., Klinkenberg, D., Stegeman, J., Loeffen, W., 2013a. Transmission rate of african swine fever virus under experimental conditions. Veterinary microbiology 165, 296–304.

de Carvalho Ferreira, H., Weesendorp, E., Quak, S., Stegeman, J., Loeffen, W., 2013b. Quantification of airborne african swine fever virus after experimental infection. Veterinary Microbiology 165, 243–251.

Chenais, E., Depner, K., Guberti, V., Dietze, K., Viltrop, A., Ståhl, K., 2019. Epidemiological considerations on african swine fever in europe 2014–2018. Porcine health management 5, 6.

Costard, S., Mur, L., Lubroth, J., Sanchez-Vizcaino, J.M., Pfeiffer, D.U., 2013. Epidemiology of african swine fever virus. Virus research 173, 191–197.

Davies, K., Goatley, L.C., Guinat, C., Netherton, C.L., Gubbins, S., Dixon, L.K., Reis, A.L., 2017. Survival of african swine fever virus in excretions from pigs experimentally infected with the georgia 2007/1 isolate. Transboundary and emerging diseases 64, 425–431.

Dee, S., Otake, S., Deen, J., 2010. Use of a production region model to assess the efficacy of various air filtration systems for preventing airborne transmission of porcine reproductive and respiratory syndrome virus and *Mycoplasma hyopneumoniae*: results from a 2-year study. Virus Research 154, 177–184.

Deka, A., Galvis, J.A., Fleming, C., Safari, M., Yeh, C.A., Machado, G., 2025. Modeling the transmission dynamics of african swine fever virus within commercial swine barns: Quantifying the contribution of multiple transmission pathways. Epidemics, 100828.

Delsart, M., Pol, F., Dufour, B., Rose, N., Fablet, C., 2020. Pig farming in alternative systems: strengths and challenges in terms of animal welfare, biosecurity, animal health and pork safety. Agriculture 10, 261.

Dione, M., Masembe, C., Akol, J., Amia, W., Kungu, J., Lee, H.S., Wieland, B., 2018. The importance of on-farm biosecurity: Sero-prevalence and risk factors of bacterial and viral pathogens in smallholder pig systems in uganda. Acta tropica 187, 214–221.

Dixon, L.K., Stahl, K., Jori, F., Vial, L., Pfeiffer, D.U., 2020. African swine fever epidemiology and control. Annual review of animal biosciences 8, 221–246.

Elijah, C.G., Trujillo, J.D., Jones, C.K., Gaudreault, N.N., Stark, C.R., Cool, K.R., Paulk, C.B., Kwon, T., Woodworth, J.C., Morozov, I., et al., 2021. Evaluating the distribution of african swine fever virus within a feed mill environment following manufacture of inoculated feed. PLoS One 16, e0256138.

European Food Safety Authority (EFSA), Ståhl, K., Boklund, A.E., Podgórski, T., Vergne, T., Aminalragia-Giamini, R., Abrahantes, J.C., Papaleo, S., Mur, L., 2025. Epidemiological analysis of African swine fever in the European Union during 2024. EFSA Journal 23, e9436. doi:10.2903/j.efsa.2025.9436.

Ezanno, P., Picault, S., Bareille, S., Beaunée, G., Boender, G.J., Dankwa, E.A., Deslandes, F., Donnelly, C.A., Hagenaars, T.J., Hayes, S., et al., 2022. The african swine fever modelling challenge: Model comparison and lessons learnt. Epidemics 40, 100615.

Faverjon, C., Meyer, A., Howden, K., Long, K., Peters, L., Cameron, A., 2021. Risk-based early detection system of african swine fever using mortality thresholds. Transboundary and Emerging Diseases 68, 1151–1161.

Ferdousi, T., Moon, S.A., Self, A., Scoglio, C., 2019. Generation of swine movement network and analysis of efficient mitigation strategies for african swine fever virus. PloS one 14, e0225785.

Fleming, C., Mills, K., Cardenas, N.C., Galvis, J.A., Corzo, C., dos Santos Ebling, D., Machado, G., 2026. Enhancing us swine farm preparedness for infectious foreign animal diseases with rapid access to biosecurity information. Preventive Veterinary Medicine 248, 106765.

Galindo, I., Alonso, C., 2017. African swine fever virus: a review. Viruses 9, 103.

Gallardo, C., Soler, A., Nieto, R., Cano, C., Pelayo, V., Sánchez, M., Pridotkas, G., Fernandez-Pinero, J., Briones, V., Arias, M., 2017. Experimental infection of domestic pigs with african swine fever virus lithuania 2014 genotype ii field isolate. Transboundary and emerging diseases 64, 300–304.

Gallardo, M.C., Reoyo, A.d.l.T., Fernández-Pinero, J., Iglesias, I., Muñoz, M.J., Arias, M.L., 2015. African swine fever: a global view of the current challenge. Porcine Health Management 1, 21.

Galli, F., Friker, B., Bearth, A., Dürr, S., 2022. Direct and indirect pathways for the spread of african swine fever and other porcine infectious diseases: An application of the mental models approach. Transboundary and emerging diseases 69, e2602–e2616.

Galvis, J.A., Corzo, C.A., Machado, G., 2022. Modelling and assessing additional transmission routes for porcine reproductive and respiratory syndrome virus: Vehicle movements and feed ingredients. Transboundary and Emerging Diseases 69, e1549–e1560.

Galvis, J.A., Deka, A., Machado, G., 2025a. Evaluating sampling strategies for effective detection of african swine fever in growing pig population in the us. Preventive Veterinary Medicine, 106740.

Galvis, J.A., Machado, G., 2024. The role of vehicle movement in swine disease dissemination: Novel method accounting for pathogen stability and vehicle cleaning effectiveness uncertainties. Preventive Veterinary Medicine 226, 106168.

Galvis, J.A., Satici, M.Y., Sykes, A.L., O’Hara, K.C., Rochette, L., Roberts, D., Machado, G., 2025b. Estimating sampling and laboratory capacity for a simulated african swine fever outbreak in the united states. Preventive Veterinary Medicine 239, 106529.

Gao, Y., Boklund, A.E., Nielsen, L.H., Alban, L., de Jong, M.C., 2023. Estimating the impact of low temperature on african swine fever virus transmission through contaminated environments. Preventive veterinary medicine 219, 105991.

Gervasi, V., Guberti, V., 2021. African swine fever endemic persistence in wild boar populations: Key mechanisms explored through modelling. Transboundary and emerging diseases 68, 2812–2825.

Gogin, A., Gerasimov, V., Malogolovkin, A., Kolbasov, D., 2013. African swine fever in the north caucasus region and the russian federation in years 2007–2012. Virus research 173, 198–203.

Guinat, C., Gogin, A., Blome, S., Keil, G., Pollin, R., Pfeiffer, D.U., Dixon, L., 2016a. Transmission routes of african swine fever virus to domestic pigs: current knowledge and future research directions. Veterinary Record 178, 262–267.

Guinat, C., Gubbins, S., Vergne, T., Gonzales, J.L., Dixon, L., Pfeiffer, D.U., 2016b. Experimental pig-to-pig transmission dynamics for african swine fever virus, georgia 2007/1 strain. Epidemiology & Infection 144, 25–34.

Guinat, C., Porphyre, T., Gogin, A., Dixon, L., Pfeiffer, D.U., Gubbins, S., 2018. Inferring within-herd transmission parameters for african swine fever virus using mortality data from outbreaks in the russian federation. Transboundary and emerging diseases 65, e264–e271.

Guinat, C., Reis, A.L., Netherton, C.L., Goatley, L., Pfeiffer, D.U., Dixon, L., 2014. Dynamics of african swine fever virus shedding and excretion in domestic pigs infected by intramuscular inoculation and contact transmission. Veterinary research 45, 1–9.

Guinat, C., Vergne, T., Jurado-Diaz, C., Sánchez-Vizcaíno, J.M., Dixon, L., Pfeiffer, D.U., 2017. Effectiveness and practicality of control strategies for african swine fever: what do we really know? Veterinary Record 180, 97–97.

Guinat, C., Wall, B., Dixon, L., Pfeiffer, D.U., 2016c. English pig farmers’ knowledge and behaviour towards african swine fever suspicion and reporting. PLoS One 11, e0161431.

Gulenkin, V., Korennoy, F., Karaulov, A., Dudnikov, S., 2011. Cartographical analysis of african swine fever outbreaks in the territory of the russian federation and computer modeling of the basic reproduction ratio. Preventive veterinary medicine 102, 167–174.

Halasa, T., Boklund, A., Bøtner, A., Toft, N., Thulke, H.H., 2016a. Simulation of spread of african swine fever, including the effects of residues from dead animals. Frontiers in veterinary science 3, 6.

Halasa, T., Bøtner, A., Mortensen, S., Christensen, H., Toft, N., Boklund, A., 2016b. Simulating the epidemiological and economic effects of an african swine fever epidemic in industrialized swine populations. Veterinary microbiology 193, 7–16.

Harlow, M., Torremorell, M., Rademacher, C.J., Gebhardt, J., Holck, T., Linhares, L.C., Main, R.G., Trevisan, G., 2024. Biosecurity insights from the united states swine health improvement plan: analyzing data to enhance industry practices. Animals 14, 1134.

Hayes, B., Vergne, T., Rose, N., Mortasivu, C., Andraud, M., 2026. A multi-host mechanistic model of african swine fever emergence and control in romania. Nature Communications 17, 2659.

Hayes, B.H., Andraud, M., Salazar, L.G., Rose, N., Vergne, T., 2021. Mechanistic modelling of african swine fever: A systematic review. Preventive veterinary medicine 191, 105358.

Hazelbag, C.M., Dushoff, J., Dominic, E.M., Mthombothi, Z.E., Delva, W., 2020. Calibration of individual-based models to epidemiological data: a systematic review. PLoS Computational Biology 16, e1007893. doi:10.1371/journal.pcbi.1007893.

Hu, J.H., Pei, X., Sun, G.Q., Jin, Z., 2021. Risk analysis of the transmission route for the african swine fever virus in mainland china. Frontiers in Physics 9, 785885.

Juszkiewicz, M., Walczak, M., Woźniakowski, G., Podgórska, K., 2023. African swine fever: Transmission, spread, and control through biosecurity and disinfection, including polish trends. Viruses 15, 2275.

Kim, E., Lim, J.S., Pak, S.I., 2023. Mechanistic modelling for african swine fever transmission in the republic of korea. Journal of Veterinary Science 24, e21.

Korennoy, F., Gulenkin, V., Gogin, A., Vergne, T., Karaulov, A., 2017. Estimating the basic reproductive number for african swine fever using the ukrainian historical epidemic of 1977. Transboundary and emerging diseases 64, 1858–1866.

Lamberga, K., Olševskis, E., Seržants, M., Bērzin, š, A., Viltrop, A., Depner, K., 2020. African swine fever in two large commercial pig farms in latvia—estimation of the high risk period and virus spread within the farm. Veterinary Sciences 7, 105.

Le, V.P., Lan, N.T., Canevari, J.T., Villanueva-Cabezas, J.P., Padungtod, P., Trinh, T.B.N., Nguyen, V.T., Pfeiffer, C.N., Oberin, M.V., Firestone, S.M., et al., 2023. Estimation of a within-herd transmission rate for african swine fever in vietnam. Animals 13, 571.

Lee, H.S., Thakur, K.K., Bui, V.N., Pham, T.L., Bui, A.N., Dao, T.D., Thanh, V.T., Wieland, B., 2021. A stochastic simulation model of african swine fever transmission in domestic pig farms in the red river delta region in vietnam. Transboundary and Emerging Diseases 68, 1384–1391.

Li, J., Jin, Z., Wang, Y., Sun, X., Xu, Q., Kang, J., Huang, B., Zhu, H., 2022a. Data-driven dynamical modelling of the transmission of african swine fever in a few places in china. Transboundary and emerging diseases 69, e646–e658.

Li, X., Hu, Z., Fan, M., Tian, X., Wu, W., Gao, W., Bian, L., Jiang, X., 2023. Evidence of aerosol transmission of african swine fever virus between two piggeries under field conditions: a case study. Frontiers in Veterinary Science 10, 1201503.

Li, Z., Chen, W., Qiu, Z., Li, Y., Fan, J., Wu, K., Li, X., Zhao, M., Ding, H., Fan, S., et al., 2022b. African swine fever virus: a review. Life 12, 1255.

Liu, Y., Zhang, X., Qi, W., Yang, Y., Liu, Z., An, T., Wu, X., Chen, J., 2021. Prevention and control strategies of african swine fever and progress on pig farm repopulation in china. Viruses 13, 2552.

Losinger, W., Bush, E., Smith, M., Corso, B., 1999. Mortality on grower/finisher-only swine operations in the united states. Arquivo brasileiro de medicina veterinária e zootecnia 51, 141–147.

Mai, N.T.A., Trinh, T.B.N., Nguyen, V.T., Lai, T.N.H., Le, N.P., Nguyen, T.T.H., Nguyen, T.L., Ambagala, A., Do, D.L., Le, V.P., 2022a. Estimation of basic reproduction number (r0) of african swine fever (asf) in mid-size commercial pig farms in vietnam. Frontiers in Veterinary Science 9, 918438.

Mai, T.N., Sekiguchi, S., Huynh, T.M.L., Cao, T.B.P., Le, V.P., Dong, V.H., Vu, V.A., Wiratsudakul, A., 2022b. Dynamic models of within-herd transmission and recommendation for vaccination coverage requirement in the case of african swine fever in vietnam. Veterinary Sciences 9, 292.

Makovska, I., Dhaka, P., Chantziaras, I., Pessoa, J., Dewulf, J., 2023. The role of wildlife and pests in the transmission of pathogenic agents to domestic pigs: A systematic review. Animals 13, 1830.

Malladi, S., Ssematimba, A., Bonney, P.J., St. Charles, K.M., Boyer, T., Goldsmith, T., Walz, E., Cardona, C.J., Culhane, M.R., 2022. Predicting the time to detect moderately virulent african swine fever virus in finisher swine herds using a stochastic disease transmission model. BMC Veterinary Research 18, 84.

Martin, S., Alexander, C., Leonard, M., Cardona, C., Goldsmith, T., Culhane, M., 2026. A qualitative, descriptive pathway analysis to explore routes of african swine fever virus entry into and spread from two pork harvest facilities in the united states. Agriculture 16, 1341.

Mazur-Panasiuk, N., Żmudzki, J., Woźniakowski, G., 2019. African swine fever virus– persistence in different environmental conditions and the possibility of its indirect transmission. Journal of veterinary research 63, 303.

Mur, L., Martínez-López, B., Costard, S., de la Torre, A., Jones, B.A., Martínez, M., Sánchez-Vizcaíno, F., Muñoz, M.J., Pfeiffer, D.U., Sánchez-Vizcaíno, J.M., et al., 2014. Modular framework to assess the risk of african swine fever virus entry into the european union. BMC veterinary research 10, 145.

Mur, L., Martínez-López, B., Sánchez-Vizcaíno, J.M., 2012. Risk of african swine fever introduction into the european union through transport-associated routes: returning trucks and waste from international ships and planes. BMC veterinary research 8, 149.

Mur, L., Sánchez-Vizcaíno, J.M., Fernández-Carrión, E., Jurado, C., Rolesu, S., Feliziani, F., Laddomada, A., Martínez-López, B., 2018. Understanding african swine fever infection dynamics in sardinia using a spatially explicit transmission model in domestic pig farms. Transboundary and emerging diseases 65, 123–134.

Musskopf, M., Peterson, T., Machado, I., Tran Pham Tien, T., Kirwa, E., Carnevale de Almeida Moraes, D., Cezar, G., Mil-Homens, M., Li, P., De Conti, E., et al., 2025. Assessment of the relationship between bioexclusion practices applied in wean-to-harvest sites and prrs outbreaks. Veterinary Sciences 12, 1000.

National Pork Board, 2018. Swine Care Handbook. National Pork Board. Des Moines, IA, USA. URL: https://porkcheckoff.org.

Neumann, E., Hall, W., Dahl, J., Hamilton, D., Kurian, A., 2021. Is transportation a risk factor for african swine fever transmission in australia: a review. Australian veterinary journal 99, 459–468.

Nguyen-Thi, T., Pham-Thi-Ngoc, L., Nguyen-Ngoc, Q., Dang-Xuan, S., Lee, H.S., Nguyen-Viet, H., Padungtod, P., Nguyen-Thu, T., Nguyen-Thi, T., Tran-Cong, T., et al., 2021. An assessment of the economic impacts of the 2019 african swine fever outbreaks in vietnam. Frontiers in veterinary science 8, 686038.

Niederwerder, M.C., 2021. Risk and mitigation of african swine fever virus in feed. Animals 11, 792.

Nuanualsuwan, S., Songkasupa, T., Boonpornprasert, P., Suwankitwat, N., Lohlamoh, W., Nuengjamnong, C., 2022. Persistence of african swine fever virus on porous and non-porous fomites at environmental temperatures. Porcine Health Management 8, 34.

Nurmoja, I., Mõtus, K., Kristian, M., Niine, T., Schulz, K., Depner, K., Viltrop, A., 2020. Epidemiological analysis of the 2015–2017 african swine fever outbreaks in estonia. Preventive veterinary medicine 181, 104556.

Oh, S.I., Bui, N.A., Bui, V.N., Dao, D.T., Cho, A., Lee, H.G., Jung, Y.H., Do, Y.J., Kim, E., Bok, E.Y., et al., 2023. Pathobiological analysis of african swine fever virus contact-exposed pigs and estimation of the basic reproduction number of the virus in vietnam. Porcine Health Management 9, 30.

Olesen, A., Lohse, L., Boklund, A., Halasa, T., Belsham, G., Rasmussen, T., Bøtner, A., 2018. Short time window for transmissibility of african swine fever virus from a contaminated environment. Transboundary and emerging diseases 65, 1024–1032.

Olesen, A.S., Belsham, G.J., Bruun Rasmussen, T., Lohse, L., Bødker, R., Halasa, T., Boklund, A., Bøtner, A., 2020. Potential routes for indirect transmission of african swine fever virus into domestic pig herds. Transboundary and Emerging Diseases 67, 1472–1484.

Olesen, A.S., Lohse, L., Boklund, A., Halasa, T., Gallardo, C., Pejsak, Z., Belsham, G.J., Rasmussen, T.B., Bøtner, A., 2017. Transmission of african swine fever virus from infected pigs by direct contact and aerosol routes. Veterinary microbiology 211, 92–102.

O’Neill, X., White, A., Ruiz-Fons, F., Gortázar, C., 2020. Modelling the transmission and persistence of african swine fever in wild boar in contrasting european scenarios. Scientific reports 10, 5895.

Palowski, A., Balestreri, C., Urriola, P.E., Van de Ligt, J.L., Sampedro, F., Dee, S., Shah, A., Yancy, H.F., Shurson, G.C., Schroeder, D.C., 2022. Survival of a surrogate african swine fever virus-like algal virus in feed matrices using a 23-day commercial united states truck transport model. Frontiers in microbiology 13, 1059118.

Peden, R.S., Turner, S.P., Boyle, L.A., Camerlink, I., 2018. The translation of animal welfare research into practice: The case of mixing aggression between pigs. Applied Animal Behaviour Science 204, 1–9.

Pittman Ratterree, D.C., Chitlapilly Dass, S., Ndeffo-Mbah, M.L., 2024. The reproduction number of swine viral respiratory diseases: A systematic review. Veterinary sciences 11, 300.

Probert, W.J., Jewell, C.P., Werkman, M., Fonnesbeck, C.J., Goto, Y., Runge, M.C., Sekiguchi, S., Shea, K., Keeling, M.J., Ferrari, M.J., et al., 2018. Real-time decision-making during emergency disease outbreaks. PLoS computational biology 14, e1006202.

Safari, M., Fleming, C., Galvis, J.A., Deka, A., Sanchez, F., Machado, G., Yeh, C.A., 2025. A cfd-informed barn-level swine disease dissemination model and its use for ventilation optimization. Epidemics 51, 100835.

Satici, M.Y., Yi, C., Galvis, J.A., Sykes, A.L., Roberts, D., O’Hara, K.C., Rochette, L., Machado, G., 2026. Optimizing the personnel requirements for efficient sampling during simulated african swine fever outbreaks in the united states. Preventive Veterinary Medicine, 106905.

Sauter-Louis, C., Conraths, F.J., Probst, C., Blohm, U., Schulz, K., Sehl, J., Fischer, M., Forth, J.H., Zani, L., Depner, K., et al., 2021. African swine fever in wild boar in europe—a review. Viruses 13, 1717.

Schambow, R., Colin, Y., Dave, W., Schettino, D.N., Perez, A.M., 2022. Enhancing passive surveillance for african swine fever detection on us swine farms. Frontiers in Veterinary Science 9, 1080150.

Schettino, D., Perez, A., Lantigua, E., Beemer, O., Remmenga, M., Vanicek, C., Lopes, G., Arzt, J., Reyes, R., Perez, A., 2023. Enhanced passive surveillance for early detection of african and classical swine fevers. Revue Scientifique et Technique (International Office of Epizootics): Paris, France 42, 149–160.

Schoder, M.E., Tignon, M., Linden, A., Vervaeke, M., Cay, A.B., 2020. Evaluation of seven commercial african swine fever virus detection kits and three taq polymerases on 300 well-characterized field samples. Journal of virological methods 280, 113874.

Scollo, A., Valentini, F., Franceschini, G., Rusinà, A., Calò, S., Cappa, V., Bellato, A., Mannelli, A., Alborali, G.L., Bellini, S., 2023. Semi-quantitative risk assessment of african swine fever virus introduction in pig farms. Frontiers in Veterinary Science 10, 1017001.

Solikhah, T.I., Rostiani, F., Nanra, A.F.P., Dewi, A.D.P.P., Nurbadri, P.H., Agustin, Q.A.D., Solikhah, G.P., 2025. African swine fever virus: Virology, pathogenesis, clinical impact, and global control strategies. Veterinary World 18, 1599.

Ssematimba, A., Malladi, S., Bonney, P.J., St Charles, K.M., Boyer, T.C., Goldsmith, T., Cardona, C.J., Corzo, C.A., Culhane, M.R., 2022. African swine fever detection and transmission estimates using homogeneous versus heterogeneous model formulation in stochastic simulations within pig premises. Open Veterinary Journal 12, 787.

Ståhl, K., Sternberg-Lewerin, S., Blome, S., Viltrop, A., Penrith, M.L., Chenais, E., 2019. Lack of evidence for long term carriers of african swine fever virus-a systematic review. Virus research 272, 197725.

Stoian, A.M., Zimmerman, J., Ji, J., Hefley, T.J., Dee, S., Diel, D.G., Rowland, R.R., Niederwerder, M.C., 2019. Half-life of african swine fever virus in shipped feed. Emerging Infectious Diseases 25, 2261.

Sykes, A.L., Galvis, J.A., O’Hara, K.C., Corzo, C., Machado, G., 2023. Estimating the effectiveness of control actions on african swine fever transmission in commercial swine populations in the united states. Preventive Veterinary Medicine 217, 105962.

United States Department of Agriculture, Animal and Plant Health Inspection Service, 2023. African Swine Fever Response Plan: The Red Book. U.S. Department of Agriculture. URL: https://www.aphis.usda.gov/animal_health/emergency_management/downloads/asf-responseplan.pdf.

Vergne, T., Gogin, A., Pfeiffer, D., 2017. Statistical exploration of local transmission routes for african swine fever in pigs in the russian federation, 2007–2014. Transboundary and emerging diseases 64, 504–512.

Walczak, M., Żmudzki, J., Mazur-Panasiuk, N., Juszkiewicz, M., Woźniakowski, G., 2020. Analysis of the clinical course of experimental infection with highly pathogenic african swine fever strain, isolated from an outbreak in poland. aspects related to the disease suspicion at the farm level. Pathogens 9, 237.

Yoo, D.S., Kim, Y., Lee, E.S., Lim, J.S., Hong, S.K., Lee, I.S., Jung, C.S., Yoon, H.C., Wee, S.H., Pfeiffer, D.U., et al., 2021. Transmission dynamics of african swine fever virus, south korea, 2019. Emerging infectious diseases 27, 1909.

You, S., Liu, T., Zhang, M., Zhao, X., Dong, Y., Wu, B., Wang, Y., Li, J., Wei, X., Shi, B., 2021. African swine fever outbreaks in china led to gross domestic product and economic losses. Nature food 2, 802–808.

Zsak, L., Borca, M., Risatti, G., Zsak, A., French, R., Lu, Z., Kutish, G., Neilan, J., Callahan, J., Nelson, W., et al., 2005. Preclinical diagnosis of african swine fever in contact-exposed swine by a real-time pcr assay. Journal of clinical microbiology 43, 112–119.

## References

Bouwknegt, M., Teunis, P.F., Frankena, K., de Jong, M.C., de Roda Husman, A.M., 2011. Estimation of the likelihood of fecal–oral hev transmission among pigs. Risk Analysis: An International Journal 31, 940–950.

Cochran, H.J., Bosco-Lauth, A.M., Garry, F.B., Roman-Muniz, I.N., Martin, J.N., 2023. African swine fever: A review of current disease management strategies and risks associated with exhibition swine in the united states. Animals 13, 3713.

Hsu, F.Y., Tsai, K.J., Chang, J.C., Ni, C.H., Liu, H.M., Lu, H.P., Deng, M.C., Lin, N.N., Du, L.H., Huang, I.H., et al., 2026. First detection of african swine fever in a swine farm in taiwan. Frontiers in Veterinary Science 13, 1904772.

Lamberga, K., Ol, ševskis, E., Seržants, M., Bērzin, š, A., Viltrop, A., Depner, K., 2020. African swine fever in two large commercial pig farms in latvia—estimation of the high risk period and virus spread within the farm. Veterinary Sciences 7, 105.

Merenda, V.R., Tomacheuski, R.M., Trindade, P.H., Machado, G., Fleming, C., Johnson, A.K., Strickland, M.Y., Jass, C., Pairis-Garcia, M.D., 2025. Sampling size methodologies used in pig welfare audits underestimate animal-based measures: a preliminary exploration. Journal of the American Veterinary Medical Association 263, 1–6.

Midwest Plan Service, 1983. Swine Housing and Equipment Handbook. MWPS-8. 4 ed., Midwest Plan Service, Iowa State University, Ames, IA.

Murai, K., Moriguchi, S., Hayama, Y., Kobayashi, S., Miyazaki, A., Tsutsui, T., Yamamoto, T., 2018. Mathematical modeling of porcine epidemic diarrhea virus dynamics within a farrow-to-finish swine farm to investigate the effects of control measures. Preventive veterinary medicine 149, 115–124.

Nielsen, J., Larsen, T., Halasa, T., Christiansen, L.E., 2017. Estimation of the transmission dynamics of african swine fever virus within a swine house. Epidemiology & Infection 145, 2787–2796.

Pairis-Garcia, M., Rademacher, C., 2016. The common swine industry audit: Future steps to assure positive on-farm animal welfare utilizing validated, repeatable, and feasible animal-based measures. Journal of Animal Science 94, 45–45.

Salines, M., Rose, N., Andraud, M., 2020. Tackling hepatitis e virus spread and persistence on farrow-to-finish pig farms: insights from a stochastic individual-based multi-pathogen model. Epidemics 30, 100369.

Structures, M.P.S., Subcommittee, E., 1983. Structures and environment handbook. volume 1. Midwest Plan Service. United States Department of Agriculture, Animal and Plant Health Inspection Service, 2023. African Swine Fever Response Plan: The Red Book. U.S. Department of Agriculture. URL: https://www.aphis.usda.gov/animal_health/emergency_management/downloads/asf-responseplan.pdf.

